# Synaptic depotentiation underlies a form of memory decay

**DOI:** 10.64898/2026.12.21.775782

**Authors:** Andrea Moreno, Alejo Mosqueira, Rui Kong, Milad Nazari, Sanaz Ansarifar, Islam Faress, Leonardo Mani, Nick Kajendra, Sumantra Chattarji, Anders Nykjær, Christian Pascal Hirsch, Subham Sahoo, Sadegh Nabavi

## Abstract

It is widely accepted that memories are encoded through synaptic plasticity. The underlying mechanism for memory decay, however, remains unresolved. Here, we show that the thalamo-amygdala synapses encoding an optogenetically cued aversive memory potentiate with learning and depotentiate as the memory decays. Inducing long-term potentiation (LTP) restored both synaptic strength and memory after decay. Local network activity mirrored these synaptic changes: gamma power rose with learning, returned toward baseline as the memory decayed, and rose again after LTP. Notably, using gamma power alone, we could predict the state of a memory in a new mouse, even without recall. Based on these findings, we propose that some forms of memory decay are a reversal of the synaptic plasticity that implements learning.

---

Synaptic plasticity is widely regarded as the cellular mechanism driving some forms of memory formation. In support of this, long-term synaptic potentiation (LTP) is observed during different forms of learning across brain regions ^1^. Furthermore, blocking synaptic potentiation prevents learning, and reversing that potentiation — a mechanism known as synaptic depotentiation — weakens memory ^2^, pointing to synaptic depotentiation as a candidate cellular mechanism for memory decay^3–6^. This is further supported by reports that manipulating the molecular machinery that implements long-term synaptic depression (LTD) can change memory duration. Specifically, activating this machinery accelerates forgetting, while inactivating it does the opposite, in both flies and mammals^3,7–9^. Despite these corroborative observations, the case for synaptic depotentiation as a cellular mechanism for memory decay remains to be made. Demonstrating that artificial reversal of synaptic potentiation can weaken a memory does not provide firm ground for assuming that natural memory decay follows the same course. Similarly, a change in memory strength following the manipulation of a molecule in the LTD pathway does not necessarily establish a link between memory decay and synaptic depotentiation. As a rule, in any cell the same molecule can perform distinct, unrelated functions.

Consequently, the connection between depotentiation and memory decay must be established electrophysiologically by showing whether the neuronal activity observed during encoding and recall of a memory changes as it decays. There are, however, two major obstacles in this approach: (i) memory decay occurs at a much slower pace than the formation of a memory, and (ii) it remains a challenge to distinguish memory decay from memory interference or extinction ^10^.

To overcome these problems, we fine-tuned an associative learning paradigm where we can probe the state of a memory and its encoding synapses without recalling that memory, hence avoiding interference and extinction confounds. To investigate the causal connection between synaptic plasticity and memory decay, we chose the defensive circuit in the lateral amygdala (LA). Pairing a neutral conditioned stimulus (CS) with an aversive unconditioned stimulus (US) produces a conditioned response (CR) that indicates memory of the aversive stimulus.

To gain longitudinal, synapse-specific access to the CS, we used optogenetic stimulation of the thalamic input to the amygdala. We injected a viral vector expressing a fast, blue-shifted channelrhodopsin variant (oChIEF) into the lateral thalamus and implanted an optic fibre above the dorsal tip of the LA to activate thalamic inputs (Figure 1a; fibre locations in Supplementary Figure 1). This allowed manipulation of the strength of synaptic inputs encoding the memory trace during different states of the memory. Before conditioning, an optical CS alone (a 30 s train of 5 ms pulses at 10 Hz, see Methods) did not elicit freezing, whereas repeated pairing of the optical stimulation with a footshock produced a CR measured 24 h later (Figure 1b), indicating the formation of an associative memory. This CR declined significantly by 8 to 24 days after conditioning (Figure 1b,d).

**Fig. 1.**
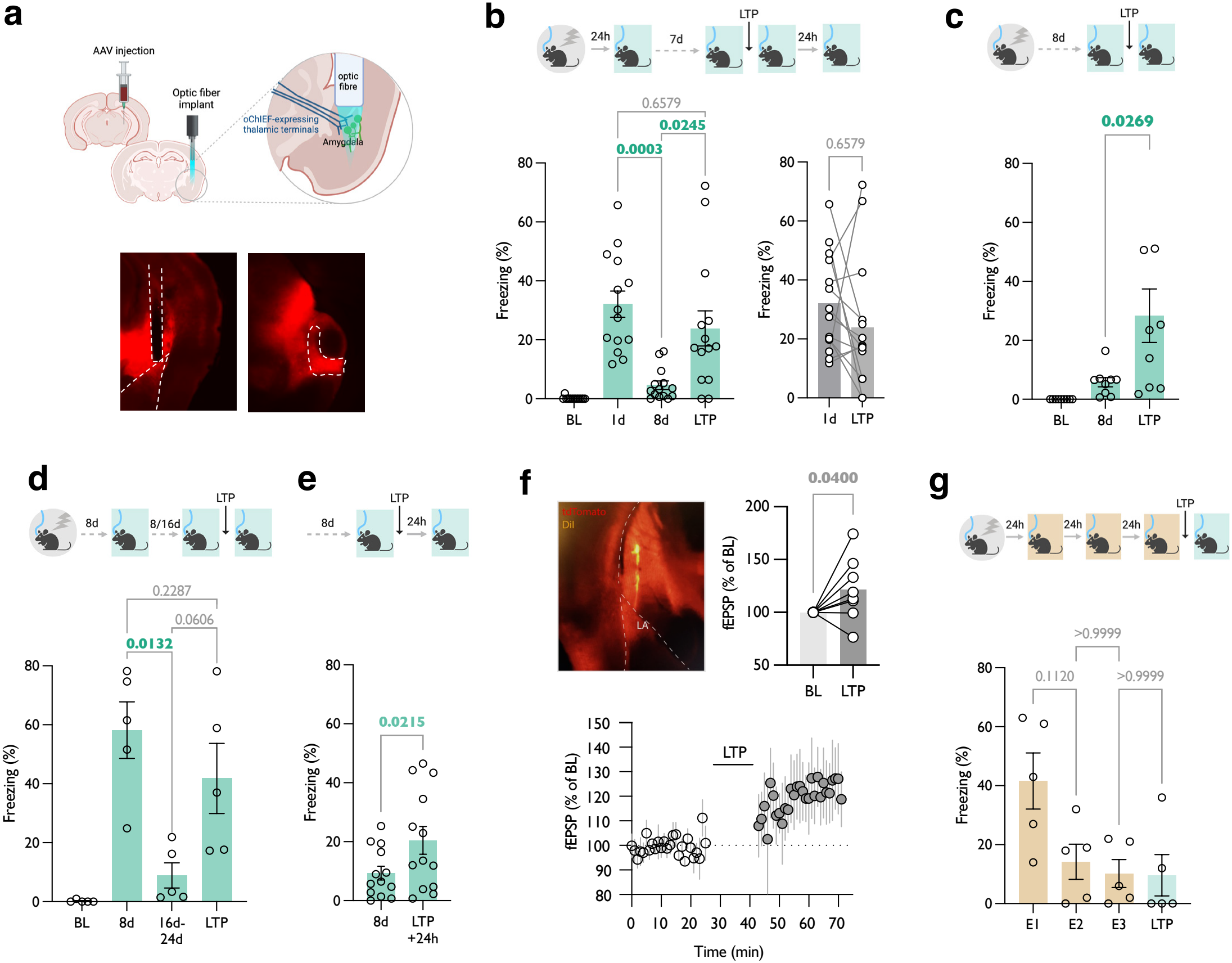
Induction, forgetting and reinstatement of a thalamo-amygdala optogenetically induced fear memory. **a**, Schematic of the experimental strategy. AAV-oChIEF was injected into the lateral thalamus and an optic fibre implanted above the lateral amygdala (LA), allowing optogenetic activation of the thalamic inputs that carry the conditioned stimulus (CS). Bottom, representative fluorescence images confirming optic fibre placement and oChIEF-dTomato expression in thalamic terminals within the LA. **b**, Freezing (%) at baseline (BL), 24 h after conditioning (1d), 8 days later (8d) and after an optogenetic LTP-induction protocol (LTP) (n = 14 mice). Freezing declined from 24 h to 8 days (p = 0.0003) and was restored by LTP (8d vs LTP, p = 0.0245). Right, freezing for individual animals at 24 h and after LTP; the two sessions did not differ at the group level (p = 0.6579), and were not correlated across animals (Pearson r = 0.02, p = 0.94). **c**, Freezing (%) at BL, 8 days and after LTP in mice not tested at 24 h, showing recovery of the CR without a prior retrieval test (n = 9 mice; 8d vs LTP, p = 0.0269). 8-day freezing did not differ from that of mice tested at 24 h (compare b) (Mann–Whitney test, p = 0.31). **d**, Freezing (%) in a subset of mice with slower memory decay, tested at BL, 8 days, 16–24 days and after LTP (n = 5 mice). Freezing declined between 8 days and 16–24 days (p = 0.0132); after LTP it did not differ significantly from 16–24 days (p = 0.0606) or from 8 days (p = 0.2287). **e**, Freezing (%) at 8 days and 24 h after LTP induction (LTP+24h), showing that the LTP-induced recovery of the CR persisted for at least 24 h (n = 13 mice; p = 0.0215, Wilcoxon matched-pairs signed-rank test). **f**, Top left, representative image of the recording site in the LA (oChIEF-dTomato and DiI-labelled electrode track). Bottom, time course of light-evoked fEPSP slope (% of BL) before and after the LTP-induction protocol (bar). Top right, fEPSP slope at BL and after LTP for individual animals (n = 8 mice; p = 0.0400, one-tailed paired t-test). **g**, Freezing (%) across three extinction sessions (E1–E3) 24 h apart, followed by an LTP protocol (n = 5 mice). Unlike memory decay, extinguished freezing was not restored by LTP (E3 vs LTP, p > 0.9999; E1 vs E2, p = 0.1120; E2 vs E3, p > 0.9999). Data are mean ± s.e.m.; individual points are single animals.

We reasoned that if this reduced CR reflects synaptic depotentiation, re-potentiating this input should restore the behavioral response as previously shown ^2^. We therefore delivered an optical high-frequency stimulation protocol (HFS; 85 Hz), which is effective in producing synaptic potentiation in this pathway once the CR had declined (Figure 1f). Following this manipulation, animals displayed a CR significantly higher than before the HFS protocol (Figure 1b,c) and comparable to the original memory strength (Figure 1b).

The effect of the HFS protocol was rapid and long-lasting: the CR recovered immediately following the protocol (Figure 1b,c) and was still present 24 h later (Figure 1e). However, this recovery was not proportional to the original memory. The CR of a given animal after HFS could be higher or lower than its own CR after conditioning, with no detectable correlation between the two (Figure 1b, right panel). This suggests that HFS returns the pathway to a state above the threshold for behavioral expression rather than reinstating its original synaptic weight. In a small number of animals, memory decayed at a slower pace, with the CR returning to baseline 16 to 24 days after conditioning (Figure 1d). HFS also recovered the CR in these animals, though the subgroup was too small to reach statistical significance.

This reduced CR was not a consequence of extinction caused by repeated recall. Mice tested only once, at 8 days post-conditioning, showed a similarly low CR (Figure 1c), and HFS likewise restored their CR (Figure 1c,e). An extinction protocol produced a different outcome: after three extinction sessions (where the CS is presented in the absence of US), HFS failed to restore the CR (Figure 1g), indicating that memory decay and extinction do not share the same plasticity mechanisms.

To follow synaptic strength of thalamic inputs to the LA as memory forms, decays, and recovers, we turned to in vivo recording in freely moving mice. We expressed AAV-oChIEF in the thalamic inputs and implanted a customized optrode in the LA (Figure 2a; headstage and electrode locations in Supplementary Figures 2 and 3). This allowed targeted stimulation of the thalamic inputs as well as measurement of the optically evoked population response across different memory states. We recorded the fEPSPs evoked by 0.05 Hz, 1 ms light pulses delivered before each behavioral testing session (Supplementary Figure 4). Crucially, this allowed us to measure synaptic strength without retrieving the underlying memory (Supplementary Figure 5).

**Fig. 2.**
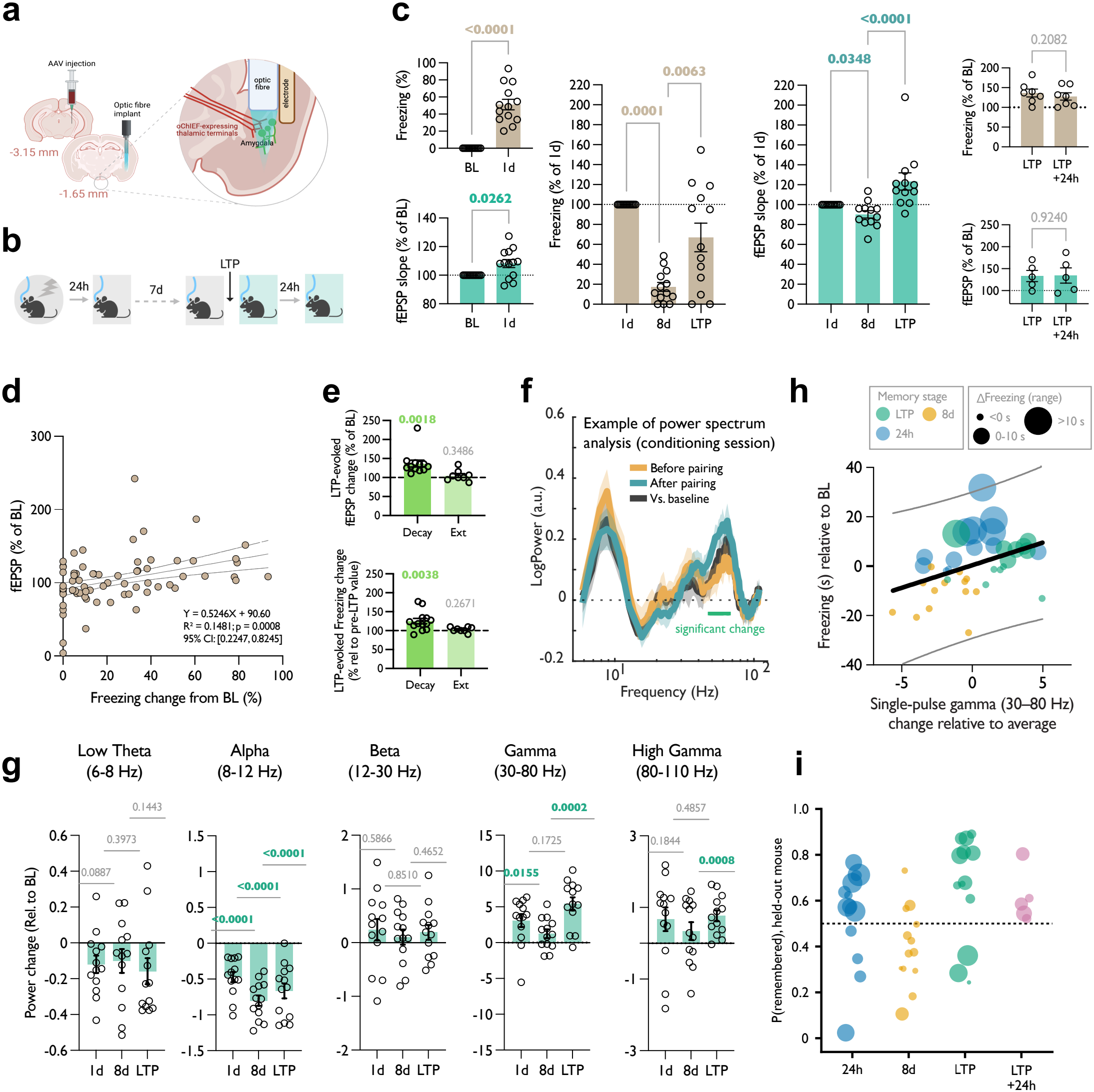
Supervised in vivo electrophysiological correlates of forgetting and repotentiation. **a**, Schematic of viral injection and implant coordinates. **b**, Experimental timeline: fear conditioning, memory tests at 24 h and 8 days, optogenetic LTP induction followed by a test, and a second test 24 h after LTP in a subset of mice. **c**, Left, freezing (%) and light-evoked fEPSP slope (% of BL) at BL and 24 h after conditioning (freezing, p < 0.0001; fEPSP slope, p = 0.0262). Middle, freezing and fEPSP slope (% of the 1-day value) at 24 h, 8 days and after LTP. Both declined by 8 days (freezing, q = 0.0001; fEPSP slope, q = 0.0348) and were restored by LTP (freezing, q = 0.0063; fEPSP slope, q < 0.0001). After-LTP fEPSP slope was measured from single pulses recorded immediately after LTP induction (n = 12; no recording for one mouse). Right, freezing (%) and fEPSP slope (% of BL) after LTP and in the subset of the same mice tested again 24 h later, showing that the LTP-induced changes were stable (freezing, n = 7, p = 0.2082; fEPSP slope, n = 5, p = 0.9240; two of the seven mice had no 24-h recording). **d**, Correlation between fEPSP slope (% of BL) and freezing change from BL (%) across sessions and animals (n = 72 recordings, 21 mice: 43 from 13 mice with memory decay and 29 from 8 mice with extinction; Y = 0.5246X + 90.60, R^2^ = 0.148, p = 0.0008, slope 95% CI [0.2247, 0.8245]; thin lines, 90% confidence band). **e**, LTP-evoked change in fEPSP slope (top; the after-LTP minus the pre-LTP slope, both in % of BL, plus 100) and in freezing (bottom; the after-LTP minus the pre-LTP freezing, both in % of BL, plus 100), in mice that underwent memory decay or extinction before LTP induction. LTP increased both after decay (fEPSP slope, p = 0.0018; freezing, p = 0.0038) but neither after extinction (fEPSP slope, p = 0.3486; freezing, p = 0.2671). **f**, Representative power spectrum of spontaneous local field potential activity during the conditioning session, before and after pairing, and the change relative to baseline; green bar, frequencies with a significant change. **g**, Change in spontaneous oscillatory power (relative to BL) between the light pulses of the single-pulse recordings made before each test session (0.5 s on either side of each pulse excluded), at 24 h (1d), 8 days (8d) and after LTP in the low theta (6–8 Hz), alpha (8–12 Hz), beta (12–30 Hz), gamma (30–80 Hz) and high gamma (80–110 Hz) bands. Gamma power was above baseline at 24 h (p = 0.0155) and after LTP (p = 0.0002) but not at 8 days (p = 0.1725). Gamma also changed across the three time points (repeated-measures ANOVA with the Greenhouse–Geisser correction, p = 0.0013). **h**, Within-mouse relation between single-pulse gamma (30–80 Hz) power, relative to each mouse’s average, and freezing relative to BL. Color, memory stage (24 h, blue; 8 days, orange; LTP, bluish green); marker size, change in freezing. Black line, linear fit; grey lines, 99% prediction band. r = 0.41 (p = 0.034) within mouse; r = 0.25 (p = 0.22) once the day means are removed. **i**, Probability of the remembered state assigned to each single-pulse recording by a logistic-regression classifier trained on the gamma (30–80 Hz) change of the other 12 animals (leave-one-mouse-out), at 24 h (blue), 8 days (orange), after LTP (bluish green) and LTP + 24 h (reddish purple; five animals). The LTP + 24 h recordings were scored by classifiers trained on 24 h versus 8 d recordings of the other animals only, which never saw a post-LTP recording. Dotted line, P = 0.5. Marker area, freezing (s; CS minus the preceding 30 s) in the test that followed each recording. Remembered (24 h, LTP) versus forgotten (8 d): balanced accuracy, 0.75 (p = 0.002); ROC-AUC, 0.76 (p < 0.001); same-animal pairs ranked correctly, 21 of 26 (p = 0.008). 24 h versus 8 d only: balanced accuracy, 0.73 (p = 0.066); ROC-AUC, 0.70 (p = 0.047); pairs, 9 of 13 (p = 0.24). p values from 2,000 within-animal label permutations. LTP + 24 h above the same animal’s 8-day value, 5 of 5 (one-sided sign test, p = 0.031). n = 13 mice (decay cohort). Statistics: BL vs 24 h, paired t tests with Holm-Šídák correction; 24 h, 8 days and LTP, Friedman test with Dunn’s multiple comparisons and two-stage Benjamini–Krieger–Yekutieli FDR correction (q values); LTP vs LTP + 24 h, paired t tests; e, one-sample t tests against 100 %; g, one-sample t tests against 0 (no change from BL) with Šídák correction for the three time points within each band. Data are mean ± s.e.m. unless noted otherwise.

Similar to mice without an opto-electrode implant, conditioning led to a CR, which significantly decayed over 8 days and was restored following LTP induction (Figure 2b,c). Synaptic strength followed the same pattern observed in the learned defensive response: synaptic potentiation in the conditioned mice (learned), synaptic depotentiation 8 days later when the mice showed minimum CR (decayed memory), and synaptic repotentiation when an LTP induction recovered the CR (restored memory) (Figure 2b,c). The behavioral and synaptic effects of LTP induction were long-lasting, with increased CR and enhanced evoked potentials observed both immediately and 24 h after HFS (Figure 2c). We observed a modest but significant correlation between the slope of the evoked fEPSPs and the level of the CR (Figure 2d).

Behaviorally, an extinguished memory is indistinguishable from a decayed memory. However, an LTP protocol can rescue the latter but not the former (Figure 2e). Similarly, the LTP protocol recovered synaptic strength in mice with memory decay, while it failed to do so in the mice that underwent extinction (Figure 2e). This suggests that memory decay and extinction rely on distinct synaptic mechanisms, with only memory decay being implemented by synaptic depotentiation ^11^.

Because the fEPSP reports the strength of a single set of inputs, and not the activity of the local network that expresses the memory trace, we next asked whether these synaptic changes are carried into spontaneous oscillations of the local field potential (LFP)^12–14^. We performed spectral analysis of the spontaneous LFP recorded during conditioning and the behavioral tests after removing the aperiodic (1/f) component (Figure 2f, conditioning session) ^15,16^. For each session, we analyzed two periods free of light stimulation: the 51 s ending 1 s before the first CS train and the 51 s starting 1 s after the last CS train. We measured changes in band power in the post-CS period of each session, relative to the pre-CS period of the baseline (BL) session. Across the band power spectrum, power within the gamma range (30–80 Hz) changed in parallel with memory test states: it increased after conditioning and remained elevated at 24 h, declined by day 8, and increased again during the test session following the LTP protocol (Supplementary Figure 6a,b). Gamma-band power, however, also rises with emotional arousal ^17^, so the change in gamma power after the CS could reflect the animal’s motor state (freezing vs moving ^18–20^) and/or arousal state, rather than memory trace strength.

To avoid these confounds, we asked whether oscillatory activity tracks memory strength when the memory is not being recalled. We analyzed spontaneous activity in the recordings of single light pulses (one every 20 s) before each test session and compared it with activity recorded before conditioning (BL; Figure 2g). Gamma power relative to BL rose at 24 h, no longer differed from baseline at 8 days, and rose again after LTP induction (Figure 2g). Within a mouse, sessions with higher gamma also had more freezing and vice versa (Figure 2h). Together, these results indicate that gamma power tracks the state of the memory, not merely its behavioral expression.

If so, the gamma change should also predict the memory state of a new animal, which could serve as a probe of memory state that needs no recall. We therefore trained a classifier on the gamma change of all but one animal and asked whether it labeled the recordings of the held-out animal as remembered or forgotten. It did so significantly above chance (Figure 2i). To test whether the gamma rise after LTP was an acute effect of the stimulation, we recorded five animals again 24 h later and scored these recordings with classifiers trained only on the 24-h and 8-day recordings of the other animals. Gamma power stayed above the 8-day level in all five, and all five were classified as remembered (Figure 2i).

In the analysis above, we chose gamma after inspecting the power spectrum. To find physiological correlates of memory decay without assuming which spectral features matter, we screened a broad panel of temporal and spectral LFP features and kept those that separated the different behavioral states in held-out mice (Figure 3a). We identified four interpretable features — relative gamma power (F1), aperiodic offset (F2), zero-crossing rate or (F3), and transient event rate (F4). Each one of those features changed significantly from baseline at 24 h (F1, F3 and F4 increased; F2 decreased); F1, F3 and F4 returned toward baseline by 8 days, paralleling the time course of behavioral decay (Figure 3b).

**Fig. 3.**
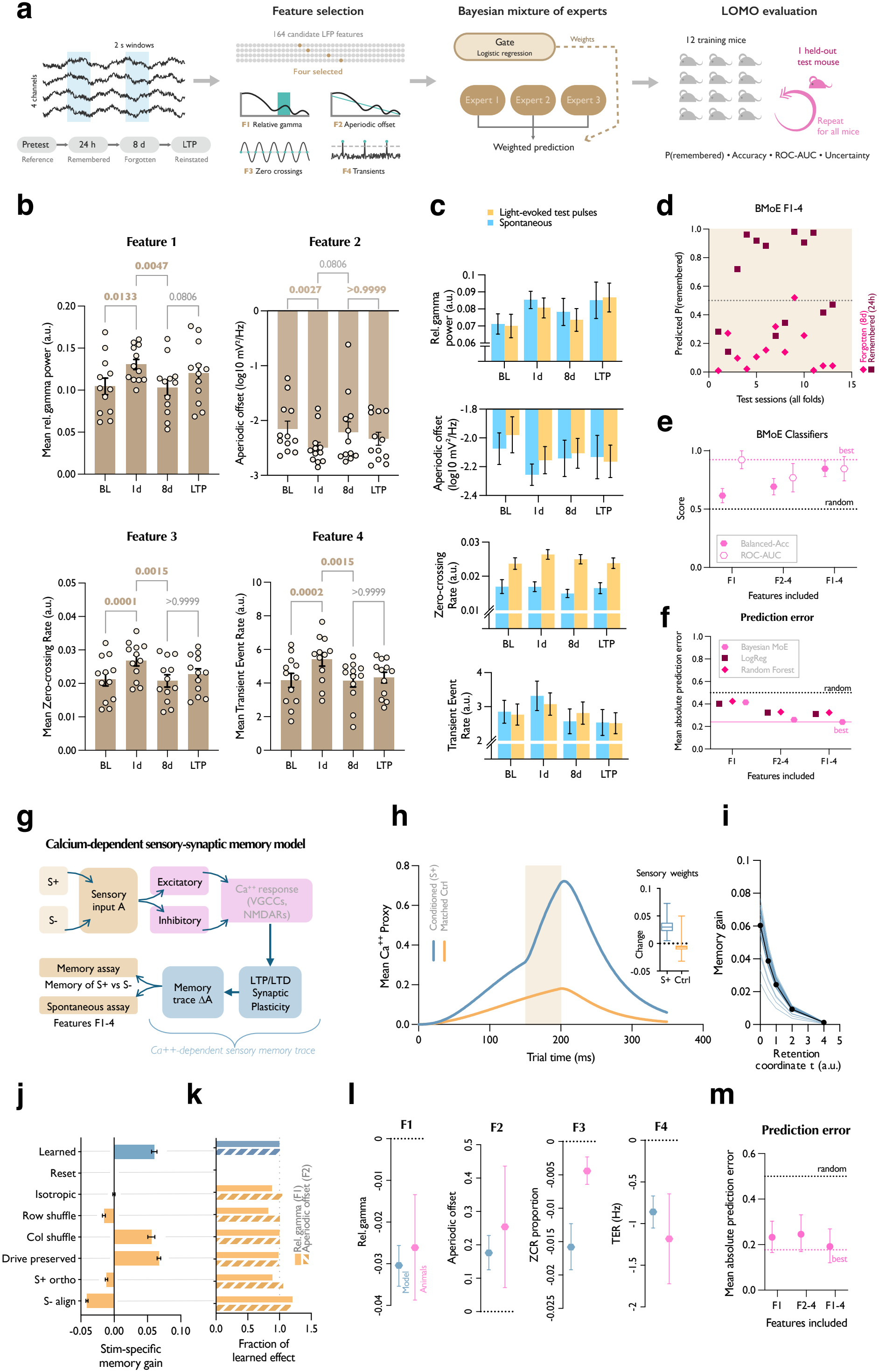
Electrophysiological signatures of memory decay, and a network model of synaptic weakening. **a**, Schematic of the analysis pipeline. Local field potentials recorded during the memory tests (four electrodes) were divided into 2-s windows, and each feature was computed per window and averaged over the session. Of 164 candidate features screened by leave-one-mouse-out logistic regression, 46 of the 105 that do not include gamma passed all criteria; F2–F4 were chosen from these, and F1 (relative gamma power) was included by design. Their changes from each mouse’s pretest (BL) are the inputs to a Bayesian mixture-of-experts (BMoE) classifier that separates the 24-h test (remembered) from the 8-day test (forgotten). A logistic-regression gate weights three small neural networks (experts) that keep dropout active during prediction. P(remembered) is the gate-weighted sum of the experts’ outputs, each the mean of 40 dropout passes. The classifier was trained on 12 mice and tested on the held-out mouse, in turn for each of the 13 mice (d–f). **b**, The four features used for classification at BL, 24 h (1d), 8 days (8d) and after LTP: relative gamma power (F1), aperiodic offset (F2; log10 mV^2^/Hz), zero-crossing rate (F3) and transient event rate (F4). At 24 h, F1, F3 and F4 increased and F2 decreased relative to BL (F1, p = 0.0133; F2, p = 0.0027; F3, p = 0.0001; F4, p = 0.0002). By 8 days, F1, F3 and F4 had returned toward BL (F1, p = 0.0047; F3, p = 0.0015; F4, p = 0.0015), paralleling the time course of behavioral decay. The change in F2 between 24 h and 8 days was not significant (p = 0.0806). No feature changed significantly between 8 days and after LTP (all p ≥ 0.0806). F1 is the mean of the four electrodes; F2–F4 come from a single electrode per session. F1 is gamma (30–80 Hz) power as a share of total power (1–80 Hz), with the aperiodic background not removed, unlike the gamma measure in Figure 2g. n = 12 mice (one mouse had no post-LTP test); Friedman test with Dunn’s multiple comparisons. **c**, The same four features at BL, 24 h, 8 days and after LTP, computed separately from two kinds of recording. Orange, recordings containing light-evoked test pulses (one pulse every 20 s). Blue, spontaneous activity (60 s of continuous unperturbed data before the first light train). Expression was comparable across both signal types for F1, F2 and F4, but not F3. These are group means; they do not imply that the features classify individual single-pulse sessions in a new mouse as they do the test recordings in d–f. Aperiodic offset is plotted with its true sign. n = 13 mice per bar, except spontaneous after LTP (n = 12; one value per mouse, from the test immediately after LTP; one mouse had no post-LTP test). **d**, Predicted probability of the remembered state for each test session (all folds), from the BMoE classifier trained on F1–F4. Squares, 24-h sessions (remembered); diamonds, 8-day sessions (forgotten). The dotted line marks P = 0.5. Balanced accuracy in (e) uses a threshold set on the training mice of each fold, not this line. With these thresholds, 22 of 26 sessions are classified correctly (10 of 13 remembered, 12 of 13 forgotten); at the dotted line, 19 of 26 are. **e**, Balanced accuracy and ROC-AUC of the BMoE classifier using F1 alone, F2–F4, or F1–F4. Black dashed line, chance (random); pink dashed line, best score (ROC-AUC with F1 alone). With F1 alone, the model has a single expert and no gate. ROC-AUC is averaged over held-out mice, each contributing one session per class, so it equals the proportion of mice whose two sessions are ranked correctly (F1 alone, 12 of 13; F1–F4, 11 of 13). **f**, Prediction error of the BMoE classifier, logistic regression and random forest, using the same feature sets as in (e). Prediction error is the mean absolute distance between the predicted P(remembered) and the true label (1, remembered; 0, forgotten), not the spread across dropout passes; lower values indicate predictions closer to the true memory state. Black dashed line, chance (random; constant prediction of 0.5); pink dashed line, best value (BMoE, F1–F4). **g**, Schematic of the model. Conditioned (S+) and control (S−) inputs drive a recurrent excitatory–inhibitory network, with reinforcement accompanying S+ during encoding. A calcium-dependent plasticity rule, using an NMDA/VGCC-like calcium proxy, modifies eligible sensory synapses onto excitatory units. The learned changes in these weights constitute the memory trace. The same sensory-synaptic states are evaluated using a stimulus-evoked memory assay and an extended spontaneous-activity assay, from which F1–F4 are extracted. **h**, Calcium-proxy trajectories during conditioned (S+) and matched control (S−) trials in one preselected representative network, averaged over six trials of each type and over excitatory units and the corresponding active sensory coordinates. The shaded interval marks reinforcement during S+ trials. Inset, learned weight changes at eligible sensory synapses onto excitatory units, comparing S+ coordinates (S+) with all other sensory coordinates (Ctrl). **i**, Simulated stimulus-specific memory gain during prescribed exponential weakening of the learned sensory weights toward baseline. The retention coordinate t is dimensionless and has no established mapping to experimental time. Memory gain decreased at each successive sampled coordinate in all 30 networks. **j**, Stimulus-specific memory gain for the learned sensory weights and for seven trace interventions: reset, isotropic randomization (isotropic), row shuffle, column shuffle (col shuffle), conditioned-drive preservation (drive preserved), S+-drive removal (S+ ortho) and S− alignment (S− align). All non-reset interventions match the magnitude of the learned synaptic change. Column shuffling and conditioned-drive preservation retain substantial positive memory gain, whereas the other reorganizations produce negligible or negative gain. Error bars, 95% bootstrap confidence intervals across 30 networks. **k**, Retained spontaneous modulation of relative gamma power (F1; filled bars) and aperiodic offset (F2; hatched bars) following the manipulations in (j), calculated as the mean forgotten-minus-remembered change divided by the corresponding mean change in the intact learned condition. Dotted line, 1 (unchanged contrast). Values for all four features are in Supplementary Table 1. **l**, Simulated forgotten-minus-remembered changes in F1–F4 across 30 independent networks (blue, model), compared with the mean 8-day minus 24-h change in the animals (pink; n = 13 mice). Relative gamma power, aperiodic offset and transient event rate were calibration targets; zero-crossing rate was retained as a diagnostic in the final calibration campaign. Error bars, 95% bootstrap confidence intervals for the model and 95% confidence intervals for the animals. **m**, Mean absolute out-of-fold prediction error for logistic regression using F1 alone, F2–F4, or all four features. The analysis used leave-one-session-out validation on 26 independent simulated sessions, 13 per memory state; each session’s feature vector was obtained by averaging feature values across nine independently simulated microcircuits. Black dashed line, chance (random; error of a constant prediction of 0.5 for each state); pink dashed line, best value. Data are mean ± s.e.m. unless noted otherwise.

Since these features were computed over whole test sessions, including the CS stimulation and the animal’s response, the observed changes could be merely reflecting behavioral or affective response rather than a memory state. We therefore recomputed them from two recordings made before recall: spontaneous activity without any stimulation recorded before the first CS, and single-pulse evoked potential recordings taken before the test. F1, F2 and F4 moved in the same direction in both (Figure 3c). These changes are therefore already present before any behavioral readout of memory recollection, and point to a source other than recall for their generation and maintenance. Given that the measured changes are group averages, we next asked whether the four features, computed over a whole test session, can identify the memory state of an individual mouse that the classifier had not seen. We used a Bayesian mixture-of-experts (MoE) classifier, which returns each prediction together with its uncertainty. Trained on all but one subject and tested on the excluded one, it labeled 22 of the 26 held-out sessions correctly as “remembered” (24 h) or “forgotten” (8 days) (Figure 3d). Balanced accuracy was highest when all four features were included, although gamma alone was best at ranking each mouse’s two sessions by ROC-AUC (Figure 3e). The full model produced predictions closer to the true memory state than either logistic regression or random forest classifiers (Figure 3f). Together, these results indicate that this feature set captures a reliable signature of the memory’s decay state.

The four features change alongside the synaptic response, but we cannot tell whether synaptic depotentiation causes the change. We therefore asked whether weakening sensory synapses in a rate-network model would be enough to reproduce the features. In the model (Figure 3g), a calcium-dependent rule stores memories by preferentially strengthening the sensory-input weights that carry a conditioned stimulus (S+) (Figure 3h). Memory decay is imposed by letting these weights decay to their pre-learning values, which efficiently removes the stimulus-specific learned response (Figure 3i). F1–F4 are computed from the model’s simulated signal with estimators analogous to those used for the recorded LFP. We adjusted the model’s free settings to bring its changes in F1, F2 and F4 close to those measured in the test sessions; all three moved in the measured direction. F3, which was not a target in the final calibration, changed more in the model than in the animals (Figure 3l). As in the animals (Figure 3f), a classifier trained and tested on simulated sessions had a numerically lower prediction error when considering all four features instead of gamma alone, although the difference was not statistically resolved (Figure 3m).

Given that this model reproduced the direction of all four features, and the size of three, we then used it to ask a question that cannot be tested directly in animals: do the features report the memory itself, or the strength of the synaptic changes? We altered the learned synaptic changes in six ways that kept their overall size (Figure 3j). Four of the six rearrangements reduced the stimulus-specific response to near zero or reversed its sign, yet relative gamma power and the aperiodic offset preserved most of their change (Figure 3j,k). We required at least four rearrangements, including alignment with the control stimulus (S−), to preserve at least half the mean gamma change. All six met this threshold at each of the 43 settings tested and in a separate control with the effects of population events disabled (Supplementary Note). Thus, in the model these two features report that the recurrent synapses have changed rather than which stimulus the change encodes; the overall magnitude of the change does not by itself account for their size, since every rearrangement preserves it.

The results presented here along with previous works ^9^ suggest that synaptic depotentiation underlies some forms of memory decay (Supplementary Figure 7). This may differ from forgetting driven by adult hippocampal neurogenesis, which degrades hippocampus-dependent memories ^21^. These two forms of forgetting may serve distinct functions. Forgetting by neurogenesis acts as a regularizer for memory generalization in the hippocampus ^22–24^, while depotentiation, not confined to one brain region ^9^, reversibly reduces the strength of selected memories. In this regard, the memory decay that we studied here resembles the decline of hippocampus-dependent memory in an Alzheimer’s model, where memory can also be restored by an LTP protocol at hippocampal synapses ^25^.

The memory state was not confined to the synapses encoding the CS; it was also reflected in the activity of the local circuit. Change in relative gamma power was a strong predictor of memory state. It rose after learning, drifted back toward its pre-conditioning value as the memory faded, and returned when LTP induction restored the memory. Studies in both humans ^26^ and animals ^27,28^ have shown a similar correlation between gamma power and successful recall, but to the best of our knowledge, there has been no study correlating gamma power with memory decay.

Artificially reducing gamma power in mice impairs a spatial memory task, while increasing it strengthens the memory ^27^. Along those lines, reduced gamma activity has also been reported in an Alzheimer’s mouse model ^29^, while optogenetic restoration rescued a spatial memory task in another study ^30^. Whether these manipulations of oscillatory activity do indeed affect memory through changing synaptic strength has not been examined yet.

Before concluding, we must note two limitations of our study. First, our data provide mechanistic insights only for memory decay, not for complete memory erasure. We cannot rule out that memory erasure also occurs, and we make no claim about its mechanism. Second, because our aim was to study memory decay at the synaptic level, we used an artificially induced memory where we can probe and modify synaptic strength encoding that memory. This form of memory, however, shares behavioral and physiological features of a classic cued aversive associative memory: it produces freezing, undergoes extinction, and enhances evoked field potential and gamma power.

In humans and most rodent studies, the synapses encoding a memory cannot be accessed. Therefore, researchers can assess a memory only by prompting the subject to recall it. A practical advantage of our gamma power approach is that it reports memory state without requiring recall (Figure 2g), making it suitable for non-invasive monitoring of memory across species.

## Author contributions

AM and SN conceived the study and designed the experiments. AM performed the surgeries, behavioral experiments and in vivo recordings. AM, SA, LM and NK performed histological analyses. AM, AMos, SN and MN analyzed behavioral and electrophysiological data. AMos and SN performed the spectral analysis and the gamma-based memory-state classification. RK and SS designed and carried out the feature screening and the Bayesian mixture-of-experts classification. CPH developed and ran the calcium-dependent network model. IF optimized the AAV dosing and optogenetic stimulation protocols. SC and AN contributed to interpreting the results. AM, SN and AN acquired funding. AM made the figures, and SN and AM wrote the manuscript, with input from all authors.

## Acknowledgements

This study was supported by PROMEMO (Centre of Excellence for Proteins in Memory, funded by the Danish National Research Foundation DNRF133), by Lundbeck Foundation grant to AM (R264-2017-3189), an ERC starting grant to SN (22736), the Lundbeck Foundation grant to SN (grant no. DANDRITE-R248-2016-2518), Lundbeck Foundation grant to SS and AM (R509-2025-110) and a Novo Nordisk Foundation Grant (NNF25OC0101095) to AN and AM.

## Data availability

The source data behind the figures — the behavioral measurements, the fEPSP slopes and the window-level LFP feature tables — are available from the corresponding authors on request. The raw recordings are large and will be shared on request.

## Code availability

The code for the spectral measures, feature screening, and classifiers is available from the corresponding authors on request. The simulation code for the network model, with its parameter settings and numerical results, is provided with the Supplementary Note.

## Online Methods

### Animals

Male C67BL/6JRj mice, aged 7-8 weeks, were obtained from Janvier Labs, France. The animals were maintained under a 12-hour light/dark cycle at 23°C, with unrestricted access to food and water. They were housed in groups of three to four per cage. All experimental procedures were conducted in accordance with the approvals granted by the Danish Animal Experiment Inspectorate (permit numbers: 2020-15-0201-00421 and 2023-15-0201-01431).

### Viral construct

The virus ssAAV-8/2-hSyn1-oCHIEF_dTomato (non-c.d.)-WPRE-SV40p(A) was supplied by the Neuroscience Center Zurich (ZNZ) Viral Vector Facility (VVF) repository. Upon arrival, the viral solution was stored at −70°C for two weeks before aliquoting. 8-10 ul aliquots were prepared and kept at −70°C until the day of injection. During the injection procedures, the aliquots were maintained at 4°C and used within 24 hours.

### Electrophysiological recordings

The raw data were filtered (0.1–3000 Hz), amplified by a factor of 100, digitized, and stored at a 25 kHz sampling rate using a Multichannel Systems data acquisition platform (Multichannel Systems, Reutlingen, Germany). Custom analysis scripts in Spike2 and Matlab were employed for offline processing. To evoke excitatory postsynaptic field potentials (fEPSPs), brief light pulses (2 ms) were delivered from a 450 nm Doric LED laser source at various stimulation intensities (5, 10, 20, 40, and 50 mW/mm^2^), with three pulses per intensity, separated by a 20-second interval. The amplitude of the light-evoked fEPSPs was determined by calculating the difference (in mV) between the baseline signal (average over the 5 ms preceding light onset) and the minimum peak occurring 3-4 ms after light stimulation. The slope of this voltage deflection was calculated as described in **Supplementary Figure 4d**.

Slopes of the light-evoked fEPSPs were measured offline with custom Python scripts, on the same electrode of each mouse in every session (chosen as the maximum evoked response). In each sweep, the presynaptic fibre volley (b in Supplementary Figure 4d) was taken as the first local minimum 0.2–1.7 ms after light onset that lay at least 3 SD of the baseline noise below the baseline (a), and the sweep was divided by the volley amplitude (a – b). Flat sweeps, sweeps without a volley and outlier sweeps (whose deviation from the median sweep exceeded the typical deviation by more than 3.5 robust SD) were excluded, and the remaining sweeps were averaged. On the average, the slope was the linear fit between 20% and 80% of the time from the end of the volley (c) to the fEPSP peak (d), and is expressed as a percentage of the same mouse’s BL value. The value after LTP was taken from the single-pulse recording made after LTP induction and before the behavioral test.

The protocol for LTP induction involved delivering 20 trains, each consisting of 200 pulses of 2 ms duration, using 450 nm light at a frequency of 85 Hz. There was a 40-second interval between each train.

#### Recording headstage construction

Custom-built recording electrodes were constructed using platinum/iridium PTFE-coated wire (Pt90/Ir10; bare wire diameter 0.05 mm; outer diameter 0.075 mm; catalog no. PT671710, Advent). Four of these wires were positioned around a 200 µm optic fibre, extending 200–300 µm beyond the fibre tip. The entire assembly was secured with a polyamide tube and Norland Optical Adhesive (UV-curing, Norland Products, US). The wires were soldered to a 6-pin single-row gold connector (Multichannel Systems), together with two copper wires for grounding and referencing, which was attached to a custom-made 3D-printed structure (see **Supplementary Figure 2**). The optic fibre was also custom-made, utilizing a 1.25 mm ceramic ferrule (Thorlabs) and the same Norland Optical Adhesive. A 200 µm EMT fibre with a numerical aperture of 0.39 (Thorlabs) was used for the optical component. The total length of the optic fibre was 9.5 mm. The entire setup was fixed in place with clear epoxy resin (Devcon Home).

### Surgery

Mice were 8 weeks old at the time of surgery. Anesthesia was induced and maintained with isoflurane (1– 1.2%) throughout the procedure using a stereotaxic setup (Kopf 940), with body temperature kept at 37 ± 1°C using a heating pad. To prevent eye drying, Viscotears eye gel was applied regularly during the surgery. Viral injections were performed using a pico-injector, delivering 500–700 nL of the viral construct over a 5-minute period into the lateral thalamus (coordinates: –3.15 AP, –1.85 ML, and +3.4 to +3.6 DV from the skull surface). Implants, either an optic fibre alone or an opto-headstage for combined stimulation and recording, were placed above the lateral amygdala region (–1.65 AP, –3.5 ML, and +3.45 DV from the skull surface) and secured in place with dental cement (Superbond, Sun Medical, Japan). All procedures were performed on the right hemisphere. Post-surgery, mice were allowed to recover on a heating pad and were provided with post-operative analgesia for at least 3 days, or longer if necessary based on recovery status. A recovery period of 4–6 weeks was allowed before behavioral or experimental procedures began.

### Behavior

Behavioral testing was conducted 4–6 weeks after viral injection. It is important to conduct a detailed dose and time-course study when using AAV vectors to deliver channelrhodopsins for behavioral experiments, as discussed in ^31^.

#### Behavioural-Only Experiments (Without Recordings)

For behavioral tests without recordings, mice were connected to a 450 nm laser source (Doric LED) and placed in an aversive conditioning chamber (Context A) without prior habituation. Mice were subjected to two pretest trains of light stimulation (10 Hz, 5 ms pulses) spaced 1 minute apart to assess any potential reactions to the light that could interfere with interpreting the learning outcomes. Mice were then exposed to an aversive conditioning protocol consisting of four pairings of a conditioned stimulus (CS), which involved 20 pulses of 10 Hz, 5 ms 450 nm light over 2 seconds, and a co-terminating unconditioned stimulus (US), a 0.5 mA footshock lasting 1 second, delivered through a floor grid. The pairs were delivered at 2, 3, 5, and 5:30 minutes during a 7-minute testing session. Following conditioning, mice were left in isolation in a familiar temporary cage for 30 minutes before returning to their home cages.

On testing days, mice were placed in a different context (Context B) and exposed to three trains of light stimulation (10 Hz, 5 ms pulses for 30 seconds, totaling 300 pulses). Freezing behavior was automatically analyzed using AnyMaze software.

#### Behavioral Experiments with Electrophysiological Recordings

In experiments involving both behavior and electrophysiological recordings, mice were connected to a wireless recording device in addition to the laser source prior to each testing session. Before each session, an input-output curve was generated to ensure light intensity stability. The light intensity was maintained constant throughout the experiment.

Single-pulse tests (1 pulse every 20 seconds, 2 ms pulses, 15 mW light intensity) were administered before each behavioral test to assess the system’s stability and synaptic strength, ensuring no interference from potential short-term plasticity mechanisms induced by the 10 Hz light protocols used as the CS.

### Histology

At the conclusion of the experiments, mice were euthanized by an overdose of anesthesia and decapitated. The heads were immediately immersed in a 10% formalin solution and left for 10–15 days to fix the brains along with the implants in situ, enhancing the accuracy of implant tip localization. Following fixation, the brains were carefully extracted and sectioned using a vibratome at a thickness of 100 µm. Viral expression was assessed by imaging the slices under a fluorescence microscope, while electrode placements were verified using bright-field microscopy.

#### LFP Spectral Analysis

Two periods were analyzed per session: the period ending 1 s before the first stimulation train (pre) and the period starting 1 s after the last stimulation train (post). Both periods were 51 s long, the length of the shortest post period among the recordings analyzed, so that every session was compared over the same stretch of time before and after the trains. Local field potentials (LFPs) were downsampled from 25 kHz to 1 kHz in one step (factor 25), with a zero-phase Chebyshev type I low-pass filter to prevent aliasing. Power spectral densities were estimated with Welch’s method, averaging the periodograms of 1-s Hamming-windowed segments with 50% overlap (1024-point FFT, frequency spacing 0.98 Hz). Line noise was removed by linearly interpolating the spectrum over ±1.5 Hz around 50 and 100 Hz. Each spectrum was parameterized with FOOOF (Donoghue et al., 2020) between 5 and 110 Hz, with a knee aperiodic component (FOOOF parameters: peak threshold 2.5 SD, minimum peak height of 0.25 log10 power, and peak width limits 2.5-20 Hz). Fit quality was assessed by R^2^ and the fit error (mean absolute error) of the full model. All fits were retained (R^2^ ≥ 0.94 for every fit). The detrended spectrum was defined as the log10 power spectrum minus the aperiodic fit, i.e. the power above the aperiodic component at each frequency. For frequency band-specific analyses, we defined the following intervals: low theta (6–8 Hz), alpha (8–12 Hz), beta (12–30 Hz), gamma (30–80 Hz) and high gamma (80–110 Hz; the upper edge reflects the 110-Hz limit of the spectral parameterization). Periodic power in each band was quantified as the sum of the detrended spectrum over the frequency bins within the band. All measures were computed separately on each of the four recording channels and averaged across them. One recording, the test after LTP induction in one mouse, lost its signal during the session and was excluded from this analysis; the other recordings of this mouse were retained.

### Statistical Analyses

Single-pulse band power. Spontaneous activity was measured in the single-pulse recordings made before conditioning (BL) and before each test session (one pulse every 20 s). Samples within 0.5 s of each light pulse were excluded, and spectra were computed on the remaining pulse-free stretches of at least 2 s. LFPs were downsampled from 25 kHz to 1 kHz with a zero-phase low-pass filter. Power spectral densities were estimated with Welch’s method (1-s Hamming windows, 50% overlap, 1024-point FFT) and averaged across the pulse-free stretches. Line noise was removed by linear interpolation over ±1.5 Hz around 50 and 100 Hz. Each spectrum was parameterized with FOOOF between 5 and 110 Hz with a knee aperiodic component (peak threshold 2.5 SD, minimum peak height 0.25 log10 power, peak width limits 2.5–20 Hz), and the periodic spectrum was taken as the log10 power minus the aperiodic fit. Band power was the sum of the periodic spectrum over the frequency bins within each band; the change at each stage was this sum minus that of the BL recording, averaged over the four electrodes.

Memory-state classification. The gamma (30–80 Hz) change of the single-pulse recordings made before the 24-h test, before the 8-day test and after LTP induction, each relative to the pre-conditioning single-pulse recording (four-channel mean; computed as for Supplementary Figure **6**), was the sole feature. Recordings were labeled remembered (24 h, LTP) or forgotten (8 d). A logistic-regression classifier (scikit-learn; class-balanced weights; feature standardized on the training set) was trained on 12 mice and tested on the held-out mouse, in turn for each of the 13 mice. Performance was quantified as balanced accuracy (threshold 0.5), ROC-AUC of the pooled held-out probabilities, and within-animal pair accuracy. Significance was assessed against 2,000 permutations in which the forgotten label was assigned at random to one of each mouse’s recordings before repeating the full cross-validation; p = (k + 1)/2,001, where k is the number of permutations scoring at least as high as the observed data. The analysis was repeated without the post-LTP recordings. Recordings made before the LTP + 24 h test (five mice) were scored by models trained on the 24-h and 8-day recordings of the other mice only, and compared with each mouse’s 8-day value by a one-sided sign test. Within-animal correlations were computed after removing each animal’s and each session’s mean (regression on animal and session indicators; degrees of freedom, N − animals − sessions).

LFP features and classifiers (Figure 3). Each test-session recording, including the light trains of the CS and excluding segments with signal dropout, was divided into 2-s windows with 50% overlap. Per window we computed 32 measures of spectral power and shape, the aperiodic fit, gamma bursts, signal complexity and transient events on each electrode, 29 of them also as the mean of the four electrodes, and seven cross-electrode coupling measures: 164 candidate features in all. Power spectra were estimated with Welch’s method (0.5-s Hann segments, 50% overlap) after subtracting the window mean. Relative gamma power (F1) is the power at 30–45 and 55–80 Hz (45–55 Hz, around the mains frequency, is excluded) divided by the power at 1–80 Hz. The aperiodic offset (F2) is the intercept of a straight line fitted to log10 power against log10 frequency between 2 and 29 Hz. The zero-crossing rate (F3) is the fraction of successive samples at which the raw signal changes sign. The transient event rate (F4) is the number of peaks of the absolute z-scored window signal above 3, at least 20 ms apart, per second. F1–F4 are four-electrode means, except in Figure 3b, where F2–F4 come from a single electrode per session.

Candidates were screened on the windows of the 24-h test (remembered) and the 8-day test (forgotten). For each candidate we trained a logistic regression (standardized input, class-balanced weights) with leave-one-mouse-out cross-validation, and within each mouse we computed Cohen’s d between remembered and forgotten windows. A candidate passed if its balanced accuracy, averaged over held-out mice, was at least 0.55; if the remembered-minus-forgotten difference had the same sign in at least 70% of mice; if the mean absolute d was at least 0.2; and if at least five mice contributed. The screen was applied to the 105 candidates that do not include gamma-band activity, of which 46 passed. F2–F4 were chosen from these to form a compact, interpretable set describing the spectral background (F2), the rate at which the signal changes sign (F3) and the occurrence of transient events (F4), and F1 was included by design.

For classification, each of F1–F4 was averaged over the windows of a test session and expressed as the change from the same mouse’s pretest. Classifiers separated the 24-h test from the 8-day test (13 mice, 26 sessions) and were evaluated by leave-one-mouse-out cross-validation: L2-regularised logistic regression (C = 1, class-balanced weights, standardized inputs), a random forest (400 trees, minimum leaf size 2, class-balanced bootstrap samples) and a Bayesian mixture of experts (standardized inputs). In the mixture of experts, each expert is a neural network with two hidden layers of 24 and 12 tanh units, each followed by dropout (p = 0.2), trained with Adam (learning rate 8 × 10^−4^, weight decay 10^−3^, full batch, at most 450 epochs, stopped after 70 epochs without a fall in training loss) on a binary cross-entropy loss. Its training sessions were balanced by resampling and augmented with two noisy copies (Gaussian noise with s.d. 0.03 times that of each feature). Sessions were first assigned to the three experts by k-means clustering; then, for at most five rounds, each expert was trained on its sessions, a logistic-regression gate (C = 5) was trained to predict the assignment, and each session was reassigned to the expert with the largest product of gate weight and likelihood. Dropout stays active during prediction: each expert’s output is the mean of 40 passes, and P(remembered) is the gate-weighted sum of the experts’ outputs. The model was fitted twice with different random seeds and the two outputs were averaged. A session was classed as remembered when P(remembered) exceeded the threshold that maximized balanced accuracy on the training mice. The gamma-only model (Figure 3e) had one expert and no gate. The expert configuration and the threshold rule were chosen from 18 combinations by their mean balanced accuracy over the same leave-one-mouse-out folds. Balanced accuracy and ROC-AUC were computed for each held-out mouse (one session per class) and averaged over mice. Uncertainty (Figure 3f) is the mean absolute difference between P(remembered) and the true label (1, remembered; 0, forgotten).

Network model (Figure 3g–m). We simulated 80 excitatory and 20 inhibitory units with 20 sensory channels. Directed connections between distinct units occurred independently with probability 0.2. Fixed recurrent weights took the sign of the presynaptic population. Leaky rate dynamics combined hyperbolic tangent activation with Ornstein–Uhlenbeck noise.

Six conditioning cycles used disjoint five-channel stimuli S+ and S−. Excitatory units received a reinforcing current during the last 50 ms of S+ stimulation. We then presented S− without reinforcement. A dimensionless calcium proxy combined a presynaptic trace with depolarization-dependent gates modeled on NMDA receptors and voltage-gated calcium channels. Smooth plasticity functions favored depression at intermediate calcium levels and potentiation at high levels. Only existing sensory synapses onto excitatory units could change. We bounded their weights and penalized changes in the sum per postsynaptic unit.

Before and after conditioning, we probed both stimuli with matched noise and plasticity disabled. Memory gain measured the change in mean excitatory response to S+ minus the corresponding change for S−. For baseline sensory matrix A^0^ and learned change D, we set A(t) = A^0^ + e^−t^D at five dimensionless retention coordinates from 0 to 4. We tested a reset (D = 0) and six rearrangements preserving the Frobenius norm.

At t = 0 and t = 4 we simulated 6 s of spontaneous activity with the same synaptic matrices, adding conductance-dependent currents, delays, short-term plasticity, inhibitory adaptation, colored drive and population events. At fixed refractoriness, event probability increased with the fraction of synaptic change remaining (e^−t^, zero after reset). Within each network and state, identical fractions and shared random draws gave identical event times for learned and rearranged weights. Events transiently excited the network and suppressed fluctuations.

After discarding 1.5 s, we averaged synaptic current over excitatory units as a dimensionless proxy for local field potential. Welch spectra (2.048-s segments, 50% overlap) gave relative gamma power (F1, 30–80 Hz divided by 1–120 Hz) and the log–log spectral intercept over 2–29 Hz (F2). F3 was the centered zero-crossing fraction. F4 counted peaks per second in the absolute standardized current (height at least three, separation at least 10 ms).

We calibrated against earlier experimental plots despite differences in estimators. With parameters fixed, we tested 30 further networks. Mean changes under the learned weights from t = 0 to t = 4 had to lie in [−0.035, −0.018] for F1, [0.125, 0.500] for F2 and [−2.4, −0.6] Hz for F4. Paired 95% bootstrap intervals across networks had to exclude zero in the specified directions. F3 guided earlier choices and was diagnostic here. Acceptance required at least four rearrangements, including alignment with S−, to preserve at least half the mean F1 change under the learned weights. This applied only to F1.

In two cohorts of 26 sessions (13 per state), we averaged features over nine independent circuits per simulated session. Within each cohort, we fitted L2-regularized logistic regression, holding out each session in turn and standardizing features on the other 25. We added the F2–F4 comparison after simulation. A full account of the model, with the equations, the sources of every parameter, the calibration and the control simulations, is given in the Supplementary Note.

LFP spectral analysis. For each band, the change at each stage was compared with BL (the post-period of the baseline session) by a paired t-test, with Šídák’s correction for the four comparisons (n = 13 mice; 12 after LTP).

## Supplementary Material

**Supplementary Table 1.** Forgotten-minus-remembered changes in F1–F4 and stimulus-specific memory gain for the learned trace and each trace intervention in the network model (Figure 3j,k). Values are means over 30 fresh networks, with replicate-bootstrap 95% intervals (10,000 bootstrap means) in brackets. Every intervention except reset matches the magnitude of the learned synaptic change.

| **Intervention** | **Stimu-lus-specific memory gain** | **ΔRelative gamma power (F1)** | **ΔAperiodic offset (F2)** | **ΔZe-ro-crossing rate (F3)** | **ΔTransient event rate (F4, Hz)** |
|---|---|---|---|---|---|
| Learned | 0.0604 [0.0561, 0.0642] | −0.0304 [−0.0354, −0.0256] | 0.176 [0.125, 0.228] | −0.0158 [−0.0192, −0.0123] | −0.859 [−1.052, −0.667] |
| Reset | 0.0000 [0.0000, 0.0000] | 0.0000 [0.0000, 0.0000] | 0.000 [0.000, 0.000] | 0.0000 [0.0000, 0.0000] | 0.000 [0.000, 0.000] |
| Isotropic random-ization | −0.0004 [−0.0021, 0.0014] | −0.0267 [−0.0319, −0.0220] | 0.182 [0.130, 0.234] | −0.0095 [−0.0129, −0.0062] | −0.815 [−1.008, −0.622] |
| Row shuffle | −0.0154 [−0.0177, −0.0131] | −0.0249 [−0.0298, −0.0203] | 0.176 [0.125, 0.229] | −0.0067 [−0.0100, −0.0033] | −0.748 [−0.948, −0.548] |
| Column shuffle | 0.0561 [0.0505, 0.0611] | −0.0304 [−0.0355, −0.0255] | 0.176 [0.125, 0.228] | −0.0157 [−0.0190, −0.0123] | −0.845 [−1.037, −0.652] |
| Conditioned-drive<br>preservation | 0.0671 [0.0644, 0.0698] | −0.0299 [−0.0352, −0.0251] | 0.174 [0.123, 0.228] | −0.0145 [−0.0177, −0.0112] | −0.882 [−1.082, −0.674] |
| S+-drive removal<br>(S+ ortho) | −0.0115 [−0.0133, −0.0098] | −0.0269 [−0.0323, −0.0220] | 0.185 [0.133, 0.237] | −0.0095 [−0.0130, −0.0058] | −0.815 [−1.015, −0.608] |
| S− alignment<br>(S− align) | −0.0409 [−0.0424, −0.0393] | −0.0364 [−0.0420, −0.0312] | 0.206 [0.153, 0.260] | −0.0221 [−0.0255, −0.0188] | −0.874 [−1.089, −0.659] |

Supplementary Note. The network model in full: equations, parameter choices and their sources, calibration, and the control simulations (provided as a separate PDF).

**Supplementary Fig. S1.**
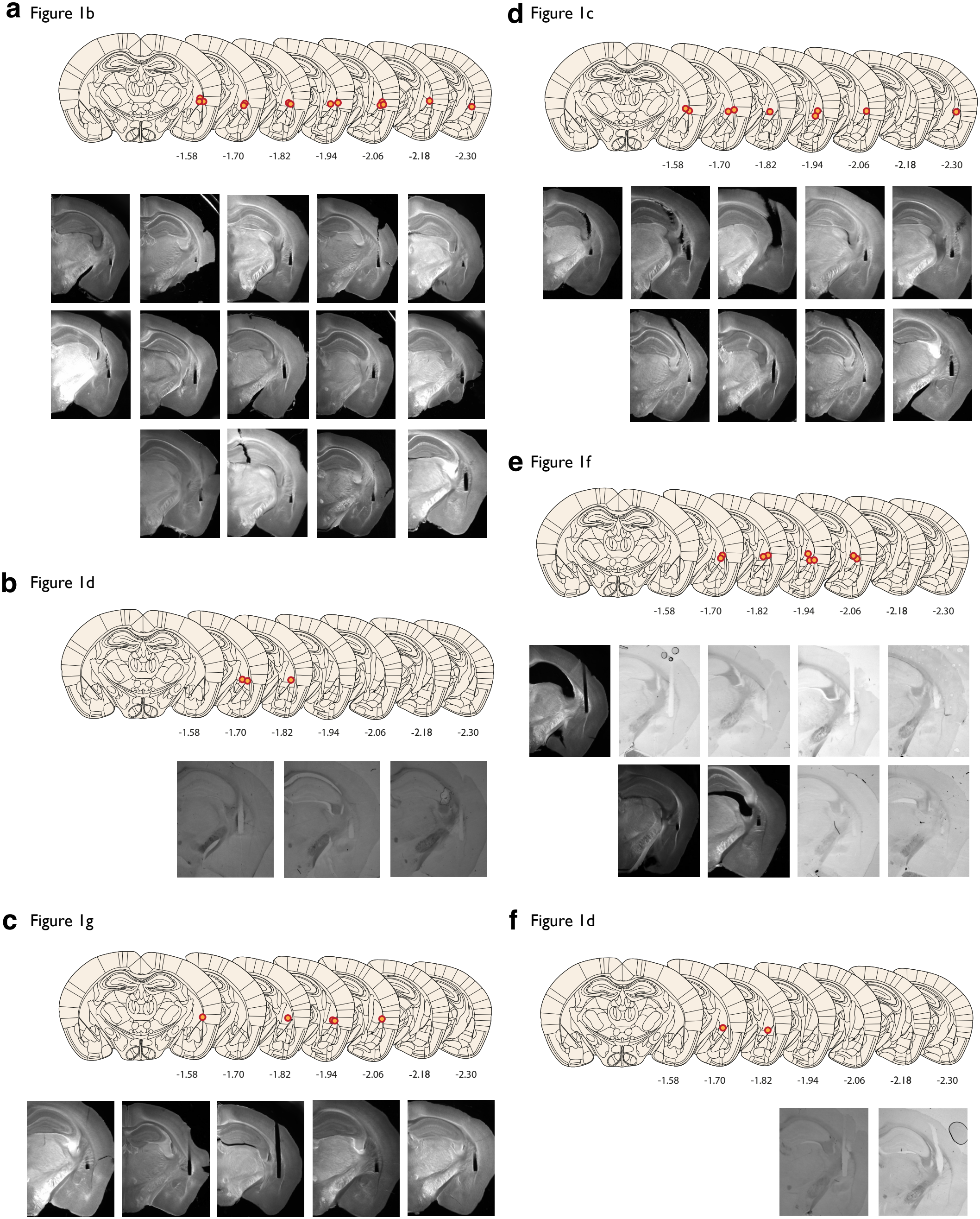
Optic fibre locations for behavioral experiments in Figure 1. **a**, Mice in Figure 1b. (b,f) Mice in Figure 1d. **c**, Mice in Figure 1g. **d**, Mice in Figure 1c. **e**, Mice in Figure 1f. Bright-field microscopy images of the right hemisphere of the mice included in Figure 1 are shown together with an approximate atlas location. Atlas slice numbers correspond to antero-posterior mm from bregma.

**Supplementary Fig. S2.**
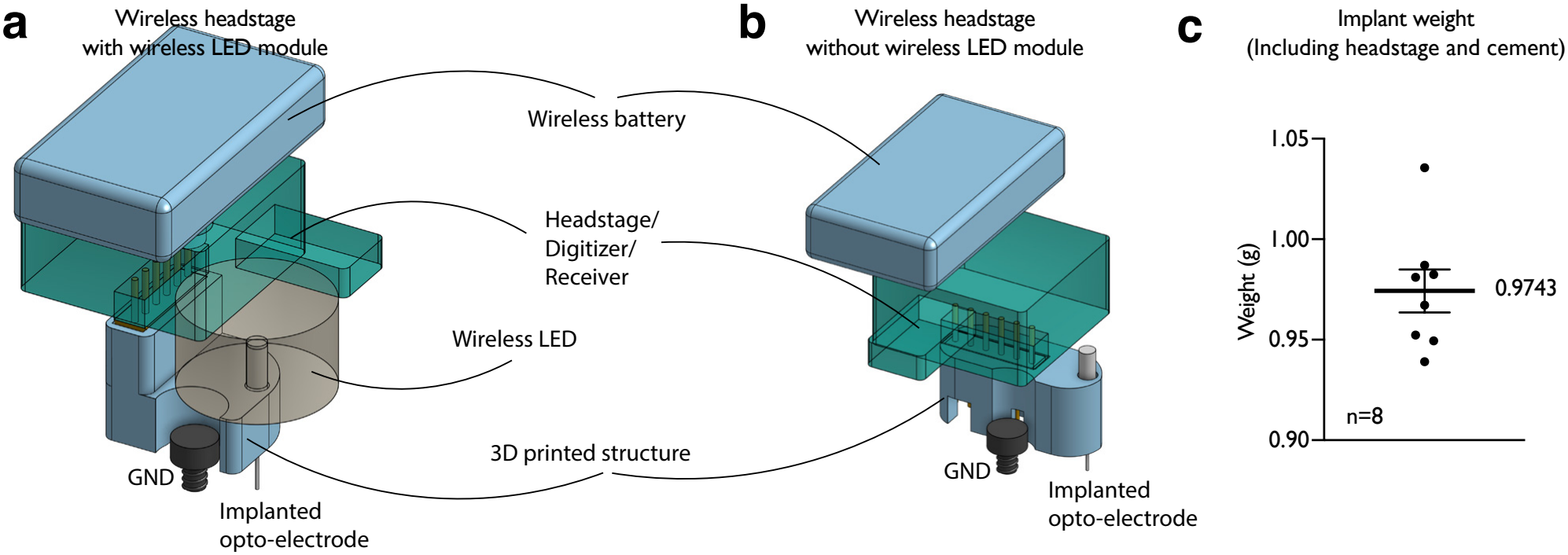
Custom-made 3D-printed headstages and holders. **a**, Wireless headstage with and (b) without the wireless LED module. Labeled parts: wireless battery, headstage/digitizer/receiver, wireless LED (a), 3D-printed structure, ground (GND) and implanted opto-electrode. **c**, Implant weight, including headstage and cement (n = 8 mice; mean 0.974 g; points, individual mice). The customizable 3D files for the headstage printable parts can be viewed and downloaded for free on https://l1nq.com/nup2qi1. The weight of the headstage was calculated on a subset of animals by weighing the whole headstage and all bonding material used for implanting (dental cement, etc).

**Supplementary Fig. S3.**
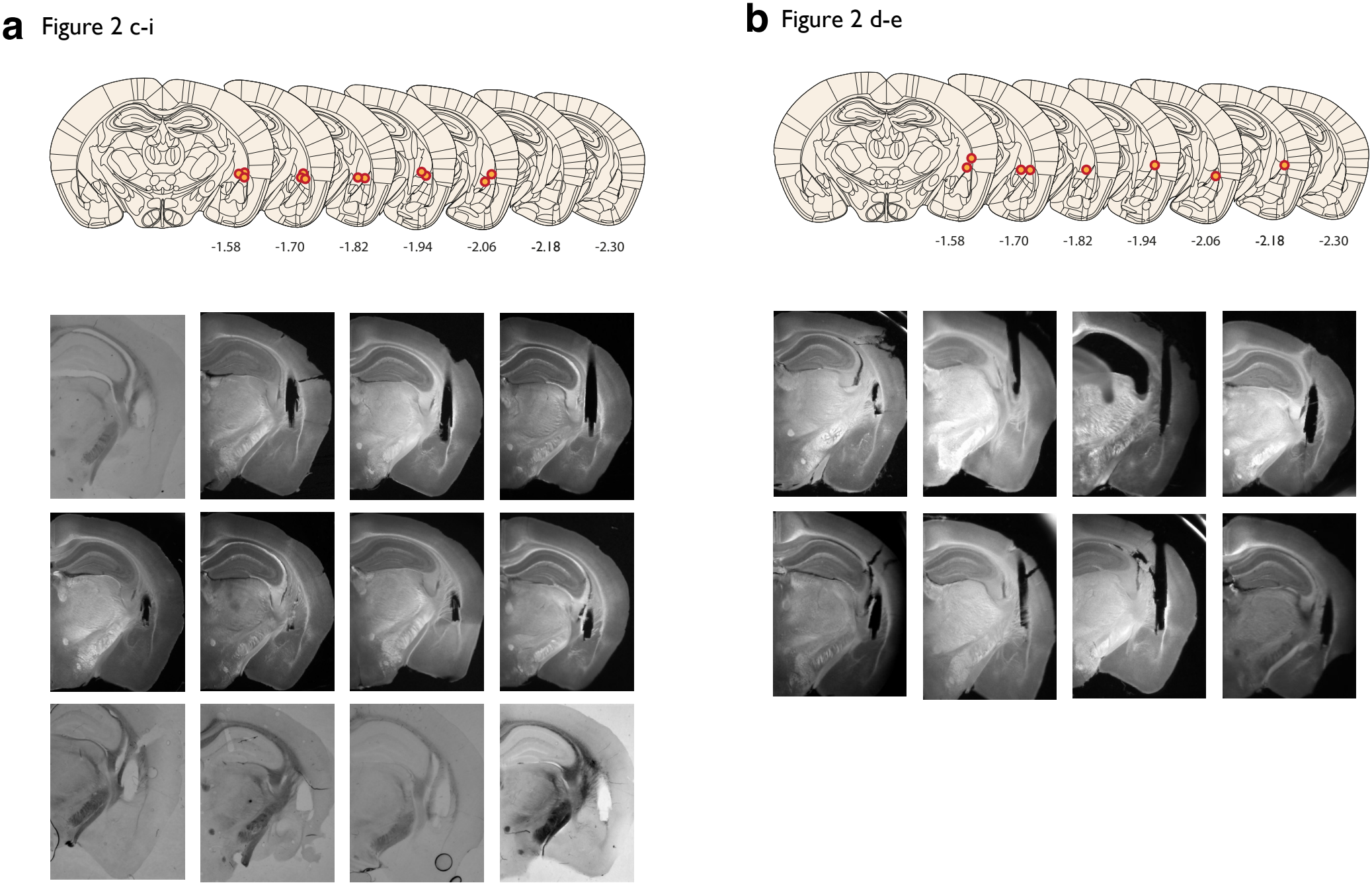
Opto-electrode locations for behavioral experiments in Figure 2. **a**, Mice in Figure 2c–i. **b**, The 8 mice with extinction in Figure 2d,e. Bright-field microscopy images of the right hemisphere of the mice included in Figure 2 are shown together with an approximate atlas location. Atlas slice numbers correspond to antero-posterior mm from bregma. The images show the end of the optic fibre, while the recording electrodes protruding ventrally 200-300 um from the tip of the fibre are not visible.

**Supplementary Fig. S4.**
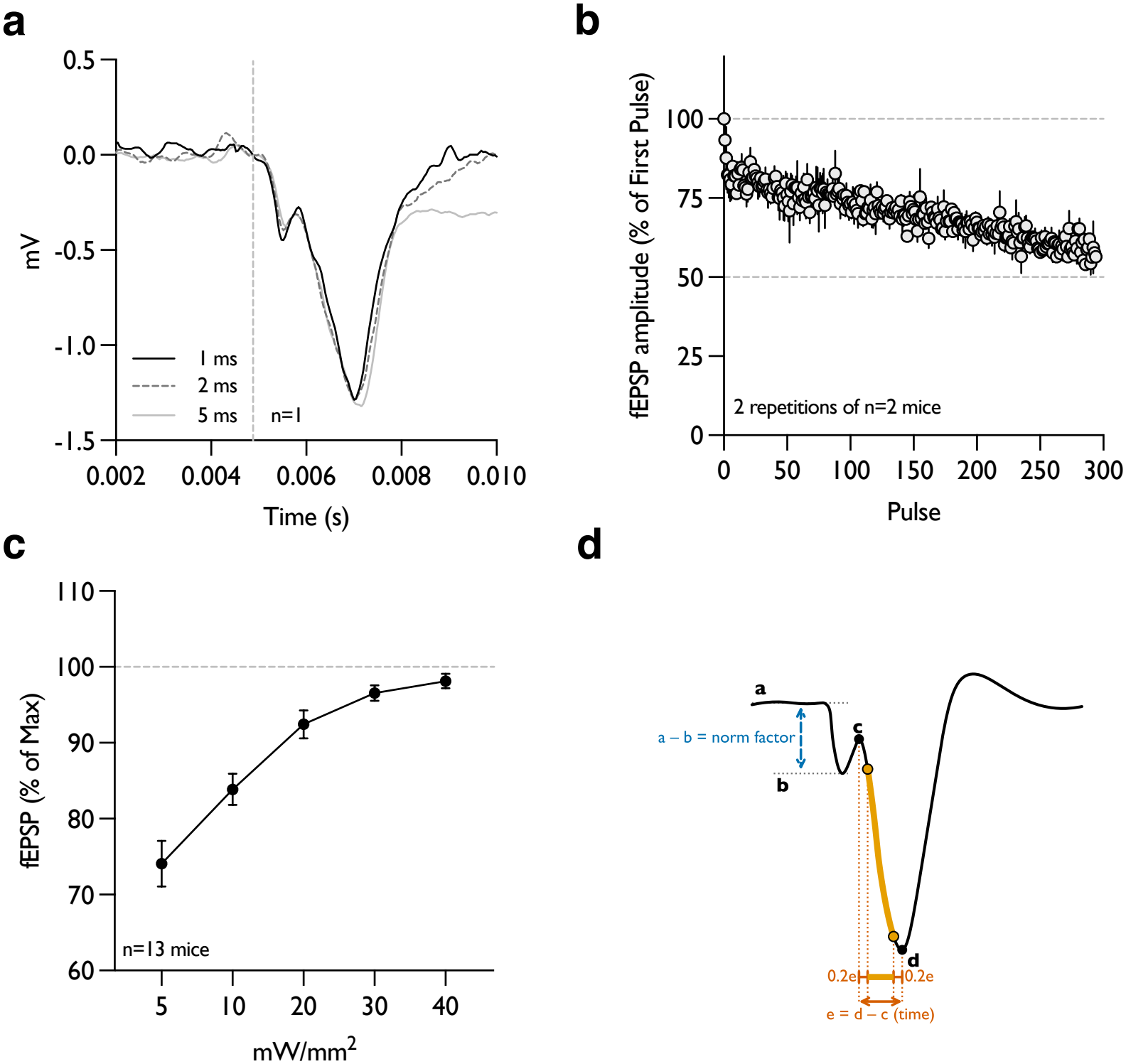
Evoked potentials measurements and characteristics. **a**, Example of evoked signals with different pulse lengths (same light intensity), showing no changes to the shape or latency of the evoked potential (pulse is given at time 0.005 s); **b**, Example of short-term depression observed during a 10 Hz (5 ms pulse length) train of 30 s, including 300 pulses (mean±SEM). As shown in **Supplementary Figure 5**, this depression recovers right after the train is finished; c, Input-Output curve for light intensity as a function of the maximum evoked fEPSP (mean±SEM); **d**, Measurements used to calculate the postsynaptic slope and to normalize it to the amplitude of the putative presynaptic signal (fibre volley), drawn on an artificial waveform. a, baseline; b, volley minimum; c, end of the volley; d, fEPSP peak. The slope is the linear fit between 20% and 80% of the time e from c to d (the first and last 0.2e are excluded). Each sweep is divided by the volley amplitude (a – b, norm. factor).

**Supplementary Fig. S5.**
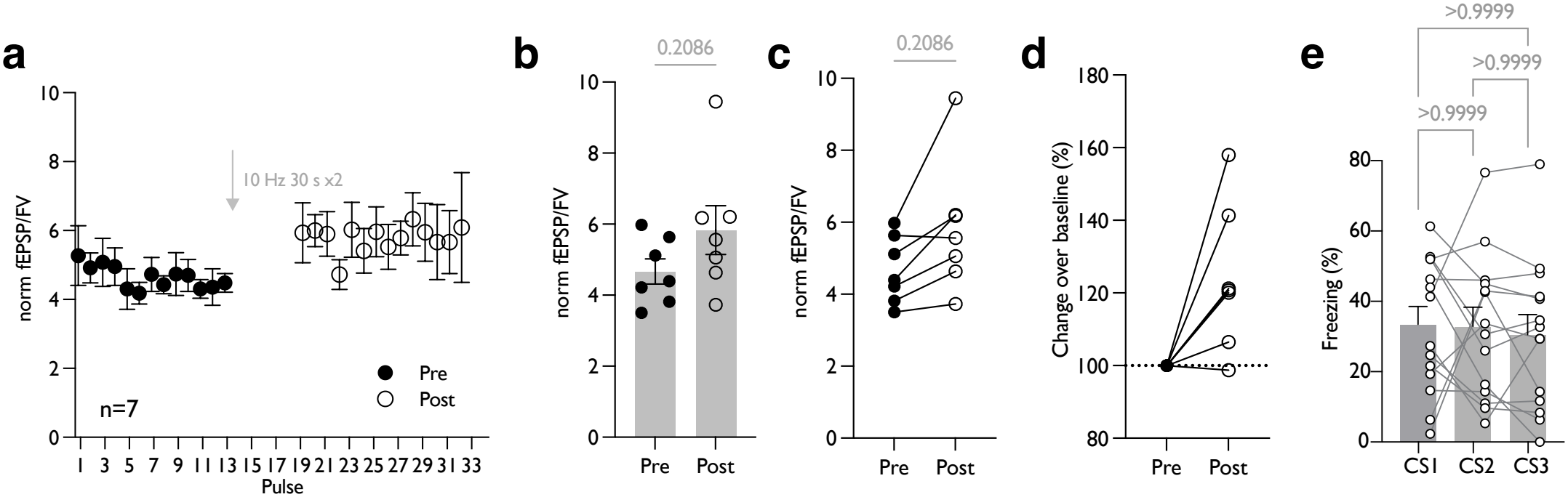
Effect of 10 Hz stimulation (used as a testing stimulus) on evoked potentials. **a**, fEPSP amplitude normalized to the fibre volley (norm. fEPSP/FV in each sweep, averaged across mice) at each test pulse before (Pre, filled) and after (Post, open) the 10 Hz stimulation (30 s, twice; arrow); n = 7 mice, mean ± s.e.m. **b**, Mean Pre and Post values for each mouse (p = 0.2086, paired t-test). **c**, The same values joined for each mouse (p = 0.2086). **d**, Post as a percentage of Pre in each mouse. **e**, Freezing (%) during the first, second and third CS train (CS1–CS3; p > 0.9999 for each comparison; n = 14 mice, Friedman test with Dunn’s multiple comparisons). A short-term plasticity form is observed after application of the 10 Hz stimulation protocol (300 pulses, 2 trains separated by 1 min). Therefore, our measurements of synaptic strength with single-pulse stimulation are made just before the behavioral testing to prevent any possible signal contamination from the 10 Hz stimulation.

**Supplementary Fig. S6.**
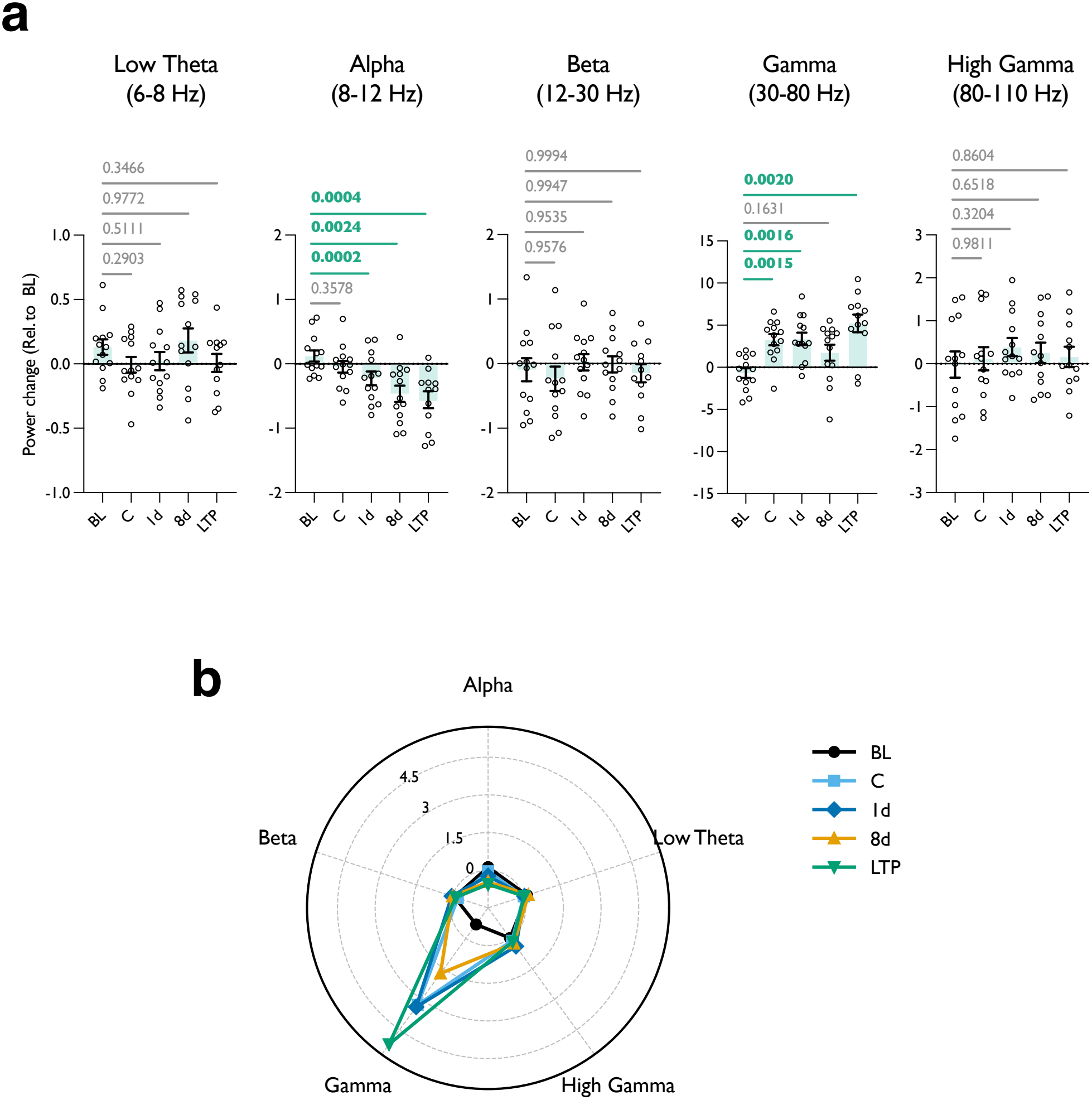
Band-power changes after the CS across memory stages. **a**, Change in oscillatory power in the low theta (6–8 Hz), alpha (8–12 Hz), beta (12–30 Hz), gamma (30–80 Hz) and high gamma (80–110 Hz) bands after the last CS train of each session, relative to the period before the first CS train of the baseline session: baseline (BL), conditioning (C), 24 h (1d), 8 days (8d) and after LTP induction (LTP). Gamma power rose after conditioning (p = 0.0015) and at 24 h (p = 0.0016), did not differ from BL at 8 days (p = 0.1631) and rose again after LTP (p = 0.0020). Each stage was compared against BL by paired t-test, with Šídák’s correction for the four comparisons, for each band; values are the mean of the four electrodes; n = 13 mice (12 after LTP; one recording lost its signal). Gamma also changed across the five stages (repeated-measures ANOVA with the Greenhouse–Geisser correction, p < 0.0001). **b**, Radar plot of the mean change in each band in (a) at each stage. Data are mean ± s.e.m.; individual points are single animals.

**Supplementary Fig. S7.**
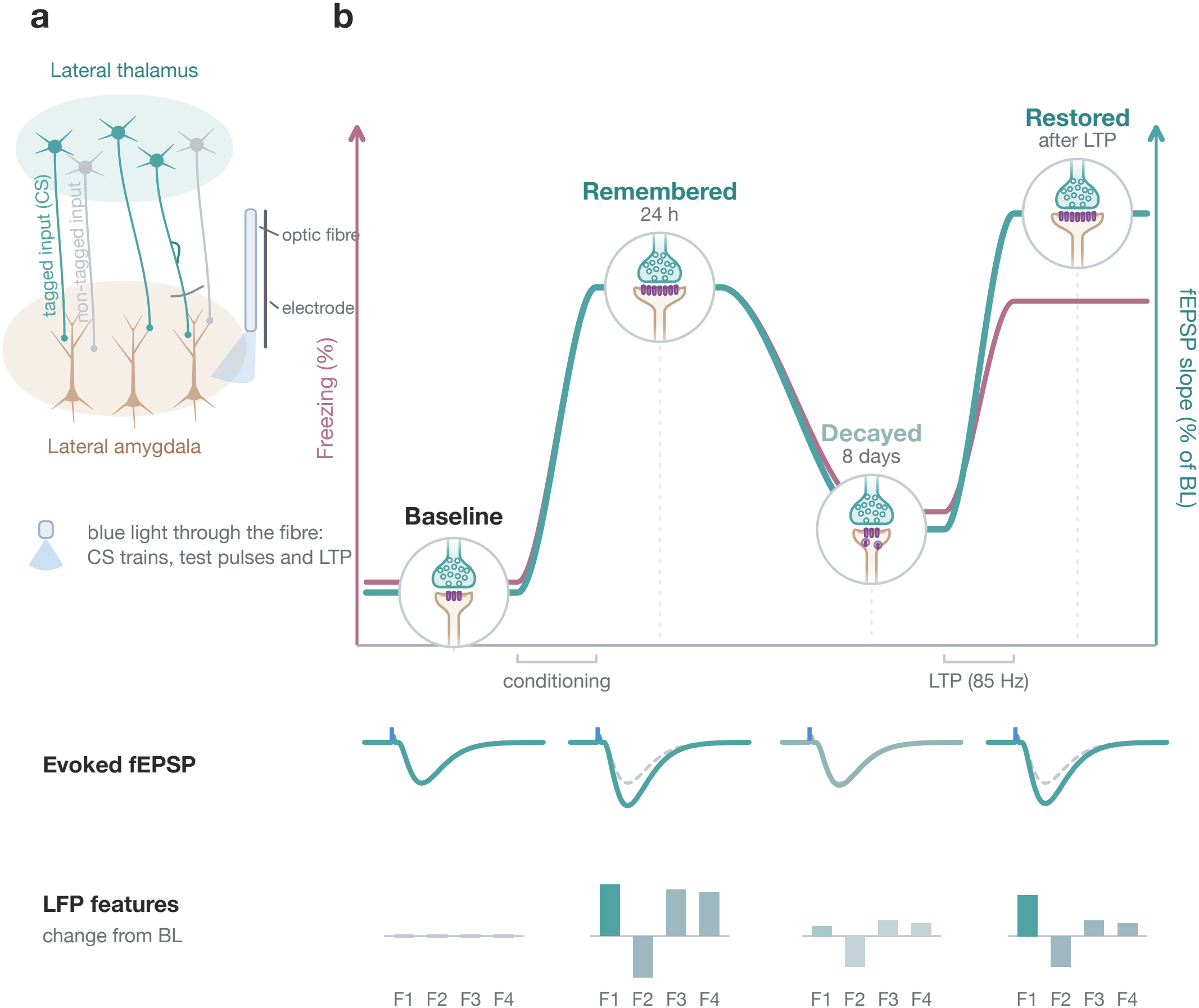
Memory decay as a reversal of the synaptic potentiation that encodes learning. **a**, Experimental configuration. AAV-oChIEF was expressed in lateral thalamic neurons; their axons to the lateral amygdala (LA) carry the conditioned stimulus (CS) and are the tagged input (teal). Other thalamic axons are untagged (grey). An optrode in the LA delivers blue light through an optic fibre (CS trains, single test pulses and the LTP protocol) and records the light-evoked field response and the local field potential through an adjacent electrode. **b**, Proposed trajectory of the memory trace. Conditioning potentiates the tagged thalamo-amygdala synapses: AMPA receptor content and spine size increase (synapse icons), the light-evoked fEPSP slope rises (right axis, teal) and freezing to the CS appears (left axis, rose). Over 8 days the memory decays, the synapses depotentiate with receptors removed from the postsynaptic membrane, and both measures return toward baseline. An optogenetic LTP protocol (85 Hz) re-potentiates the same inputs and restores both, with synaptic strength not reinstated at its original value. Curves are schematic and do not show measured group means. Evoked fEPSP: responses to single light pulses delivered before each test session, so synaptic strength is read out without recalling the memory. Dashed, the baseline response, repeated for comparison. Blue tick, the light pulse. LFP features: change from each animal’s pre-conditioning baseline in the four features used to classify memory state: F1, relative gamma power; F2, aperiodic offset; F3, zero-crossing rate; F4, transient event rate. Bars above the line are increases; below are decreases. At 24 h, F1, F3 and F4 increase and F2 decreases; by 8 days, F1, F3 and F4 return toward baseline, paralleling behavioral decay; after LTP, relative gamma power rises again, while no feature differs significantly between 8 days and after LTP. These changes are present in recordings made before recall, and relative gamma power alone predicts the memory state of a held-out mouse.

