## Supplementary Note for "Synaptic depotentiation underlies a form of memory decay"

### Calcium-dependent synaptic memory and passive weakening

Mathematical specification, calibration, and analysis of Figure 3g–m

#### 1 Stimulus discrimination and spontaneous activity

We tested whether spontaneous activity still differs between two retention states when the gain in stimulus discrimination is small or negative. We rearranged the changes in sensory weights acquired during conditioning and measured both stimulus responses and spontaneous currents in each network. Figure 3, reproduced on the next page, shows the model and the results in panels g–m.

**Response gain.** We measured the difference in responses to a conditioned stimulus and a comparison stimulus. The change in that difference from its preconditioning value defines the gain. We repeated these measurements as the sensory weights returned toward baseline.

**Spontaneous activity.** At two retention coordinates, we averaged the synaptic current over excitatory units. From this signal we estimated relative gamma power, a spectral intercept, the fraction of zero crossings and the transient rate.

**Classification error.** In two separate cohorts we used the four features to distinguish the two prescribed retention states. Each observation was a simulated session in which we averaged the features of nine independently generated circuits.

The conditioning trials and probes use instantaneous currents. The spontaneous simulations use the same connections and weights, with additional conductance-dependent currents, delays, short-term plasticity, inhibitory adaptation and population events. The same selected parameters enter both calculations. When we used the extended dynamics throughout in a separate study, the mean gain fell below the required minimum (Table 5).

> **Why the event times agree.** The probability of a population event depends on the fraction of the initial change in synaptic weights that remains. At any given retention coordinate this fraction is the same for every nonzero displacement tested. With the same random draws, all six rearrangements therefore give the same event times as the learned weights. The currents, spectra and detected peaks may still differ. Section 10.4 compares the rearrangements with and without the effects of these events.

##### 1.1 Biological motivation

Conditioning changes sensory responses and synaptic efficacy in the lateral amygdala (Rogan et al., 1997; McKernan and Shinnick-Gallagher, 1997). Evidence for the roles of voltage-gated calcium channels and NMDA receptors motivates the two gates in our plasticity rule (Weisskopf et al., 1999; Bauer, Schafe, et al., 2002). CaMKII activation and AMPA-receptor trafficking suggest how a change at sensory synapses can persist (Rodrigues et al., 2004; Rumpel et al., 2005). Experimentally induced long-term depression (LTD) and long-term potentiation (LTP) can suppress and reinstate a conditioned response (Nabavi et al., 2014). The relative weights of the gates, the numerical rate coefficients and the law of passive weakening remain modeling choices.

##### 1.2 Notation

The network has $N = N_E + N_I$ units, with excitatory indices $E = \{1, \ldots, 80\}$ and inhibitory indices $I = \{81, \ldots, 100\}$, and $d = 20$ sensory channels. We write $X \in \mathbb{R}^N$ for the neural state and $r = \tanh X$ for the centered activity. The matrices $W$ and $A$ give the recurrent and sensory weights, respectively. The change in sensory weights during conditioning is $D = A^{\mathrm{L}} - A^0$, where $A^0$ is the initial matrix and $A^{\mathrm{L}}$ the learned matrix. Time within trials advances in steps of $\Delta t = 0.001$ s. We use $t$ for time within a trial in the dynamical equations and for the dimensionless retention coordinate in the law of passive weakening. The model specifies no conversion between these time scales.

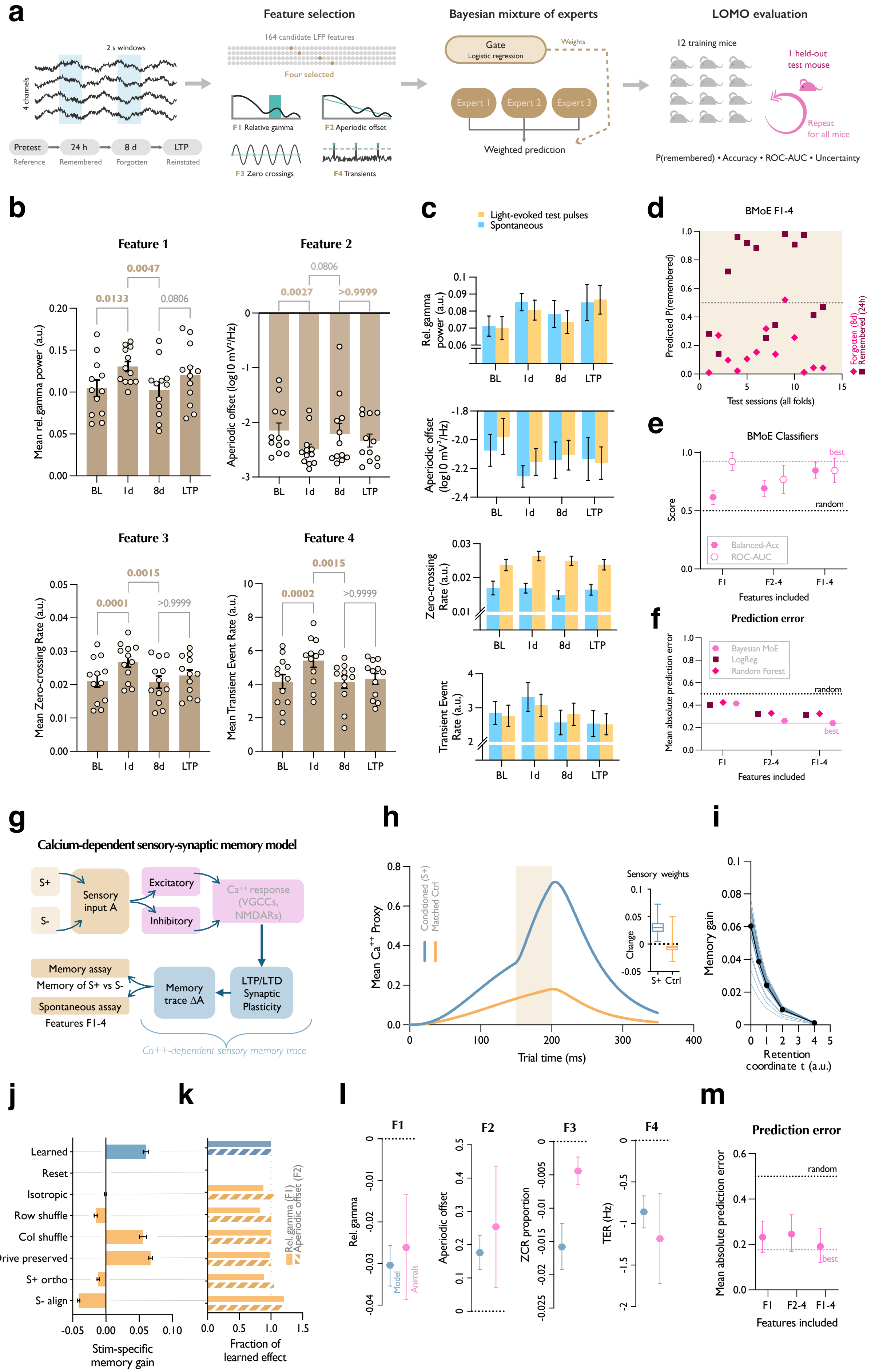


a
2 s windows
4 channels
Pretest
Reference
24 h
Remembered
8 d
Forgotten
LTP
Reinstated
Feature selection
164 candidate LFP features
Four selected
F1 Relative gamma
F2 Aperiodic offset
F3 Zero crossings
F4 Transients
Bayesian mixture of experts
Gate
Logistic regression
Weights
Expert 1
Expert 2
Expert 3
Weighted prediction
LOMO evaluation
12 training mice
1 held-out test mouse
Repeat for all mice
P(remembered) • Accuracy • ROC-AUC • Uncertainty
b
Feature 1
Mean rel. gamma power (a.u.)
0.00 0.05 0.10 0.15 0.20
0.0133
0.0047
0.0806
BL 1d 8d LTP
Feature 2
Aperiodic offset (log10 $mV^2$/Hz)
0 -1 -2 -3
0.0027
0.0806
>0.9999
BL 1d 8d LTP
Feature 3
Mean Zero-crossing Rate (a.u.)
0.00 0.01 0.02 0.03 0.04 0.05
0.0001
0.0015
>0.9999
BL 1d 8d LTP
Feature 4
Mean Transient Event Rate (a.u.)
0 2 4 6 8 10
0.0002
0.0015
>0.9999
BL 1d 8d LTP
c
Light-evoked test pulses
Spontaneous
Rel. gamma power (a.u.)
0.06 0.07 0.08 0.09 0.1
BL 1d 8d LTP
Aperiodic offset (log10 $mV^2$/Hz)
-1.8 -2.0 -2.2 -2.4
BL 1d 8d LTP
Zero-crossing Rate (a.u.)
0.01 0.02 0.03
BL 1d 8d LTP
Transient Event Rate (a.u.)
2 3 4
BL 1d 8d LTP
d
BMoE F1-4
Predicted P(remembered)
0.0 0.2 0.4 0.6 0.8 1.0
0 5 10 15
Test sessions (all folds)
Forgotten (8d)
Remembered (24h)
e
BMoE Classifiers
Score
0.0 0.5 1.0
best
random
Balanced-Acc
ROC-AUC
F1 F2-4 F1-4
Features included
f
Prediction error
Mean absolute prediction error
0.0 0.2 0.4 0.6 0.8 1.0
Bayesian MoE
LogReg
Random Forest
random
best
F1 F2-4 F1-4
Features included
g
Calcium-dependent sensory-synaptic memory model
S+
S-
Sensory input A
Excitatory
Inhibitory
$Ca^{++}$ response (VGCCs, NMDARs)
LTP/LTD Synaptic Plasticity
Memory trace ΔA
Memory assay
Memory of S+ vs S-
Spontaneous assay
Features F1-4
Ca++-dependent sensory memory trace
h
Mean $Ca^{++}$ Proxy
0.0 0.2 0.4 0.6 0.8
Conditioned (S+)
Matched Ctrl
0 100 200 300 400
Trial time (ms)
Sensory weights
Change
-0.05 0 0.05 0.1
S+ Ctrl
i
Memory gain
0 0.02 0.04 0.06 0.08 0.1
0 1 2 3 4 5
Retention coordinate t (a.u.)
j
Learned
Reset
Isotropic
Row shuffle
Col shuffle
Drive preserved
S+ ortho
S- align
-0.05 0.00 0.05 0.10
Stim-specific memory gain
k
Rel. gamma (F1)
Aperiodic offset (F2)
0.0 0.5 1.0 1.5
Fraction of learned effect
l
F1
Rel. gamma
0 -0.01 -0.02 -0.03 -0.04
Model
Animals
F2
Aperiodic offset
0 0.1 0.2 0.3 0.4 0.5
F3
ZCR proportion
0 -0.005 -0.01 -0.015 -0.02 -0.025
F4
TER (Hz)
0 -0.5 -1 -1.5 -2
m
Prediction error
Mean absolute prediction error
0.0 0.2 0.4 0.6
random
best
F1 F2-4 F1-4
Features included

### 2 Network, conditioning and passive weakening

Each network realization fixes the recurrent weights, the sensory connections and the two stimuli. Conditioning changes the strengths of the sensory connections to excitatory units. To measure the effect on discrimination, we present both stimuli before and after conditioning with the same realizations of the noise. Time steps are numbered from zero.

#### 2.1 Excitatory and inhibitory connections

Glutamatergic principal neurons predominate in the basolateral amygdala, which also contains a smaller population of interneurons (McDonald, 1992; Paré and Gaudreau, 1996; Faber et al., 2001). Parvalbumin-positive interneurons form networks of chemical and electrical synapses and respond rapidly (Muller et al., 2005; Woodruff and Sah, 2007). Inhibition influences plasticity in the lateral amygdala and the expression of fear (Bauer and LeDoux, 2004; Lucas et al., 2016). We represent all interneurons by one inhibitory population. The choice of 80 excitatory and 20 inhibitory units fixes both the network size and the relative sizes of the populations.

Column $j$ of $W$ gives the outgoing weights of unit $j$. For $i \neq j$ let $B_{ij} \sim \mathrm{Bernoulli}(0.2)$ and $G_{ij} \sim N(0, 1)$, with all draws independent. Set $(s_j, q_j) = (1, 1)$ for $j \in E$ and $(-1, 1.424811)$ for $j \in I$. Writing $\rho$ for the spectral radius, we set

$$\widetilde{W}_{ij} = B_{ij}|G_{ij}|s_j q_j, \qquad \widetilde{W}_{ii} = 0, \qquad W = 0.834661\, \widetilde{W}/\rho(\widetilde{W}). \tag{1}$$

Thus, the outgoing weights of each excitatory unit are nonnegative and those of each inhibitory unit are nonpositive. The sign of a current contribution $W_{ij}r_j$ also depends on the centered activity $r_j$, which can be negative. We chose the inhibitory multiplier and spectral radius during calibration. The radius alone does not establish global stability. The absolute Gaussian weights and rescaling are modeling choices motivated by the literature on recurrent networks (Wilson and Cowan, 1972; Sompolinsky et al., 1988).

Each sensory connection is present independently with probability $p_A = 0.35$. On a present connection the initial weight is a lognormal random variable with log-mean $-0.1$ and log-standard deviation 0.35, multiplied by 0.033663 for excitatory targets and 0.009406 for inhibitory targets. These scales include the selected multiplier 0.748064 for all sensory weights and a further factor 0.838257 for inhibitory targets. Potentiation of auditory afferents to the lateral amygdala has been observed after conditioning (Rogan et al., 1997; McKernan and Shinnick-Gallagher, 1997; Bauer, Schafe, et al., 2002). We therefore considered plasticity at sensory synapses alongside two alternatives, plasticity at recurrent synapses alone and at both types of synapse. The selected rule changes only sensory weights onto excitatory units.

#### 2.2 Conditioned and comparison stimuli

We choose two stimuli of equal strength before projection onto the network by drawing disjoint sets of five channels uniformly without replacement. Their indicator vectors $S_+, S_- \in \{0, 1\}^{20}$ represent the conditioned and comparison stimuli. Both have norm $\sqrt{5}$. Only $S_+$ is paired with reinforcement. The channel patterns are simulated.

The sensory current $A(t)S(t)$ reaches both populations. A weight $A_{ik}$ can change only if $i \in E$ and $A^0_{ik} > 0$. All initially absent connections stay absent, and the sensory weights onto inhibitory units stay fixed.

#### 2.3 Baseline neuronal dynamics

Conditioning and the two probes start from a common baseline. For excitatory units the relaxation time and bias are $(\tau_i, b_i) = (26.404943\,\mathrm{ms}, 0.067862)$. For inhibitory units they are $(8.073809\,\mathrm{ms}, 0.117829)$. With neuronal noise $U$, specified below, the dynamics outside the reinforcement period are

$$\tau_i \dot{X}_i(t) = -X_i(t) + (Wr(t))_i + (A(t)S(t))_i + b_i + \tau_i U_i(t), \qquad r_i(t) = \tanh X_i(t). \tag{2}$$

Since $r_i$ can be negative, it represents centered activity and cannot be read as a firing rate in hertz. The shorter inhibitory time scale agrees qualitatively with the physiological observations (Faber et al., 2001; Woodruff and Sah, 2007). We selected the two time constants and biases in simulations.

To compute the deterministic baseline $\bar{X}$, set $S = U = 0$, start from $X^0 = 0$ and take 5,000 Euler steps,

$$X_i^{n+1} = X_i^n + \Delta t\, \frac{-X_i^n + (W \tanh X^n)_i + b_i}{\tau_i}. \tag{3}$$

At the last iterate compute $\max_i \left(|-X_i + (W \tanh X)_i + b_i|/\tau_i\right)$. If this residual exceeds $10^{-6}$, restart at zero and take 20,000 steps. The final state $\bar{X}$ initializes conditioning, the probes and the spontaneous simulations.

#### 2.4 Stochastic forcing and numerical integration

An Ornstein–Uhlenbeck (OU) process drives each unit. Its correlation time is $\tau_U = 4\,\mathrm{ms}$. With $\rho_U = \exp(-\Delta t/\tau_U)$, the discrete recursion is

$$U_i^{n+1} = \rho_U U_i^n + \sigma_U \sqrt{\frac{1-\rho_U^2}{2\tau_U}}\, \xi_i^n, \qquad \xi_i^n \overset{\mathrm{iid}}{\sim} N(0,1), \quad \sigma_U = 0.05. \tag{4}$$

Each trial starts at $X^0 = \bar{X}$ with $U_i^0 \sim N(0, 0.02^2)$. The reinforcing current $I_{\mathrm{US}}^n$ vanishes outside the reinforcement period. At step $n$ we first compute

$$X_i^{n+1} = X_i^n + \Delta t \big[ \frac{-X_i^n + (Wr^n)_i + (A^n S^n)_i + b_i + I_{\mathrm{US},i}^n}{\tau_i} + U_i^n \big]. \tag{5}$$

We then advance $U$ by Eq. (4) and update the calcium variables. The colored noise models irregular activity (Destexhe et al., 2001). Its amplitude has no direct interpretation as a measured synaptic conductance.

#### 2.5 Calcium dynamics

For each excitatory unit $i$ and sensory channel $k$, the dimensionless calcium proxy $C_{ik}$ depends on the recent activity of channel $k$ and the depolarization of unit $i$. We compute it even for absent connections. The connectivity mask first enters the weight update. The presynaptic trace $p_k$ satisfies

$$\tau_{\mathrm{pre}} \dot{p}_k = -p_k + S_k(t), \qquad \tau_{\mathrm{pre}} = 20\,\mathrm{ms}. \tag{6}$$

After the neural update, the depolarization relative to baseline is $V_i^{n+1} = X_i^{n+1} - \bar{X}_i$. We evaluate both voltage gates at this value.

$$g_i^{\mathrm{NMDA}} = \mathrm{sigm}\big(\frac{V_i - 0.25}{0.07}\big), \qquad g_i^{\mathrm{VGCC}} = \mathrm{sigm}\big(\frac{V_i - 0.50}{0.08}\big), \qquad g_i = 0.75 g_i^{\mathrm{NMDA}} + 0.25 g_i^{\mathrm{VGCC}}, \tag{7}$$

where $\mathrm{sigm}(z) = (1 + e^{-z})^{-1}$. The calcium proxy follows

$$\tau_C \dot{C}_{ik} = -C_{ik} + g_i p_k, \qquad \tau_C = 50\,\mathrm{ms}. \tag{8}$$

Initialize $p = C = 0$ at the start of each trial. The Euler step for $p$ uses $S^n$, and the subsequent step for $C$ uses $p^{n+1}$ and $X^{n+1}$. The product $g_i p_k$ represents coincidence between presynaptic activity and postsynaptic depolarization. NMDA receptors and L-type voltage-gated calcium channels (VGCCs) contribute to amygdala plasticity and fear learning. Dendritic calcium events can induce plasticity in either direction (Weisskopf et al., 1999; Bauer, Schafe, et al., 2002; Humeau and Lüthi, 2007). The weights in Eq. (7) and the time constants specify a model for this dependence. They give no estimate of the calcium concentration or the fraction entering through either channel.

#### 2.6 Calcium-dependent plasticity at sensory synapses

The dependence of potentiation and depression on calcium determines the direction of the local synaptic change. We use the smooth functions

$$F_P(C) = \mathrm{sigm}\big(\frac{C - \theta_P}{\epsilon_C}\big), \qquad F_D(C) = \mathrm{sigm}\big(\frac{C - \theta_D}{\epsilon_C}\big) - \mathrm{sigm}\big(\frac{C - \theta_P}{\epsilon_C}\big), \tag{9}$$

where $\theta_D = 0.12$, $\theta_P = 0.52$ and $\epsilon_C = 0.04$. Intermediate calcium levels favor depression and high levels favor potentiation (Shouval et al., 2002; Graupner and Brunel, 2012). To limit changes in the total sensory weight onto unit $i \in E$, define

$$e_i(A) = \frac{\sum_k A_{ik} - (\sum_k A_{ik}^0 + 10^{-12})}{\sum_k A_{ik}^0 + 10^{-12}}, \qquad A_{ik}^{\min} = 0.5 A_{ik}^0, \quad A_{ik}^{\max} = 2.2 A_{ik}^0.$$

On eligible connections the drift is

$$\dot{A}_{ik} = \eta_P F_P(C_{ik})(A_{ik}^{\max} - A_{ik}) - \eta_D F_D(C_{ik})(A_{ik} - A_{ik}^{\min}) - \eta_H e_i(A) A_{ik}. \tag{10}$$

Here $\eta_P = 12.0$, $\eta_D = 0.18$ and $\eta_H = 0.80$ in inverse seconds. At steps $0, 5, \ldots, 345$, we evaluate Eq. (10) at the updated calcium level and the current weights, take an Euler step of length $5\Delta t$ and clip each result to $[A_{ik}^{\min}, A_{ik}^{\max}]$. The last term penalizes changes in the row sum without requiring exact conservation. Inhibitory plasticity can balance excitation in other models (Vogels et al., 2011). Here the penalty acts on sensory synapses onto excitatory units.

Disabling calcium entry and disabling plasticity give different updates. Indeed, Eq. (9) gives $F_D(0) = \mathrm{sigm}(-3) - \mathrm{sigm}(-13) \simeq 0.0474$. Calcium resets between trials, but a change in synaptic weight persists. Studies of signaling and receptor trafficking motivate this distinction (Rodrigues et al., 2004; Rumpel et al., 2005; Yu et al., 2008). We chose $\eta_P$ during calibration against relative gamma power.

#### 2.7 Conditioning trials

Each of six cycles consists of an $S_+$ trial followed by an $S_-$ trial. In each 350 ms trial the stimulus is present during $[0, 200)$ ms. On $S_+$ trials all excitatory units receive the same reinforcing current $I_{\mathrm{US}} = 0.6$ during $[150, 200)$ ms. There is no reinforcement on $S_-$ trials. In an earlier control, reinforcement followed the stimulus during $[300, 350)$ ms.

We model a long interval between trials by reinitializing the neural state, the noise, the presynaptic traces and calcium at the start of each trial. Only the changes in the sensory matrix carry over. For an auxiliary comparison we record a template $h$. Its component $h_i$ is the mean of $r_i^+ = (1 + \tanh X_i)/2$ just before the neural updates at steps 150–199 of the final $S_+$ trial.

#### 2.8 Response gain in matched probes

To measure discrimination at fixed sensory weights, we disable plasticity and present $S_+$ or $S_-$ during $[150, 400)$ ms of a 550 ms probe. For a stimulus $S$ and matrix $A$, let $q(S; A) \in \mathbb{R}^{N_E}$ have entries equal to the mean of $r_i^+$ during $[200, 400)$ ms minus its mean during $[0, 150)$ ms, both sampled before the neural update. The population response and the difference between stimuli are

$$R(S; A) = \frac{1}{N_E} \sum_{i \in E} q_i(S; A), \qquad D_{\mathrm{resp}}(A) = R(S_+; A) - R(S_-; A). \tag{11}$$

We measure the change in discrimination relative to the preconditioning matrix $A^0$ by

$$M(A) = D_{\mathrm{resp}}(A) - D_{\mathrm{resp}}(A^0). \tag{12}$$

For both stimuli and every matrix, the probes in one network use the same initial conditions and OU innovations. Suppose $AS = A'S$ for the stimulus under consideration. The sensory currents then agree during presentation and vanish outside it. If $X^n(A) = X^n(A')$, the recurrent terms in Eq. (5) agree as well. Hence, $X^{n+1}(A) = X^{n+1}(A')$. Starting from $\bar{X}$ gives identical trajectories and $R(S; A) = R(S; A')$. This identity explains several effects in Figure 3j.

The auxiliary score is $c(A) - c(A^0)$, where $c(A) = \cos(q(S_+; A), h) - \cos(q(S_-; A), h)$. We set a cosine to zero if the product of the vector norms is at most $10^{-12}$. Both terms use the same final template. The original preconditioning calculation omitted $h$. We recomputed all 240 missing entries separately. The score enters neither the gain in Eq. (12) nor the selection criteria.

#### 2.9 Passive weakening

We prescribe the return of each weight toward its value before conditioning. At the dimensionless retention coordinate $t \geq 0$, set

$$A(t) = A^0 + e^{-t} D, \qquad t \in \{0, 0.5, 1, 2, 4\} \text{ for the probes.} \tag{13}$$

This rule moves both potentiated and depressed weights toward baseline. At $t = 4$ the remaining fraction is $e^{-4} \simeq 0.018316$. Each probe starts afresh. With matched noise, holding $A = A^{\mathrm{L}}$ reproduces the initial gain. Resetting $A = A^0$ gives $M(A^0) = 0$ by Eq. (12).

Studies of depotentiation, extinction and receptor endocytosis motivate the question of how conditioned responses decline (J. Kim et al., 2007; Dalton et al., 2008; Nabavi et al., 2014). We assume exponential weakening. No conversion of $t$ to hours or days has been established, and the rule leaves extinction and interference outside the model.

### 3 Spontaneous currents and their measurement

Figure 3k–l compares spontaneous activity at two retention coordinates. In each simulation we start at $\bar{X}$, run the network for 6 s and analyze the last 4.5 s. We compare the mean current $Y$ used in the figure with the mean current $L$ obtained when recurrent interactions act instantaneously. The difference between the two calculations concerns both the evolution of the neural state and the currents that enter the average.

#### 3.1 Mean current with instantaneous interactions

In the reference calculation, recurrent activity acts without delay and each sensory channel receives rectified OU noise. With independent standard normal innovations $\zeta_k^n$, write

$$Z_k^{n+1} = \rho_{\mathrm{bg}} Z_k^n + \sigma_{\mathrm{bg}} \sqrt{1 - \rho_{\mathrm{bg}}^2}\, \zeta_k^n, \qquad S_{\mathrm{bg},k}^n = \max(0, \mu_{\mathrm{bg}} + Z_k^n), \tag{14}$$

where $\rho_{\mathrm{bg}} = e^{-\Delta t/\tau_{\mathrm{bg}}}$, $\tau_{\mathrm{bg}} = 1.5\,\mathrm{ms}$ and $\mu_{\mathrm{bg}} = 0.070010542$. Before rectification, the stationary standard deviation is $\sigma_{\mathrm{bg}} = 0.012367995$. It equals the base value 0.0082158384 at fixed diffusion intensity times the selected factor 1.505384, up to rounding. We chose the correlation time in the earlier study of relative gamma power.

Average the recurrent and sensory currents over the excitatory targets to obtain

$$L^n = \frac{1}{N_E} \sum_{i \in E} \left[ (W r^n)_i + (A S^n_{\mathrm{bg}})_i \right]. \tag{15}$$

In the reference calculation the index on $Z^n$ labels the sample used for $L^n$. The code starts with zero fluctuation and draws once before computing $L^0$. In this convention the initial zero is $Z^{-1}$ and $Z^0$ is the first draw. The neural activity at that step is still $\tanh \bar{X}$. Both retention states use the same network, initial state and innovations. Only the sensory matrix changes, from $A^{\mathrm{L}}$ to $A(4)$.

Both $L$ and the current $Y$ defined in Eq. (33) serve as dimensionless proxies for a local field potential (LFP). A physical LFP depends on the geometry of the sources of transmembrane current (Mazzoni et al., 2015; Hagen et al., 2018). The population average omits this geometry. All reported spontaneous features in Figure 3 use $Y$.

#### 3.2 Retention states and the direction of change

We compare two stages of weakening with a common baseline. Write $(W^0, A^0)$ for the matrices before conditioning and $(W^{\mathrm{L}}, A^{\mathrm{L}})$ for the learned matrices. Only sensory weights change, so $W^{\mathrm{L}} = W^0$. The symbols $\mathcal{R}$, $\mathcal{F}_t$ and $\mathcal{N}$ denote the learned state, the state after weakening by time $t$ and the neutral state, respectively. In the code these states are called remembered, forgotten and neutral. In this notation,

$$\mathcal{R} : (W, A) = (W^{\mathrm{L}}, A^{\mathrm{L}}), \tag{16}$$

$$\mathcal{F}_t : (W, A) = \left( W^0 + e^{-t}(W^{\mathrm{L}} - W^0), A^0 + e^{-t}(A^{\mathrm{L}} - A^0) \right), \tag{17}$$

$$\mathcal{N} : (W, A) = (W^0, A^0). \tag{18}$$

For the learned weights in Figure 3k–l, $t = 4$ and $e^{-4} = 0.0183156389$ to the precision shown. For a spontaneous feature $Q$ we subtract the initial value from the late value,

$$\Delta Q = Q(\mathcal{F}_4) - Q(\mathcal{R}). \tag{19}$$

Within a network we use the same Gaussian innovations in every condition. A separate random sequence derived from the same seed determines the population events. The event generator receives the fraction of synaptic change remaining, which depends on the prescribed retention state (Section 3.4).

#### 3.3 Delayed currents, short-term plasticity and slow inhibition

In the spontaneous simulations the sensory weights stay fixed at the chosen retention coordinate. Activity is still $r_i = \tanh X_i$, but the current now depends on past activity and synaptic resources. Let $I_i^{\mathrm{syn}}$ denote the total synaptic current and $\eta_i$ the neuronal noise after suppression. We use a forward Euler step of $\Delta t = 1\,\mathrm{ms}$ for

$$\tau_i \dot{X}_i = -X_i + I_i^{\mathrm{syn}} + b_i + \tau_i \eta_i. \tag{20}$$

At time $s$ within a trial, the presynaptic activity delayed by $d_j$ steps is $\widetilde{r}_j(s) = r_j(s - d_j \Delta t)$. Set $\nu_j = k_\nu [\widetilde{r}_j]_+$, with $k_\nu = 20\,\mathrm{Hz}$ and $[x]_+ = \max(x, 0)$. For an excitatory presynaptic unit $j$, the utilization $u_j$ and available resource $q_j$ determine the short-term plasticity multiplier $w_j^{\mathrm{STP}}$ through

$$\dot{u}_j = (U - u_j)/\tau_F + U(1 - u_j)\nu_j, \tag{21}$$

$$\dot{q}_j = (1 - q_j)/\tau_D - u_j q_j \nu_j, \tag{22}$$

$$w_j^{\mathrm{STP}} = (1 - \phi_{\mathrm{STP}}) + \phi_{\mathrm{STP}} \frac{u_j q_j}{U}. \tag{23}$$

Before adjustment for voltage, the excitatory current includes the sensory drive. The inhibitory current depends only on the delayed inhibitory activity. Thus,

$$I_i^E = \sum_{j \in E} W_{ij} w_j^{\mathrm{STP}} \widetilde{r}_j + (AS)_i, \tag{24}$$

$$I_i^I = \sum_{j \in I} W_{ij} \widetilde{r}_j. \tag{25}$$

For an excitatory target $i$, the inhibitory multiplier responds to changes in the positive part of its activity relative to baseline,

$$\dot{y}_i = \frac{1 - y_i + g_H([r_i]_+ - [r_i^0]_+)}{\tau_{H,i}}, \qquad y_i \in [0.5, 2]. \tag{26}$$

Here $r_i^0 = \tanh \bar{X}_i$. Inhibitory targets have $y_i = 1$ throughout. With reversal states $E_E = 4$ and $E_I = -4$, interpolate between a current independent of the driving factors and one proportional to them,

$$F_i^E = (E_E - X_i)/E_E, \qquad F_i^I = (X_i - E_I)/(-E_I), \tag{27}$$

$$I_i^{\text{cur}} = I_i^E + y_i I_i^I, \qquad I_i^{\text{cond}} = I_i^E F_i^E + y_i I_i^I F_i^I, \tag{28}$$

$$I_i^{\text{base}} = (1 - \phi_g) I_i^{\text{cur}} + \phi_g I_i^{\text{cond}}. \tag{29}$$

To initialize the resource variables, set $\nu_i^0 = k_\nu [r_i(0)]_+$ and solve $\dot{u}_i = \dot{q}_i = 0$ at that activity. This gives

$$u_i(0) = \frac{U(1 + \tau_F \nu_i^0)}{1 + \tau_F U \nu_i^0}, \qquad q_i(0) = \frac{1}{1 + \tau_D u_i(0) \nu_i^0}, \qquad y_i(0) = 1.$$

At each step we advance $u$ by Euler, clip to $[U, 1]$ and use the new $u$ to advance $q$, which we clip to $[0, 1]$. We then update $y$, clip to $[0.5, 2]$ and evaluate the currents. The delay history starts at $\tanh \bar{X}$. Delays and adaptation times follow fixed patterns. Numbering units from zero within each population, the delays in samples are

$$d_j^E = \text{round}\left(d_{\text{scale}}(0.25 + 0.75((37j + 11) \bmod 80)/79)\right), \quad d_j^I = \text{round}\left(d_{\text{scale}}(0.10 + 0.40((13j + 7) \bmod 20)/19)\right),$$

where $j = 0, \ldots, 79$ for excitatory units and $j = 0, \ldots, 19$ for inhibitory units. We express $d_{\text{scale}}$ in milliseconds and use $\tau_{H,j} = \bar{\tau}_H(0.70 + 0.60j/79)$ for excitatory targets.

The neuronal noise mixes a fast and a slow OU process with weights $1 - \phi_c$ and $\phi_c$. The two processes start from the same $N(0, 0.02^2)$ draw and use the same Gaussian innovation at each step. For a relaxation time $\tau \in \{4\,\text{ms}, \tau_c\}$, Eq. (4) uses $\rho = \exp(-\Delta t/\tau)$ but keeps $2 \cdot 0.004$ in the denominator of the innovation variance. Thus, for each component the stationary variance is

$$\sum_{j=0}^{\infty} \rho^{2j} \frac{\sigma_U^2 (1 - \rho^2)}{2 \cdot 0.004} = \frac{\sigma_U^2}{2 \cdot 0.004}.$$

This calculation concerns each component separately. The shared innovations make them dependent. The sensory fluctuations in Eq. (14) start at zero before the first draw. We held the following parameters fixed during calibration of the event process and in both later assessments.

| Symbol | Meaning | Value | Symbol | Meaning | Value |
|---|---|---|---|---|---|
| $\phi_g$ | conductance fraction | 0.754860 | $\phi_{\text{STP}}$ | STP fraction | 0.714010 |
| $U$ | baseline utilization | 0.440442 | $\tau_D$ | depression recovery | 703.838 ms |
| $\tau_F$ | facilitation recovery | 283.915 ms | $g_H$ | inhibitory adaptation gain | 0.806683 |
| $\bar{\tau}_H$ | adaptation scale | 964.960 ms | $d_{\text{scale}}$ | delay scale | 10.111 ms |
| $\phi_c$ | colored-noise fraction | 0.794488 | $\tau_c$ | slow-noise scale | 102.132 ms |

#### 3.4 How retention enters the event probability

Each intervention $k$ changes the initial displacement $D^{(k)}$ of the sensory weights. Include zero rows for inhibitory targets, and write $D^{(\text{L})} = D$ for the learned displacement and $D^{(0)} = 0$ for reset. Section 5 defines the six rearrangements. At retention coordinate $t$ set $A_k(t) = A^0 + e^{-t} D^{(k)}$ and $T_k = \|D^{(k)}\|_F$. The recurrent weights stay fixed. The event generator uses the fraction

$$m_k(t) = \begin{cases} 0, & T_k \leq 10^{-15}, \\ \text{clip}_{[0,1]}\left(\|A_k(t) - A^0\|_F / T_k\right), & T_k > 10^{-15}. \end{cases} \tag{30}$$

The denominator is the initial norm for the same intervention. For $T_k > 10^{-15}$ and $t \geq 0$,

$$\frac{\|A_k(t) - A^0\|_F}{T_k} = \frac{\|e^{-t} D^{(k)}\|_F}{\|D^{(k)}\|_F} = e^{-t} \in (0, 1].$$

Thus, in exact arithmetic the clipping leaves $m_k(t) = e^{-t}$ even when the initial norms differ. Matching norms controls the size of the weight change. The equality of the fractions follows from the separate normalization in Eq. (30). For the neutral matrix the numerator vanishes.

Let $b_n$ and $h_n$ be the burst and refractory states after step $n$, with $b_{-1} = h_{-1} = 0$. At the start of step $n$ they decay to $b_n^- = b_{n-1}e^{-\Delta t/\tau_B}$ and $h_n^- = h_{n-1}e^{-\Delta t/\tau_R}$, where $\tau_B = 8\,\mathrm{ms}$. Conditional on the preceding events, the hazard and the probability of an event in this step are

$$\lambda_n = (\lambda_0 + \lambda_M m_k(t))(1 - h_n^-), \qquad p_n = 1 - \exp(-\lambda_n \Delta t). \tag{31}$$

A uniform draw below $p_n$ sets $b_n = h_n = 1$. Otherwise $b_n = b_n^-$ and $h_n = h_n^-$. The search range requires $\lambda_M > 0$. At full availability the selected parameters give hazards of 3.70193 Hz at $t = 0$, 1.87699 Hz at $t = 4$ and 1.84294 Hz after reset. Refractoriness lowers the mean event rates.

Fix $t$ and compare two nonzero displacements from the simulations. If their refractory states agree after step $n - 1$, their values of $h_n^-$ agree. Since both fractions equal $e^{-t}$, Eq. (31) gives the same $p_n$. The same draw then gives the same event indicator and the same $h_n$. Starting with $h_{-1} = 0$ proves equality of all event times across the seven nonzero displacements. Reconstructing the events from this recursion and the seeds reproduced all $30 \times 8 \times 2 \times 6000$ indicators, including both paths after reset. The count includes repeated paths within networks.

For the event draws, initialize an unsigned integer at the spontaneous seed plus hexadecimal `9E3779B97F4A7C15`. At each step multiply it by 6364136223846793005 and add 1442695040888963407 modulo $2^{64}$. Dividing the upper 53 bits of the new integer by $2^{53}$ gives the draw. This linear congruential generator runs separately from the Gaussian innovations. The earlier design names xorshift64, but the simulations used the recursion given here.

#### 3.5 Effects of a burst on the current

An event adds an excitatory current and suppresses fluctuations. The burst current $I_{i,n}^B$ depends on the excitatory driving factor $F_i^E$. The fraction $a_n$ of each fluctuation that remains depends on the refractory state,

$$I_{i,n}^B = g_B b_n p_i^B F_i^E, \qquad a_n = \max(0, 1 - s_R h_n). \tag{32}$$

Numbering units from zero within each population, we use the fixed factors

$$p_{E,j}^B = 0.70 + 0.60((29j + 17) \bmod 80)/79, \qquad p_{I,j}^B = 0.5\bigl(0.70 + 0.60((11j + 5) \bmod 20)/19\bigr).$$

The availability $1 - h_n^-$ determines the event probability before the draw. The multiplier $a_n$ acts after the draw. Here we index $Z^n$ before the draw, with $Z^0 = 0$. Step $n$ advances the fluctuations by Eq. (14) and uses $\max(0, \mu_{\mathrm{bg}} + a_n Z_k^{n+1})$ in channel $k$. This shifts the index on $Z$ by one relative to the reference calculation. Both calculations use the new sensory sample with the old neural state. We then read the delayed activities, advance utilization, resources and inhibition, and compute the total synaptic current and its average over excitatory targets,

$$I_{i,n}^{\mathrm{syn}} = I_{i,n}^{\mathrm{base}} + I_{i,n}^B, \qquad Y_n = N_E^{-1} \sum_{i \in E} I_{i,n}^{\mathrm{syn}}. \tag{33}$$

The average $Y_n$ uses the currents before the neural update and excludes both the bias and the direct neuronal noise. It is dimensionless. We multiply the mixture of fast and slow neuronal noise by $a_n$ for the neural update and draw the shared Gaussian innovation afterward. Event times affect the feature estimates through the current. With $g_B = s_R = 0$ the two event effects vanish, since $I_{i,n}^B = 0$ and $a_n = 1$. The Gaussian draws are unchanged, so this gives the extended dynamics without either event effect.

**Table 1:** Search ranges and selected values for the five parameters of the event process. All previously selected network parameters stayed fixed.

| Symbol | Meaning | Search range | Selected value |
| --- | --- | --- | --- |
| $\lambda_0$ | base event hazard | $[0.2, 2.0]$ Hz | 1.842936599 Hz |
| $\lambda_M$ | gain for the fraction remaining | $[0.8, 3.2]$ Hz | 1.858995019 Hz |
| $g_B$ | burst conductance amplitude | $[0.003, 0.015]$ | 0.005783188 |
| $s_R$ | refractory suppression | $[0, 0.9]$ | 0.837444729 |
| $\tau_R$ | refractory recovery | $[60, 600]$ ms | 301.941894 ms |

### 4 Four features of the spontaneous current

Let $\ell_n$ be the centered signal, $Y_n - \bar{Y}$ for Figure 3 and $L_n - \bar{L}$ for the instantaneous reference. At $f_s = 1000\,\mathrm{Hz}$ the analysis period contains $m = 4500$ samples. F1 and F2 use the same estimate $\widehat{S}(f)$ of the power spectral density. F3 and F4 use the samples directly.

We use SciPy's implementation of Welch's method (Welch, 1967) with periodic Hann windows of length $n_{\mathrm{perseg}} = 2048$, overlap 1024, constant detrending, density scaling and a one-sided Fourier transform. The frequency spacing is $1000/2048 = 0.48828125\,\mathrm{Hz}$. The three complete segments cover $2048 + 2 \cdot 1024 = 4096$ distinct samples.

#### 4.1 Relative gamma power (F1)

F1 is the fraction of power in the 1–120 Hz band that lies between 30 and 80 Hz,

$$G_{\mathrm{rel}} = \frac{\int_{30}^{80} \widehat{S}(f)\,df}{\int_{1}^{120} \widehat{S}(f)\,df}. \tag{34}$$

We include bins on the band boundaries and apply the trapezoidal rule from the first included bin to the last. For a denominator $P$ the code divides by $\max(P, 10^{-15})$. Across the 240 pairs of simulated currents in the intervention analysis the smallest $P$ was about $5.52 \times 10^{-7}$, so the floor had no effect. The numerator includes any aperiodic contribution in the gamma band. Studies of cortical conditioning (Headley and Weinberger, 2013), amygdala gamma activity (Courtin et al., 2014; Headley, Kyriazi, et al., 2021) and spatial memory consolidation (Kanta et al., 2019) concern different tasks and recordings.

#### 4.2 Fitted spectral intercept (F2)

F2 measures the intercept of the fitted log spectrum. At all bins with $2 \le f \le 29\,\mathrm{Hz}$ and positive power we fit the following model by ordinary least squares,

$$\log_{10} \widehat{S}(f) = a \log_{10} f + b_{\mathrm{ap}} + \epsilon_f. \tag{35}$$

We report the fitted $b_{\mathrm{ap}}$. Since $\log_{10} 1 = 0$, the intercept is the fitted log power extrapolated to 1 Hz. Oscillatory peaks remain in the regression. The FOOOF/specparam decomposition models these peaks separately (Donoghue et al., 2020).

#### 4.3 Centered crossing fraction (F3)

F3 counts sign changes after centering. Discard exact zeros from the sign sequence and let $N_\times$ count sign changes between successive remaining entries. The denominator still uses the original sample count. With $T = (m-1)/f_s = 4.499$ s, the rate and proportion satisfy

$$\mathrm{ZCR}_{\mathrm{Hz}} = \frac{N_\times}{T}, \qquad \mathrm{ZCR}_{\mathrm{prop}} = \frac{\mathrm{ZCR}_{\mathrm{Hz}}}{f_s} = \frac{N_\times}{m-1}.$$

The intervention tables report $\Delta\mathrm{ZCR}_{\mathrm{prop}} = \Delta\mathrm{ZCR}_{\mathrm{Hz}}/1000$. The experimental definition counts crossings in the raw signal.

#### 4.4 Transient rate (F4)

F4 counts peaks of either sign. Put $s^2 = m^{-1} \sum_{n=0}^{m-1} \ell_n^2$ over the analysis period. Use $\ell_n/s$ if $s > 0$ and $\ell_n$ otherwise. In the absolute value of this standardized signal, count peaks of height at least three, separated by at least 10 ms. For $N_{\mathrm{peak}}$ such peaks, the transient rate is $\mathrm{TER} = N_{\mathrm{peak}}/T$ in hertz. We use no further band-pass filter or prominence criterion. The experimental detector requires a separation of 20 ms.

### 5 Interventions on the learned sensory weights

Figure 3j–k compares the learned weights with a reset and six rearrangements. We vary how the learned change is distributed across sensory channels and postsynaptic units while matching its Frobenius norm. Throughout this section we omit the inhibitory rows, where all changes are zero. For one network write

$$D = A_{E \leftarrow S}^{\mathrm{L}} - A_{E \leftarrow S}^{0} \in \mathbb{R}^{80 \times 20}, \qquad T = \|D\|_F, \qquad v_+ = DS_+, \qquad v_- = DS_-. \tag{36}$$

The mask $M_{ij} = \mathbf{1}\{A_{ij}^0 > 0\}$ specifies which entries may change. Since each eligible weight lies between 0.5 and 2.2 times its initial value, the entrywise bounds on its displacement are

$$L = -0.5 A_{E \leftarrow S}^{0}, \qquad U = 1.2 A_{E \leftarrow S}^{0}. \tag{37}$$

For random draws $\xi_k$ the intervention $\mathcal{I}_k$ gives a displacement $D^{(k)} = \mathcal{I}_k(D; \xi_k)$. The corresponding sensory matrix at $t = 0$ satisfies

$$A_{E \leftarrow S}^{(k)} = A_{E \leftarrow S}^{0} + D^{(k)}. \tag{38}$$

At $t = 4$ the same intervention gives $A_{E \leftarrow S}^{(k,4)} = A_{E \leftarrow S}^{0} + e^{-4} D^{(k)}$.

#### 5.1 Clipping, norm matching, and permutations

Permuting entries preserves the Frobenius norm exactly. For a random direction we must also enforce the bounds, so we rescale and clip together. For arrays of equal size write

$$\operatorname{clip}(Z; L, U)_{ij} = \min\{\max\{Z_{ij}, L_{ij}\}, U_{ij}\}. \tag{39}$$

Given a direction $Z$ and an attainable target norm $T$, define

$$\mathcal{B}(Z; T, L, U) = \operatorname{clip}(\alpha^\star Z; L, U), \qquad \alpha^\star \geq 0 : \ \|\operatorname{clip}(\alpha^\star Z; L, U)\|_F = T. \tag{40}$$

Since $L_{ij} \leq 0 \leq U_{ij}$, the absolute value of each clipped entry is $\min(\alpha|Z_{ij}|, U_{ij})$ if $Z_{ij} \geq 0$ and $\min(\alpha|Z_{ij}|, -L_{ij})$ otherwise. Both expressions are nondecreasing for $\alpha \geq 0$. Summing their squares shows that the norm in Eq. (40) is nondecreasing as well.

For $T \leq 10^{-14}$ the code returns zero. For a larger target it reports failure if $Z = 0$. Otherwise it doubles an upper limit from one until the norm reaches $T$ or the limit reaches or exceeds $10^{12}$. A remaining shortfall greater than $10^{-8}T$ counts as failure. The code then takes 100 bisection steps between zero and the upper limit and requires relative error at most $10^{-6}$.

For each shuffle we choose an admissible permutation that minimizes a perturbed inner product with the original vector. Thus, admissible permutations need not be equally likely. Let $x = (x_1, \ldots, x_n)$, let $(\ell_b, u_b)$ be the bounds at destination $b$, and let $\epsilon$ be the perturbation matrix. Define

$$\Pi(x; \ell, u, \epsilon) = \arg\min_{\pi \in \mathfrak{S}_n \,:\, \ell_{\pi(a)} \leq x_a \leq u_{\pi(a)} \ \forall a} \sum_{a=1}^{n} \left(x_a x_{\pi(a)} + \epsilon_{a,\pi(a)}\right). \tag{41}$$

The permutation sends the old entry at $a$ to $\pi(a)$. Thus,

$$[\mathcal{P}(x; \ell, u, \epsilon)]_{\pi(a)} = x_a, \qquad \pi = \Pi(x; \ell, u, \epsilon). \tag{42}$$

The code solves the linear assignment problem in Eq. (41), with a tolerance of $10^{-12}$ at each bound. Independent perturbations $\epsilon_{ab} \sim \mathrm{Uniform}[0, 10^{-12})$ make the choice reproducible and can resolve ties or near ties. Empty groups and singletons remain unchanged. If the assignment fails, the code returns the original vector and records the failure.

#### 5.2 The eight interventions

We apply each intervention to the same learned displacement for the probe and spontaneous simulations. Write $\mathcal{E}_i = \{j : M_{ij} = 1\}$ and $\mathcal{E}^j = \{i : M_{ij} = 1\}$ for the eligible entries in row $i$ and column $j$. The active channels are $P_+ = \{j : S_{+,j} > 0\}$ and $P_- = \{j : S_{-,j} > 0\}$.

**Learned and reset.** The reference cases keep or remove the entire learned change.

$$D^{(\mathrm{L})} = \mathcal{I}_{\mathrm{L}}(D) = D, \qquad D^{(0)} = \mathcal{I}_0(D) = 0. \tag{43}$$

**Bounded Gaussian perturbation.** Draw independent $Z_{ij} \sim \mathcal{N}(0, 1)$ for $M_{ij} = 1$ and set $Z_{ij} = 0$ elsewhere. To center each row, subtract its mean over the eligible entries. If $\mathcal{E}_i$ is empty, set the centered row to zero. This case occurred once among 2,400 excitatory rows. For nonempty rows the construction is

$$\widetilde{Z}_{ij} = M_{ij}\Big(Z_{ij} - \frac{1}{|\mathcal{E}_i|} \sum_{q \in \mathcal{E}_i} Z_{iq}\Big), \qquad D^{(\mathrm{iso})} = \mathcal{I}_{\mathrm{iso}}(D; Z) = \mathcal{B}(\widetilde{Z}; T, L, U). \tag{44}$$

The historical label in Table 2 refers to the Gaussian draws. Centering constrains the direction, and asymmetric clipping can change the row sums. With the convention that the second term is zero for $R \leq 10^{-12}$, the final displacement is generally neither isotropic nor exactly centered by row.

**Row shuffle.** Independently permute the eligible displacements in each row by Eq. (42),

$$D^{(\mathrm{row})}_{i,\mathcal{E}_i} = \mathcal{P}\big(D_{i,\mathcal{E}_i}; L_{i,\mathcal{E}_i}, U_{i,\mathcal{E}_i}, \epsilon_i\big), \qquad D^{(\mathrm{row})}_{ij} = 0 \text{ if } M_{ij} = 0. \tag{45}$$

Each row has the same multiset of displacements as before the shuffle. Its sum, norm and number of altered connections therefore stay fixed.

**Column shuffle.** For each sensory channel we instead permute the eligible entries down its column,

$$D^{(\mathrm{col})}_{\mathcal{E}^j,j} = \mathcal{P}\big(D_{\mathcal{E}^j,j}; L_{\mathcal{E}^j,j}, U_{\mathcal{E}^j,j}, \epsilon^j\big), \qquad D^{(\mathrm{col})}_{ij} = 0 \text{ if } M_{ij} = 0. \tag{46}$$

The multiset, sum and norm are now preserved within each column.

**Preservation of conditioned drive.** To preserve the response to $S_+$, permute active and inactive channels separately within each row. Set $\mathcal{E}_i^+ = \mathcal{E}_i \cap P_+$ and $\mathcal{E}_i^0 = \mathcal{E}_i \setminus P_+$. For $g \in \{+, 0\}$ let

$$D^{(+\mathrm{keep})}_{i,\mathcal{E}_i^g} = \mathcal{P}\big(D_{i,\mathcal{E}_i^g}; L_{i,\mathcal{E}_i^g}, U_{i,\mathcal{E}_i^g}, \epsilon_i^g\big). \tag{47}$$

Since $S_+$ is binary, Eq. (42) gives, for every $i$,

$$(D^{(+\mathrm{keep})} S_+)_i = \sum_{j \in \mathcal{E}_i^+} D^{(+\mathrm{keep})}_{ij} = \sum_{j \in \mathcal{E}_i^+} D_{ij} = (DS_+)_i. \tag{48}$$

**Removal of conditioned drive.** To remove the learned contribution to the drive from $S_+$, draw independent $Z_{ij}^{\perp} \sim \mathcal{N}(0, 1)$ on eligible channels outside $P_+$, put zero elsewhere and set

$$D^{(+\perp)} = \mathcal{I}_{+\perp}(D; Z^{\perp}) = \mathcal{B}(Z^{\perp}; T, L, U). \tag{49}$$

Clipping preserves zero because the bounds contain zero. All columns in $P_+$ therefore vanish and $D^{(+\perp)} S_+ = 0$. The 5% threshold below is a numerical check on this identity.

**Alignment with $S_-$.** We first approximate the learned $S_+$ drive on the comparison channels row by row. We then match the total norm. Write $h_i = (DS_+)_i$ and $\mathcal{E}_i^- = \mathcal{E}_i \cap P_-$. If $\mathcal{E}_i^-$ is empty, set the initial row to zero. Otherwise clip the requested sum to the feasible interval and choose the vector of least norm,

$$\begin{aligned}
\widehat{h}_i &= \mathrm{clip}\big(h_i; \mathbf{1}^\top L_{i,\mathcal{E}_i^-}, \mathbf{1}^\top U_{i,\mathcal{E}_i^-}\big), \\
x_i^\star &= \arg\min_x \big\{ \tfrac{1}{2}\|x\|_2^2 : L_{i,\mathcal{E}_i^-} \le x \le U_{i,\mathcal{E}_i^-},\ \mathbf{1}^\top x = \widehat{h}_i \big\}.
\end{aligned} \tag{50}$$

For a fixed multiplier $\lambda_i$, complete the square on the comparison channels,

$$\tfrac{1}{2}\|x\|_2^2 - \lambda_i \mathbf{1}^\top x = \tfrac{1}{2}\|x - \lambda_i \mathbf{1}\|_2^2 - \tfrac{1}{2}|\mathcal{E}_i^-|\lambda_i^2.$$

The minimizer over the box has coordinates $\mathrm{clip}(\lambda_i; L_{ij}, U_{ij})$. Their sum is continuous and nondecreasing in $\lambda_i$ and ranges from the sum of the lower bounds to the sum of the upper bounds. Choose $\lambda_i$ so that this sum equals $\widehat{h}_i$. On the feasible set of Eq. (50) the linear term now equals $-\lambda_i \widehat{h}_i$, a constant. Hence, the clipped vector also minimizes the squared norm under the sum constraint.

The code uses 100 bisection steps, starting at the smallest lower bound minus $(|\widehat{h}_i| + 1)$ and the largest upper bound plus $(|\widehat{h}_i| + 1)$. It counts a request as feasible before rescaling if $|\widehat{h}_i - h_i| \le 10^{-8}$. Put these row vectors on the eligible $S_-$ channels of a matrix $H$, with all other entries zero. If $\|H\|_F > T$, replace $H$ by $TH/\|H\|_F$. The remaining channels and the remaining norm are

$$\mathcal{N} = \{(i, j) : M_{ij} = 1,\ j \notin P_+ \cup P_-\}, \qquad R = \sqrt{\max(T^2 - \|H\|_F^2, 0)}. \tag{51}$$

For $R > 10^{-12}$ draw independent $Z_{ij}^{\mathrm{N}} \sim \mathcal{N}(0, 1)$ on $\mathcal{N}$ and put zero elsewhere. With the convention that the second term is zero for $R \le 10^{-12}$, the final displacement is

$$D^{(-\mathrm{align})} = \mathcal{I}_{-\mathrm{align}}(D; Z^{\mathrm{N}}) = H + \mathcal{B}(Z^{\mathrm{N}}; R, L - H, U - H). \tag{52}$$

The second term, say $B$, vanishes outside $\mathcal{N}$ since $L - H \le 0 \le U - H$. Thus, $BS_+ = BS_- = 0$ and $\langle H, B \rangle_F = 0$. When the norm constraint is met exactly, $\|H + B\|_F^2 = \|H\|_F^2 + R^2 = T^2$. The achieved $S_-$ drive can differ from $DS_+$ through missing connections, clipping of the requested sum or rescaling of $H$.

**Table 2:** Synaptic interventions and the corresponding labels in the simulation data.

| Code label | Mathematical symbol | Defining equation |
|---|:---:|---|
| `learned` | $D^{(\mathrm{L})}$ | Equation (43) |
| `reset` | $D^{(0)}$ | Equation (43) |
| `isotropic_random` | $D^{(\mathrm{iso})}$ | Equation (44) |
| `row_profile_shuffled` | $D^{(\mathrm{row})}$ | Equation (45) |
| `column_profile_shuffled` | $D^{(\mathrm{col})}$ | Equation (46) |
| `drive_preserving_randomized` | $D^{(+\mathrm{keep})}$ | Equation (47) |
| `conditioned_drive_orthogonal` | $D^{(+\perp)}$ | Equation (49) |
| `unpaired_stimulus_aligned` | $D^{(-\mathrm{align})}$ | Equation (52) |

#### 5.3 Random draws and numerical checks

For network $r = 0, \ldots, 29$ we initialize `numpy.random.default_rng` with $54{,}040{,}000 + r$ and use the draws successively for the row shuffle, column shuffle, preservation and removal of the conditioned drive, and alignment with $S_-$. The Gaussian perturbation uses a separate generator seeded with $54{,}040{,}011 + r$. Its first 19 starting seeds coincide with those of the shared generator for networks 11 through 29. The networks are distinct, but randomizations across interventions need not be independent.

Before computing features, we required each construction to respect the mask and Eq. (37). Each nonreset displacement had to satisfy $|\|D^{(k)}\|_F/T - 1| \leq 0.01$. For the row and column shuffles, the root mean square errors of the corresponding sums and norms had to be at most $10^{-10}$. For the three interventions on the stimulus drives we required

$$\frac{\|D^{(+\mathrm{keep})}S_+ - DS_+\|_2}{\|DS_+\|_2} \leq 10^{-10}, \qquad \frac{\|D^{(+\perp)}S_+\|_2}{\|DS_+\|_2} \leq 0.05, \qquad \cos(D^{(-\mathrm{align})}S_-, DS_+) \geq 0.50.$$

All eight constructions passed in all 30 networks. No entry violated its bound or mask.

On average, 70.83 rows per network had eligible comparison connections, and 46.87 attained the requested sum before rescaling. The mean cosine between the resulting $S_-$ drive and the learned $S_+$ drive was 0.891. The column shuffle conserved the total change on each sensory channel and gave a mean cosine of 0.954 between the shuffled and learned $S_+$ drives. Conservation of column sums therefore allowed some change in the direction of the conditioned drive.

Earlier experiments disabled plasticity, set the calcium drive to zero, removed potentiation, depression or the row penalty separately, or delayed reinforcement to steps 300–349. They used different settings and lie outside the eight comparisons in Figure 3.

### 6 Calibration targets and experimental comparisons

We calibrated the model to changes in the means plotted for two test sessions. We subtract the earlier mean from the later one. In the model the corresponding contrast is the mean at $t = 4$ minus the mean at $t = 0$.

#### 6.1 Targets and tolerances

We read the mean bars in Rui Kong's Script 7 plots against the grid lines (project summary, PDF pp. 5, 7, 9 and 11). Table 3 gives both the readings and the targets adopted in July. The extra digits allow the readings to be checked. They give no estimate of variation among mice. The slides carry the date April 15, 2026 in the footer. The acquisition dates, identities of the mice and analysis code cannot be inferred from the slides.

**Table 3:** Calibration targets and allowable ranges for the mean changes. F1 denotes relative gamma power, F2 the fitted log-spectrum intercept, F3 the zero-crossing fraction and F4 the transient rate.

| Feature | Target | Digitized change | Mean tolerance | Final role |
|---|---:|---:|:---:|---|
| F1 | $-0.0250$ | $-0.026071$ | $[-0.0350, -0.0180]$ | Selection |
| F2 | $0.2500$ | $0.252000$ | $[0.1250, 0.5000]$ | Selection |
| F3 | $-0.0044$ | $-0.004328$ | $[-0.0088, -0.0022]$ | Diagnostic |
| F4 (Hz) | $-1.2000$ | $-1.177966$ | $[-2.4000, -0.6000]$ | Selection |

For F2–F4 the tolerances preserve the sign of the target and range from half to twice its magnitude. For gamma power the earliest criterion called for an absolute change of at least 0.025 from a different reference level (about 0.127). A later analysis used $[-0.030, -0.020]$. The study of observation noise records the final interval $[-0.035, -0.018]$. Neither interval follows from the factor-of-two rule, which would give $[-0.050, -0.0125]$. The records give no derivation of the limits from sampling variation.

The tolerances express modeling choices. For each of F1, F2 and F4 the final rule required the mean to lie in its closed interval and the marginal 95% bootstrap interval to exclude zero in the specified direction. The interval could extend beyond the tolerance, as could individual network values. F3 influenced an earlier ranking of candidates. It played no part in the final selection or confirmation.

#### 6.2 Comparison with the December plots

The December 11 manuscript reports two related comparisons. Figure 3b includes 12 mice with complete recordings through the post-LTP test. It uses four-electrode averages for F1 and a single electrode per session for F2–F4. Figure 3l compares the two test sessions in 13 mice. According to the experimental Methods, this comparison uses four-electrode averages. We read the values in Table 4 from the axis ticks.

**Table 4:** Changes in the December plots and the final 30 networks. We subtracted the readings for panel b before rounding. The last two columns give changes in panel l and in the simulations.

| Feature | 3b, 24 h | 3b, 8 d | 3b change | 3l mice | Model change |
|---|---:|---:|---:|---:|---:|
| F1 | 0.13051 | 0.10273 | −0.02777 | −0.02614 | −0.03037 |
| F2 | −2.49452 | −2.21000 | 0.28452 | 0.25375 | 0.17566 |
| F3 | 0.02680 | 0.02070 | −0.00610 | −0.00442 | −0.01583 |
| F4 (Hz) | 5.41256 | 4.12552 | −1.28704 | −1.18333 | −0.85945 |

All four targets are close to the changes in panel l and agree in sign with those in panel b. The plots alone cannot establish whether the analyses used the same mice or estimators. For F2 the adjusted comparison in panel b gave $p = 0.0806$. The test sessions included stimulus trains and behavior, whereas we simulated spontaneous currents. Panel c concerns separate pre-recall recordings. We made no adjustments to the model on the basis of the December figure.

### 7 Selection of the model parameters

Results from earlier networks guided the choice of a plasticity rule, the revision of the network and the extension of the spontaneous dynamics. Table 5 records when each choice was made and which networks were simulated afterward. For some searches only plans or summary reports survive, so we cannot reconstruct the full ranking of candidates.

**Table 5:** Changes to the model and results on successive samples of simulated networks in July 2026.

| Stage | Choice and evidence |
|---|---|
| Conditioning | A comparison on five networks favored plasticity at sensory synapses onto excitatory units. We increased the number of cycles from four to six, reinforcement from 0.5 to 0.6, the upper weight factor from 2 to 2.2 and the potentiation coefficient from 1.2 to 1.5. We lowered the potentiation threshold from 0.55 to 0.52. |
| Gamma power | We increased the potentiation coefficient to 12 and shortened the sensory correlation time from 20 to 1.5 ms at fixed diffusion intensity. The baseline stationary SD fell from 0.03 to 0.00821584. In 30 further networks the mean changes were −0.02854 for F1, 0.04663 for F2, −0.02218 for F3 and −0.30377 Hz for F4. |
| Alternative signals | Mixtures of sensory time scales failed the joint criterion for the narrower F1 range and two secondary targets. With observation noise, a match on two features failed to persist in 30 further networks. |
| Network and background | We varied ten parameters. Initial checks excluded 35 of 1,664 scheduled runs, and baseline checks excluded 74 of 1,692 in a larger search. Early matches failed to persist. A later ranking used F3 as well as F2 and F4. Among candidates meeting the gamma, sign and other conditions, it maximized $\min_{j=2,3,4} \lvert c_j/t_j \rvert$, where $c_j$ and $t_j$ are the mean change and target for feature $j$. |
| Spontaneous activity | The next design specified 1,089 initial settings for ten parameters governing conductance, short-term plasticity, inhibitory adaptation, delays and colored noise. The event study used an interior point chosen in this search. Only part of the search record survives. |
| Population events | We varied five parameters. In the first evaluation of 329 settings the check on time at the bounds counted resting and reset states. We revised the check and kept the bounds. For the rerun we replaced seeds in the 51-million series with bases of 52.1, 52.2 and 52.3 million. Excluding the comparator without events, 40/328, 55/258 and 65/128 settings met the three feature criteria on 6, 10 and 12 networks, respectively. |
| First local check | All 43 points passed the local tests. The center lay too close to the boundary of the search region. Its scaled distance was 0.047284, below 0.05. We did not run the confirmation planned for seed base 52.4 million. |
| Second center | We ranked nine eligible earlier successes by decreasing distance from the boundary, breaking ties by increasing primary error and then by name. The new center had distance 0.069506. In a new local assessment, 29/43 points passed, so we proceeded to confirmation on 30 further networks. |
| Final assessment | We used the same settings in another 30 networks for the calcium example, response probes, interventions and spontaneous activity. All 30 simulations ran to completion. |
| Common dynamics | A separate study used the extended neural update in every phase. The mean gain of 0.019687 fell below 0.025. No local point met all criteria, so the study stopped before confirmation. Figure 3 uses the two phase-specific updates. |

The later samples measure variation among networks conditional on the earlier choices. The procedure was adaptive and leaves open whether other parameter values fit equally well. Prediction in independent animals would require separate evidence.

#### 7.1 Local variation around the selected point

We varied only the five event parameters in Table 16. For a search range $[L_j, U_j]$, write $z_j = (\theta_j - L_j)/(U_j - L_j)$. In addition to passing the feature and numerical checks, the center had to satisfy $\min_j \min(z_j, 1 - z_j) > 0.05$. The first center violated this condition even though all 43 points passed the other tests.

In the order and units of the table, the step sizes were $(0.08, 0.12, 0.0005, 0.04, 25)$. We tested the center, one full step in either direction along each axis and every choice of signs for simultaneous half-steps. This gives $1 + 2 \cdot 5 + 2^5 = 43$ points, of which at least $\lceil 0.60 \cdot 43 \rceil = 26$ had to pass. We used the same 12 networks at every point. The mean gain had to reach 0.025 and the gain in each network had to be positive and decrease strictly along the sampled path.

The mean F1 change was −0.034689 at the second center and below −0.035 at all 14 points that failed. The 43 points share random draws, so the count 29/43 has no binomial sampling interpretation.

We then omitted each network in turn and recomputed only the three feature means. Across the 12 omissions, 19 to 41 settings met all three tolerances. Five omissions put the count below 26 and the center outside the F1 range. At the selected point all three means stayed within range after each omission in both subsequent samples of 30 networks.

### 8 Assessment at fixed parameter values

We used the same parameter values and the same tolerances for F1, F2 and F4 in two new samples of 30 networks. The first comparison measured how population events affected the features. The second examined the interventions in Figure 3. The other criteria differed between samples.

**First confirmation.** The 12 networks in the local assessment had seeds starting at 53,100,000. For confirmation we drew 30 networks starting at 53,200,000. Each primary mean had to lie within its tolerance, its 95% interval had to exclude zero in the specified direction and every mean obtained by omitting one network had to have that sign. We required a mean gain of at least 0.025, a positive gain in at least 29 networks and a strictly decreasing gain along the sampled path in at least 29. All 30 networks satisfied both individual conditions.

We required baseline residuals at most $10^{-6}$ and all sensory weights within bounds. The short-term plasticity multiplier had to lie in $[0, 4)$, utilization in $[U - 10^{-12}, 1]$ for baseline utilization $U$, and resources, availability and burst state in $[0, 1]$. The inhibitory multiplier had to stay in $[0.5, 2]$. Among all excitatory units and time steps, the fraction of values at either bound had to be below 0.01. Driving factors had to lie in $(0, 2.5)$. The absolute error in the fraction of synaptic change remaining could be at most $10^{-12}$.

The mean initial event rate had to reach 0.2 Hz and exceed the late rate by at least 0.4 Hz. The observed rate was 1.971 Hz and the decrease was 0.771 Hz. In each network we computed the fraction of initial events with a peak within 30 ms. The average fraction was 0.761, above the required 0.50. A peak could precede an event, and several peaks could match the same event.

**Final assessment of Figure 3h–l.** Network seeds for the final 30 networks started at 54,000,000. We again required at least 29 positive gains and at least 29 strictly decreasing paths, together with the three mean tolerances and directional intervals. The mean gain also had to decrease at each successive coordinate. This assessment omitted the event minima and the checks on the signs after omitting one network.

For the learned weights, the column shuffle and the rearrangement preserving the conditioned drive, mean gain had to be at least 0.025. For the row shuffle, removal of the conditioned drive and alignment with the comparison stimulus, it had to be nonpositive. We allowed absolute mean gains up to 0.005 after reset and 0.010 for the bounded Gaussian perturbation. The paired intervals for learned gain minus reset gain and learned gain minus Gaussian gain both had to lie above zero.

At least 90% of the constructions for each intervention had to succeed. After choosing the parameters, we required at least four of the six rearrangements, including alignment with $S_-$, to preserve at least half the mean F1 change under the learned weights. The corresponding F2 ratios played no part in acceptance.

**Numerical criteria.** In the final assessment we required baseline residuals at most $10^{-6}$, absolute states below 5 and a fraction below 0.10 of saturated values ($|\tanh X| > 0.95$). Signals had to be finite with SD above $10^{-8}$. The absolute burst current and suppression had to remain below 0.04 and 0.95, respectively. Generated events had to occur at less than 6 Hz and detected peaks at less than 8 Hz.

For the learned weights and the neutral reference we compared the simulated currents with two alternatives. One used instantaneous currents and the other used the extended dynamics without burst current or suppression. For each comparison we required a ratio of signal SDs in $[0.25, 4]$ and a centered correlation of at least 0.25.

All $30 \cdot 8 = 240$ combinations of network and intervention passed. The largest absolute states during conditioning and spontaneous activity were 2.8461 and 0.8389, respectively, and the largest saturation fractions were 0.0183 and zero. The highest event and peak rates were 2.8895 Hz and 4.4454 Hz. These checks concern the chosen time step. They leave open how often weights reach their bounds and whether the solutions converge as the time step decreases.

### 9 Network-level inference

Each observation comprises one network, its two stimuli, the random innovations and the results of all eight interventions. For network $r = 0, \ldots, 29$ we added $r$ to the seed bases 54,000,000 for the network, 54,010,000 for conditioning, 54,020,000 for probes and 54,030,000 for spontaneous activity. We drew 30 networks independently and replaced none. Section 5 describes the separate seeds for the interventions and the overlap between them.

For each of 10,000 bootstrap samples we drew 30 network indices with replacement. Using each index for the whole path and for both terms of a comparison preserves the pairing. For a ratio we divided the two means computed on that sample. We estimated marginal 95% intervals from the 2.5th and 97.5th percentiles by linear interpolation. These intervals describe variation among networks at the selected parameters. They omit uncertainty in the choice of model, the readings from the plots and the sampling of mice.

We used NumPy's default generator with seed $B = 54{,}050{,}000$ for the retention curve and the descriptive intervals for ratios. For Table 11 we used seed $B + 100j + k$. Index $j$ follows the table order for interventions. Index $k$ runs over initial gain, late gain and F1 through F4. Both indices start at zero. The table omits late gain.

For paired differences between the learned weights and the controls we used $B + 2000 + 10j + k$, with $j = 0$ for reset. Here $k = 0$ denotes gain and $k = 1$ the separately archived gamma difference. That file takes the initial value minus the late value. The sign cancels in the ratio of the two means. Section 10.6 gives the seeds used for the separate decision calculation.

### 10 Network results for Figure 3g–l

Panel g distinguishes the response probes from the measurements of spontaneous activity. We compare the two by varying the sensory matrix in a given network. The drive to each stimulus determines the corresponding probe response. In the spontaneous simulations the event probability also depends on the fraction of synaptic change remaining (Section 3.4).

#### 10.1 Calcium and weight changes in the example network (h)

Panel h uses network 0, chosen in advance, with network seed 54,000,000 and conditioning seed 54,010,000. For stimulus $q \in \{+, -\}$ let $P_q$ be the set of its five active channels. At index $n = 0, \ldots, 349$ the curve averages the calcium proxy over cycles, excitatory units and active channels,

$$\widehat{C}_q(n) = \frac{1}{6 \cdot 80 \cdot 5} \sum_{p=1}^{6} \sum_{i \in E} \sum_{j \in P_q} C_{ij}^{(p,q)}(n+1).$$

Here $C_{ij}^{(p,q)}(n+1)$ is the value just after step $n$ in cycle $p$. This average includes pairs without a sensory connection. The conditioned curve peaks at 0.72217 at index 205 and the comparison curve at 0.18106 at index 202. Their means over steps 150–199 are 0.51745 and 0.15747. The sums $0.001 \sum_{n=0}^{349} \widehat{C}_q(n)$ are 0.09427 and 0.02724 in proxy units times seconds.

The weight distributions include only existing connections. For the 137 eligible synapses on $S_+$ channels the mean change was 0.03128 and the median 0.02985. The group marked Ctrl comprises the other 402 eligible synapses, including those on $S_-$ channels and those on channels inactive for both stimuli. Its mean change was $-0.00748$ and its median $-0.00705$. The norm $\|D\|_F$ was 0.44537. To graphical precision the whiskers coincide with the observed extrema.

#### 10.2 Response along the prescribed path (i)

The rule for passive weakening fixes the fraction $e^{-t}$ of the initial weight change. Since the response depends nonlinearly on the weights, the gain need not decay at this rate. Each line in panel i joins five observations of $M(A(t))$ from Eq. (12). Table 6 compares the relative decline in the mean gain with the prescribed decline in the displacement.

**Table 6:** Response gain in 30 networks. The ratio is the mean gain at $t$ divided by the initial mean gain. Every observed gain was positive.

| $t$ | Mean | 95% interval | SD | Median | Ratio | $e^{-t}$ |
| ---: | ---: | ---: | ---: | ---: | ---: | ---: |
| 0.0 | 0.060392 | [0.056101, 0.064237] | 0.011687 | 0.062529 | 1.0000 | 1.0000 |
| 0.5 | 0.038668 | [0.035925, 0.041113] | 0.007437 | 0.039662 | 0.6403 | 0.6065 |
| 1.0 | 0.024288 | [0.022578, 0.025814] | 0.004666 | 0.024986 | 0.4022 | 0.3679 |
| 2.0 | 0.009259 | [0.008603, 0.009841] | 0.001780 | 0.009535 | 0.1533 | 0.1353 |
| 4.0 | 0.001276 | [0.001186, 0.001356] | 0.000246 | 0.001313 | 0.0211 | 0.0183 |

In all 30 networks the gain decreased at each successive coordinate. At $t = 4$ the ratio of the means was $0.001276/0.060392 \approx 2.11\%$, compared with $e^{-4} \approx 1.83\%$ for the synaptic displacement. These observations at five points establish neither erasure nor monotonicity between observations.

#### 10.3 Contributions of the two stimuli to the gain (j)

A small gain can result from large changes of similar size in the two responses. For the initial matrix under intervention $k$, write $\delta_{\pm} = R(S_{\pm}; A^{(k)}) - R(S_{\pm}; A^0)$. Subtracting the preconditioning difference in Eq. (12) gives $M(A^{(k)}) = \delta_+ - \delta_-$. Table 7 gives both terms and Table 8 compares the resulting gains. In panel j, Isotropic denotes the bounded Gaussian perturbation, $S_+$ ortho removes the learned contribution to the $S_+$ drive and $S_-$ align approximates that drive on the comparison channels as in Section 5.

**Table 7:** Mean changes in probe response and gain. The last two columns count networks with positive gain and synapses at a weight bound among the 16,752 eligible connections.

| Intervention | $\delta_+$ | $\delta_-$ | Gain | Positive | At bounds |
| --- | ---: | ---: | ---: | ---: | ---: |
| Learned | 0.055006 | −0.005386 | 0.060392 | 30/30 | 1253 |
| Reset | 0.000000 | 0.000000 | 0.000000 | 0/30 | 0 |
| Bounded Gaussian | 0.008224 | 0.008598 | −0.000374 | 14/30 | 6981 |
| Row shuffle | −0.005056 | 0.010309 | −0.015365 | 0/30 | 593 |
| Column shuffle | 0.055453 | −0.000648 | 0.056101 | 30/30 | 138 |
| $S_+$ drive preserved | 0.055006 | −0.012117 | 0.067123 | 30/30 | 1032 |
| $S_+$ drive removed | 0.000000 | 0.011544 | −0.011544 | 0/30 | 6785 |
| $S_-$ aligned | 0.000000 | 0.040855 | −0.040855 | 0/30 | 5231 |

For the bounded Gaussian perturbation both mean responses increased. Their difference was $0.008224 - 0.008598 = -0.000374$. When the rearrangement preserves the conditioned drive, Eq. (48) gives $A^{(+\text{keep})}S_+ = A^{\mathrm{L}}S_+$. The probe recursion then gives the same $S_+$ trajectory as with the learned weights. The largest observed absolute difference was $2.22 \times 10^{-16}$. The mean gain therefore increases by the decrease in the comparison response, $(-0.005386) - (-0.012117) = 0.006731$.

Removing the learned drive to $S_+$ or aligning the change with $S_-$ gives $A^{(k)}S_+ = A^0S_+$. For both interventions $\delta_+ = 0$, so the increase in response to $S_-$ gives a negative gain $M = -\delta_-$.

**Table 8:** Differences in initial gain within networks. We subtracted the gain under each comparison from the gain under the learned weights.

| Comparison | Learned minus comparison | 95% interval |
| --- | ---: | ---: |
| Reset | 0.06039 | [0.05611, 0.06425] |
| Bounded Gaussian | 0.06077 | [0.05560, 0.06547] |
| Row shuffle | 0.07576 | [0.07053, 0.08068] |
| Column shuffle | 0.00429 | [0.00249, 0.00644] |
| $S_+$ drive preserved | −0.00673 | [−0.00954, −0.00429] |
| $S_+$ drive removed | 0.07194 | [0.06745, 0.07605] |
| $S_-$ aligned | 0.10125 | [0.09604, 0.10594] |

We counted a final displacement $x$ at a bound $b$ if $|x - b| \leq 10^{-10} + 10^{-5}|b|$. Excluding 31,248 absent entries per condition gives $1253/16752 \approx 7.48\%$ for the learned changes and $6981/16752 \approx 41.67\%$ for the bounded Gaussian changes. These counts concern the final matrices. They do not measure how often clipping occurred. Since the interventions vary both the pattern of changes and the frequency of contacts with the bounds, the comparisons cannot identify a unique necessary synaptic pattern.

#### 10.4 Spectral changes after rearranging the weights (k)

Panel k compares the mean change in a feature $Q$ after intervention $k$ with the mean change under the learned weights. With the sign convention in Eq. (19), the ratio is

$$\rho_{k,Q} = \frac{\sum_{r=0}^{29} \Delta Q_{r,k}}{\sum_{r=0}^{29} \Delta Q_{r,\mathrm{L}}},$$

where $r$ indexes networks. The learned means were $-0.030369$ for F1 and $+0.175664$ for F2. Across bootstrap samples neither denominator changed sign. Their smallest absolute values as means were 0.021742 and 0.089201, respectively. Three individual F2 changes had the opposite sign from the mean. Averaging the 30 individual ratios would give a different statistic.

**Table 9:** Ratios of mean changes in Figure 3k and descriptive intervals from paired resampling. A ratio above one indicates a larger change in the learned direction.

| Intervention | F1 | 95% interval | F2 | 95% interval |
|---|---|---|---|---|
| Learned | 1.000 | [1.000, 1.000] | 1.000 | [1.000, 1.000] |
| Reset | 0.000 | [0.000, 0.000] | 0.000 | [0.000, 0.000] |
| Bounded Gaussian | 0.880 | [0.827, 0.927] | 1.033 | [0.967, 1.114] |
| Row shuffle | 0.819 | [0.757, 0.875] | 1.002 | [0.930, 1.085] |
| Column shuffle | 1.001 | [0.995, 1.008] | 1.003 | [0.996, 1.010] |
| $S_+$ drive preserved | 0.985 | [0.972, 0.997] | 0.992 | [0.975, 1.007] |
| $S_+$ drive removed | 0.887 | [0.835, 0.935] | 1.051 | [0.976, 1.144] |
| $S_-$ aligned | 1.200 | [1.134, 1.275] | 1.171 | [1.097, 1.271] |

Among the six rearrangements, the F1 ratios ranged from 0.819 to 1.200 and the F2 ratios from 0.992 to 1.171. Four rearrangements gave mean gains near or below zero. The row shuffle reduced the F1 contrast, whereas alignment with $S_-$ increased both contrasts. The intervals in Table 9 are pointwise. They do not test equivalence.

**Sensitivity to the gamma criterion.** Acceptance required $\rho_{k,\mathrm{F1}} \geq 1/2$ for at least four rearrangements, including alignment with $S_-$ (Section 8). In a post hoc analysis we repeated the six rearrangements at the 43 settings around the second center (Section 7.1). We used the 30 Figure 3 networks and 30 additional networks. For the latter we increased all seed bases by 100,000,000, including the bootstrap seed. Within each sample all settings shared the same networks and random draws.

All 43 settings met the other acceptance criteria on the Figure 3 networks, as did 42 in the second sample. The remaining setting gave a mean F1 change of $-0.035275$ under the learned weights, below the lower limit of $-0.035$. In both samples all six rearrangements met the gamma threshold at every setting (Table 10). The smallest ratios were 0.800 and 0.811, respectively. Thus, omitting this criterion would have left the same settings eligible on this grid. The earlier count of 29 out of 43 concerned the learned weights in 12 networks, before we tested the rearrangements.

**Rearrangements without the effects of population events.** To test whether the spectral changes persisted without the shared events, we repeated the comparisons on the 30 Figure 3 networks with $g_B = s_R = 0$. This removes the burst current ($I^B_{i,n} = 0$) and the suppression of fluctuations ($a_n = 1$). We kept the synaptic matrices and Gaussian draws fixed. Removing the event generator altogether gave identical currents at every time step. The probes do not use population events, so the gains in Table 7 were unchanged.

**Table 10:** Ratios of mean changes after rearrangement. The first four columns of ratios give ranges over the 43 settings. The last two give the separate control on the Figure 3 networks. In each case the denominator is the mean change under the learned weights with the same event parameters.

| | Figure 3 networks | | Additional networks | | Event effects off | |
|---|---|---|---|---|---|---|
| Rearrangement | F1 | F2 | F1 | F2 | F1 | F2 |
| Bounded Gaussian | 0.866–0.893 | 1.017–1.048 | 0.860–0.889 | 1.002–1.036 | 0.718 | 0.799 |
| Row shuffle | 0.800–0.838 | 0.984–1.019 | 0.811–0.847 | 0.968–0.997 | 0.571 | 0.670 |
| Column shuffle | 1.000–1.001 | 1.002–1.003 | 1.003–1.004 | 1.002–1.003 | 0.999 | 1.001 |
| $S_+$ drive preserved | 0.985–0.988 | 0.990–0.994 | 0.988–0.991 | 1.016–1.021 | 0.977 | 0.977 |
| $S_+$ drive removed | 0.875–0.899 | 1.028–1.066 | 0.871–0.897 | 0.981–1.008 | 0.755 | 0.903 |
| $S_-$ aligned | 1.172–1.219 | 1.134–1.192 | 1.146–1.205 | 1.117–1.156 | 1.531 | 1.597 |

With both event effects disabled, all six rearrangements preserved at least half the mean gamma change. Row shuffling gave the smallest ratio, $(-0.01074)/(-0.01881) \approx 0.571$. When we omitted one network at a time, the minimum over all 30 omissions and all six rearrangements was 0.559. The control failed calibration. Under the learned weights, the mean change in F2 was $+0.10110$ and that in F4 was $-0.07409$ Hz. Both fell outside their tolerances (Table 3).

The F1 and F2 ratios differed across rearrangements even though the norm of the synaptic change was fixed. Thus, the spectral changes can persist without population events, but the norm alone cannot account for their size. The control removes both event effects together and leaves open the contribution of shared timing when events are active.

#### 10.5 Feature contrasts and spectral interpretation (l)

The same network draws and innovations underlie each row of Table 11. As in Supplementary Table 1 of the manuscript, we give the initial gain and the change in each feature.

**Table 11:** Means and 95% intervals across 30 networks. Gain refers to the first probe after intervention. We subtract the initial value of each feature from its late value.

| Intervention | Gain | F1 | F2 | F3 | F4 (Hz) |
|---|---|---|---|---|---|
| Learned | $0.0604$<br>$[0.0561, 0.0642]$ | $-0.0304$<br>$[-0.0354, -0.0256]$ | $0.176$<br>$[0.125, 0.228]$ | $-0.0158$<br>$[-0.0192, -0.0123]$ | $-0.859$<br>$[-1.052, -0.667]$ |
| Reset | $0.0000$<br>$[0.0000, 0.0000]$ | $0.0000$<br>$[0.0000, 0.0000]$ | $0.000$<br>$[0.000, 0.000]$ | $0.0000$<br>$[0.0000, 0.0000]$ | $0.000$<br>$[0.000, 0.000]$ |
| Bounded Gaussian | $-0.0004$<br>$[-0.0021, 0.0014]$ | $-0.0267$<br>$[-0.0319, -0.0220]$ | $0.182$<br>$[0.130, 0.234]$ | $-0.0095$<br>$[-0.0129, -0.0062]$ | $-0.815$<br>$[-1.008, -0.622]$ |
| Row shuffle | $-0.0154$<br>$[-0.0177, -0.0131]$ | $-0.0249$<br>$[-0.0298, -0.0203]$ | $0.176$<br>$[0.125, 0.229]$ | $-0.0067$<br>$[-0.0100, -0.0033]$ | $-0.748$<br>$[-0.948, -0.548]$ |
| Column shuffle | $0.0561$<br>$[0.0505, 0.0611]$ | $-0.0304$<br>$[-0.0355, -0.0255]$ | $0.176$<br>$[0.125, 0.228]$ | $-0.0157$<br>$[-0.0190, -0.0123]$ | $-0.845$<br>$[-1.037, -0.652]$ |
| $S_+$ drive preserved | $0.0671$<br>$[0.0644, 0.0698]$ | $-0.0299$<br>$[-0.0352, -0.0251]$ | $0.174$<br>$[0.123, 0.228]$ | $-0.0145$<br>$[-0.0177, -0.0112]$ | $-0.882$<br>$[-1.082, -0.674]$ |
| $S_+$ drive removed | $-0.0115$<br>$[-0.0133, -0.0098]$ | $-0.0269$<br>$[-0.0323, -0.0220]$ | $0.185$<br>$[0.133, 0.237]$ | $-0.0095$<br>$[-0.0130, -0.0058]$ | $-0.815$<br>$[-1.015, -0.608]$ |
| $S_-$ aligned | $-0.0409$<br>$[-0.0424, -0.0393]$ | $-0.0364$<br>$[-0.0420, -0.0312]$ | $0.206$<br>$[0.153, 0.260]$ | $-0.0221$<br>$[-0.0255, -0.0188]$ | $-0.874$<br>$[-1.089, -0.659]$ |

Absolute gamma power fell in all 30 networks with the learned weights. A change in the denominator of Eq. (34) alone cannot explain the decline in relative power. The fitted intercept F2 increased even though mean log power fell in 28 networks. To see why, put $x = \log_{10} f$ and $y = \log_{10} \widehat{S}(f)$ in the fitted bins. The least squares line in Eq. (35) passes through $(\bar{x}, \bar{y})$. Since the frequencies are the same in both states,

$$b_{\mathrm{ap}} = \bar{y} - a\bar{x}, \qquad \Delta b_{\mathrm{ap}} = \Delta\bar{y} - \bar{x}\,\Delta a.$$

The slope became more negative in every network. Averaging the two terms gives $-0.087206 + 0.262870 = 0.175664$. Thus, the increase in the extrapolated intercept at 1 Hz need not indicate an increase in broadband power.

#### 10.6 Intervals for the learned weights

The estimates in Table 12 and Supplementary Table 1 of the manuscript use the same 10,000 bootstrap samples of networks. We give the 2.5th and 97.5th percentiles of the sample means. The last column shows how much the networks vary. Only 13 of 30 F1 changes lie within the tolerance that the mean satisfies.

**Table 12:** Mean changes under the learned weights and approximate changes in mice from Figure 3l. The counts apply the tolerances to individual networks for comparison only.

| Feature | Model mean | 95% interval | Mice | In window |
|---|---:|---:|---:|---:|
| F1 | $-0.03037$ | $[-0.03539, -0.02560]$ | $-0.02614$ | 13/30 |
| F2 | $0.17566$ | $[0.12480, 0.22792]$ | $0.25375$ | 19/30 |
| F3 | $-0.01583$ | $[-0.01922, -0.01231]$ | $-0.00442$ | 5/30 |
| F4 (Hz) | $-0.85945$ | $[-1.05209, -0.66681]$ | $-1.18333$ | 20/30 |

The decision used the same networks with a different set of bootstrap draws. The seeds for F1–F4 were 54,050,002 through 54,050,005 for the table and 54,054,000 through 54,054,003 for the decision. The file `calibration_comparison.csv` gives both calculations.

For F4 the upper limits were $-0.666815$ for the table and $-0.674224$ for the decision. For F2 the lower limits straddled 0.125, since $0.124799 < 0.125 < 0.126293$. The tolerance applies to the mean, 0.17566, and both lower limits exceed zero. Thus, F2 passed under both calculations, as did F1 and F4. For F3 the ratio of the simulated decrease to the decrease read from panel l is $0.01583/0.00442 \approx 3.6$. The other three means meet their tolerances.

A detected peak and a generated event need not coincide. At $t = 0$ under the learned weights, 218 of 276 events had a peak within 30 ms, whereas 234 of 338 peaks had an event within 30 ms. The mean of the 30 network fractions of events with a nearby peak was 0.78279 and the minimum was 0.30. A peak can precede the event under this symmetric rule, so a match need not be a response to the event.

#### 10.7 Effect of the burst current and suppression in the first confirmation sample

The first confirmation used 30 networks with seeds starting at 53,200,000, distinct from the Figure 3 networks in Section 10.4. With the learned weights, we simulated each network once with both event effects and once without them (Table 13). We calculated descriptive intervals from 10,000 paired bootstrap samples using seed 53,290,000.

**Table 13:** Change from $t = 0$ to $t = 4$ in the first confirmation sample. The difference is the change with both event effects minus the change without them.

| Feature | Without | With | Difference | 95% interval |
|---|---:|---:|---:|---:|
| F1 | $-0.02111$ | $-0.02739$ | $-0.00629$ | $[-0.01121, -0.00180]$ |
| F2 | 0.11789 | 0.18178 | 0.06389 | $[0.00673, 0.13001]$ |
| F3 | $-0.01764$ | $-0.01403$ | 0.00361 | $[-0.00030, 0.00726]$ |
| F4 (Hz) | $-0.07409$ | $-0.88168$ | $-0.80759$ | $[-1.05968, -0.54827]$ |

With both effects disabled, the F1 mean already lay within its tolerance. Enabling them moved F2 from 0.11789 to 0.18178, above the lower limit of 0.125. For F4 the difference was $(-0.88168 + 0.07409)\,\text{Hz} = -0.80759\,\text{Hz}$, or $0.80759/0.88168 \approx 92\%$ of the resulting contrast. The comparison varies excitation and suppression together. It cannot separate their contributions or isolate the effect of making the hazard depend on retention.

#### 10.8 Dependence on the signal definition

The experimental and simulated currents were analyzed differently. The December Methods describe 2-s windows and Welch spectra with 0.5-s Hann segments and 50% overlap. For F1 the experimental analysis adds power in the 30–45 and 55–80 Hz bands and divides by power at 1–80 Hz. The model uses 2.048-s segments and divides power at 30–80 Hz by power at 1–120 Hz. Both analyses fit F2 over 2–29 Hz. F3 uses raw recorded samples and centered simulated samples. For F4 the minimum separation between peaks is 20 ms in the recordings and 10 ms in the simulation.

After the final assessment we reanalyzed the simulated currents using the shorter windows. At a sampling rate of 1 kHz we started windows at 0, 1 and 2 s after burn-in. These windows omit the last 0.5 s. We used periodic Hann segments of 500 samples with constant detrending and no padding. We applied the trapezoidal rule separately to each band. For F4 we counted peaks in absolute value strictly above three within-window standard deviations, using the population divisor for the variance. We divided the count by 2 s. Within each network and state we averaged each feature over the three windows before taking differences.

**Table 14:** Mean changes under alternative definitions in the same 30 networks. The second row changes only the F1 bands. The final row also excludes 45–55 Hz from the denominator.

| Analysis | F1 | F2 | F3 | F4 (Hz) |
|---|---:|---:|---:|---:|
| Original | $-0.03037$ | 0.17566 | $-0.01583$ | $-0.85945$ |
| F1 bands only | $-0.02681$ | 0.17566 | $-0.01583$ | $-0.85945$ |
| Short windows, raw F3 | $-0.02891$ | 0.19020 | 0.00000 | $-0.75000$ |
| Short windows, centered F3 | $-0.02891$ | 0.19020 | $-0.01554$ | $-0.75000$ |
| Also omit gap in denominator | $-0.03095$ | 0.19020 | $-0.01554$ | $-0.75000$ |

Even over the full analysis period the uncentered current never crossed zero in either state. Thus, for the raw signal both crossing fractions and their difference were zero. Centering gave a negative F3 contrast. This dependence on the baseline concerns the simulations. Its size in the recordings is unknown.

Under the original definitions, mean F3 fell from 0.1135 to 0.0976 and mean F4 from 2.50 Hz to 1.64 Hz. The levels of both features differ markedly from panel b even where the changes are similar.

The mouse-level data and extraction scripts for the two analyses were unavailable. A common analysis would require the sampling scheme, voltage reference, treatment of missing data, spectral bins, treatment of the mains frequency gap in the denominator, and electrode selection and averaging rules. Table 14 approximates parts of the experimental protocol on simulated currents. These calculations played no part in calibration.

### 11 Classification of simulated sessions (Figure 3m)

We asked how well the spontaneous features discriminate between two prescribed retention states. The prescribed state determines the label before we measure the response gain. Each cohort comprises 26 independent sessions, 13 in each state. For $s = 0, \ldots, 25$, even indices have label $z_s = 0$ and $t = 4$, and odd indices have $z_s = 1$ and $t = 0$.

#### 11.1 Session averages and prediction errors

For each session we averaged the features of nine independently wired and simulated microcircuits in the same state. Write $\bar{Q}$ for the average of a feature with variance $\sigma^2$ in that state. Independence gives $\mathrm{Var}(\bar{Q}) = 9\sigma^2/9^2 = \sigma^2/9$. Thus, the standard deviation drops by a factor of three. Computing a feature of the summed voltage would generally give a different result. We chose nine circuits after exploratory work and before simulating either cohort. The number has no direct anatomical interpretation. Using only the first circuit or the first three circuits in each primary session gave four-feature errors of about 0.450 and 0.306, respectively.

For circuit $j = 0, \ldots, 8$ in session $s$ we added $9s + j$ to the seeds for the network, conditioning, probes and spontaneous activity. The bases in that order were 104, 105, 106 and 107 million for the primary cohort and 108 through 111 million for replication.

For each feature set and cohort we fitted logistic regression 26 times, leaving out one session at a time. We standardized the features using only the means and population standard deviations of the 25 training sessions. Multiplying F3 by 1,000 in the data table multiplies its mean and standard deviation by the same factor, so its standardized values are unchanged. We used LIBLINEAR with an L2 penalty, $C = 1$, a penalized intercept with unit scaling, equal weights and at most 1,000 iterations. We assigned class 1 at predicted probabilities of at least 0.5.

Let $p_s$ be the probability assigned to class 1 when session $s$ is held out. The mean absolute error is $26^{-1} \sum_{s=0}^{25} |p_s - z_s|$. Always predicting 0.5 gives error 0.5. If $Z$ is Bernoulli with parameter $q$, the expected error at a fixed prediction $p \in [0, 1]$ is

$$\mathbb{E}|p - Z| = q(1 - p) + (1 - q)p = q + (1 - 2q)p.$$

The minimum occurs at $p = 0$ for $q < 1/2$ and at $p = 1$ for $q > 1/2$. For $q = 1/2$ every prediction has the same expected loss. This error measures neither predictive variance nor probability calibration.

The planned comparisons added features successively starting with F1. In the primary four-feature analysis with nine circuits per session, replication required mean error below 0.5. Both balanced accuracy and the area under the receiver operating characteristic curve (AUC) had to exceed 0.5. We added the comparison using F2–F4 alone after simulation.

In each of 10,000 bootstrap samples we drew 13 saved errors with replacement from each class. For differences we used the same sessions for both feature sets. For cohorts $i = 0, 1$ (primary and replication) the seeds equal 112,010,000 plus 200 for F1, $7300 + i$ for F2–F4 and 203 for F1–F4. For paired differences the offset is $8300 + i$. These intervals condition on the fitted predictions. They omit variation from refitting to new training samples, and the overlap of the training sets still induces dependence.

**Table 15:** Mean absolute errors of held-out probabilities and percentile intervals. Panel m shows the primary cohort. The last row compares the two errors within each session.

| Features | Primary | 95% interval | Replication | 95% interval |
| --- | ---: | ---: | ---: | ---: |
| F1 | 0.23202 | $[0.16486, 0.30283]$ | 0.20202 | $[0.13910, 0.27240]$ |
| F2–F4 | 0.24553 | $[0.16968, 0.33080]$ | 0.21866 | $[0.13899, 0.30897]$ |
| F1–F4 | 0.19156 | $[0.12058, 0.26916]$ | 0.17673 | $[0.10236, 0.26214]$ |
| F1–F4 minus F1 | $-0.04046$ | $[-0.08301, 0.00957]$ | $-0.02529$ | $[-0.05740, 0.00437]$ |

#### 11.2 Discrimination with one or four features

The four-feature classifier gave the smallest primary mean error in Figure 3m, 0.19156. The pink line lies near 0.177, close to the replication estimate of 0.17673. Table 15 distinguishes the two estimates.

In the primary cohort both F1 alone and the four features together classified 24 of 26 sessions correctly. Their AUCs were 0.976 and 0.964, respectively. In replication the corresponding counts were 25 and 22 and the AUCs were 0.982 and 0.964. Adding F2–F4 reduced mean absolute error by 0.04046 and 0.02529 in the two cohorts. Both paired intervals in Table 15 include zero, so these comparisons leave the incremental benefit uncertain.

To assess discrimination under exchangeable labels, we permuted the labels 10,000 times in each cohort and refitted the four-feature procedure after each permutation. In neither cohort did any permuted AUC reach the observed

163/169. With the plus-one correction the permutation probability in each case is $(0 + 1)/(10{,}000 + 1) = 1/10{,}001$. Refitting allows the scores to change with the labels. This test assesses discrimination by all four features jointly. It cannot establish an improvement over F1.

The simulated sessions are independent and use absolute feature values. In the experiment each mouse contributes two sessions, and the features are changes from that mouse's pretest. The experimental analysis holds out mice when evaluating a Bayesian mixture of experts. The paired ranking statistic in Figure 3e therefore answers a different question from the pooled AUC for simulated sessions. The latter gives no estimate of performance in new animals.

### 12 Interpretation and reproducibility

Response gain decreased at every sampled step as the learned weights returned toward baseline. Four rearrangements reduced the mean gain to near zero or reversed its sign. Substantial changes in relative gamma power and the fitted spectral intercept persisted in all four cases, even with both effects of population events disabled (Section 10.4). Persistence of the gamma change was a condition for accepting the original model. The probes and spontaneous simulations use different dynamics, and the measurements in mice differ from their simulated counterparts. Which synaptic properties the recordings reflect in animals remains open.

The archive includes the original implementation, settings and results. The command `python reproduce.py` regenerates the 30 networks and checks the reported statistics. It also recomputes both probe responses and the auxiliary template score, counts contacts with the bounds on existing connections and refits the classifiers on saved sessions. The option `-full` regenerates all 468 microcircuits. The option `-permutations` repeats the label permutations and refits the classifiers. We used the original parameters and seeds. The corrected diagnostics and the sensitivity analyses followed the original assessment. For the two additional comparisons in Section 10.4, the accompanying code checks the 43 settings with `verify.py` and the event control with `check.py` and `replay.py`.

### A Parameter definitions and sources

Table 16 gives the ranges and selected values for the three successive searches. The remaining choices include conventions from the earlier rate model, numerical settings and definitions of the measurements. The cited studies motivate features of the model. The numerical values are settings for the simulations. None was measured directly in these recordings.

**Table 16:** Search ranges and selected values by stage of calibration. We round the entries here. The accompanying CSV and configuration files give the full values.

| Parameter | Search range | Selected value |
| --- | ---: | ---: |
| *E–I network and background activity* | | |
| Recurrent spectral radius | $[0.8, 1.05]$ | 0.834661458 |
| Inhibitory recurrent gain | $[0.65, 1.45]$ | 1.42481139 |
| Excitatory time constant (s) | $[0.015, 0.03]$ | 0.0264049429 |
| Inhibitory time constant (s) | $[0.006, 0.018]$ | 0.00807380872 |
| Global sensory gain | $[0.7, 1.4]$ | 0.748063984 |
| Relative inhibitory sensory gain | $[0.5, 1.8]$ | 0.83825709 |
| Excitatory bias | $[0.06, 0.2]$ | 0.06786164 |
| Inhibitory bias | $[0.02, 0.14]$ | 0.11782899 |
| Sensory mean before rectification | $[0.015, 0.08]$ | 0.0700105416 |
| Multiplier for the sensory background SD | $[0.6, 1.6]$ | 1.50538439 |
| *Spontaneous dynamics* | | |
| Conductance fraction $\phi_g$ | $[0, 1]$ | 0.754860248 |
| STP fraction $\phi_{\mathrm{STP}}$ | $[0, 1]$ | 0.714010455 |
| Baseline utilization $U$ | $[0.05, 0.5]$ | 0.440442045 |
| Depression recovery $\tau_D$ (ms) | $[50, 800]$ | 703.837476 |
| Facilitation recovery $\tau_F$ (ms) | $[50, 1000]$ | 283.915404 |
| Slow inhibitory gain $g_H$ | $[0, 1.5]$ | 0.806682991 |
| Inhibition time scale $\bar{\tau}_H$ (ms) | $[100, 1200]$ | 964.959746 |
| Delay scale (ms) | $[0, 15]$ | 10.1110695 |
| Slow-noise fraction $\phi_c$ | $[0, 0.9]$ | 0.794488458 |
| Slow-noise time constant (ms) | $[10, 300]$ | 102.131897 |
| *Population events* | | |
| Base event hazard $\lambda_0$ (Hz) | $[0.2, 2]$ | 1.8429366 |
| Gain for the fraction remaining $\lambda_M$ (Hz) | $[0.8, 3.2]$ | 1.85899502 |
| Burst conductance amplitude $g_B$ | $[0.003, 0.015]$ | 0.0057831876 |
| Refractory suppression $s_R$ | $[0, 0.9]$ | 0.837444729 |
| Refractory recovery $\tau_R$ (ms) | $[60, 600]$ | 301.941894 |

Tables 17–19 give the definitions, origins and evidence for the remaining choices. A parameter inherited from the earlier rate model could also have been adjusted in light of the response gain or spectral changes. We use $L$ for the instantaneous comparison and $Y$ for the reported spontaneous features. In the tolerance rows, $\Delta A = D$, $\Delta A_c$ denotes the displacement for the control under consideration and $\Delta A^{\perp} = D^{(+\perp)}$, restricted to excitatory targets as in Section 5.

**Table 17:** Network, stimulation and measurement parameters. Values are rounded. Table 16 gives the additional parameters for spontaneous activity and population events.

| Symbol | Definition | Value | Unit | Phase | Status |
| --- | --- | --- | --- | --- | --- |
| $N_E$ | Number of excitatory units representing principal neurons | 80 | model units | all | Used |
| $N_I$ | Number of inhibitory units representing interneurons | 20 | model units | all | Used |
| $N$ | Total number of units, $N_E + N_I$ | 100 | model units | all | Used |
| $d$ | Number of sensory channels | 20 | channels | baseline, conditioning, probes and spontaneous activity | Used |
| $p_{\mathrm{con}}$ | Probability of a recurrent connection for each ordered pair of distinct units | 0.2 | probability | network construction | Used |
| $\widetilde{W}_{ij}$ | Unscaled recurrent weight $B_{ij}\lvert G_{ij}\rvert s_j q_j$ with sign set by unit $j$ | Bernoulli-Gaussian | dimensionless | network construction | Used |
| $W_{ii}$ | Weight of a recurrent connection from a unit to itself | 0 | dimensionless | network construction | Used |
| $\rho(W)$ | Spectral radius of the rescaled recurrent matrix | 0.8346614576 | dimensionless | network construction | Used |
| $g_I$ | Multiplier for inhibitory columns before rescaling | 1.4248113897 | dimensionless | network construction | Used |
| $r_i$ | Centered activity $\tanh X_i$ | tanh | dimensionless | all | Used |
| $\tau_E$ | Relaxation time of an excitatory unit | 26.4049429 | ms | all | Used |
| $\tau_I$ | Relaxation time of an inhibitory unit | 8.0738087 | ms | all | Used |
| $b_E$ | Constant bias of an excitatory unit | 0.0678616400 | dimensionless current | all | Used |
| $b_I$ | Constant bias of an inhibitory unit | 0.1178289900 | dimensionless current | all | Used |
| $\Delta t$ | Duration of one Euler step | 1.0 | ms | all | Used |
| $T_{\mathrm{base}}$ | Time allowed for the deterministic baseline to settle | 5 (20 if needed) | s | initialization | Used |
| $\tau_U$ | Correlation time of the fast neuronal OU process | 4.0 | ms | conditioning, probes and spontaneous activity | Used |
| $\sigma_U$ | Noise coefficient in the exact neuronal OU update | 0.05 | model units | conditioning, probes and spontaneous activity | Used |
| $\tau_{\mathrm{bg}}$ | Correlation time of the sensory background | 1.5 | ms | spontaneous activity | Used |
| $\sigma_{\mathrm{bg}}$ | Stationary SD of the sensory fluctuations before rectification | 0.0123679949 | stimulus units | spontaneous activity | Used |
| $\mu_{\mathrm{bg}}$ | Mean sensory drive before rectification | 0.0700105416 | stimulus units | spontaneous activity | Used |
| $p_A$ | Probability of a sensory connection | 0.35 | probability | network construction | Used |
| $g_S$ | Multiplier applied to all sensory weights from the earlier model | 0.7480639841 | dimensionless | network construction | Used |
| $g_{SI}$ | Additional multiplier for sensory weights onto inhibitory units | 0.8382570899 | dimensionless | network construction | Used |
| $a_E$ | Scale of the initial lognormal weights onto excitatory units | 0.0336628793 | dimensionless | network construction | Used |
| $a_I$ | Scale of the initial lognormal weights onto inhibitory units | 0.0094060491 | dimensionless | network construction | Used |
| $k_S$ | Number of channels active for each stimulus | 5 | channels | stimulus construction | Used |
| $k_\cap$ | Number of channels common to the supports of $S_+$ and $S_-$ | 0 | channels | stimulus construction | Used |
| $\lVert S_\pm \rVert_2$ | Euclidean norm of either stimulus | $\sqrt{5}$ | stimulus units | stimulus construction | Used |
| $T_{\mathrm{trial}}$ | Duration of a conditioning trial | 350.0 | ms | conditioning | Used |
| $T_{\mathrm{CS}}$ | Duration of stimulus presentation during conditioning | 200.0 | ms | conditioning | Used |
| $t_{\mathrm{US,on}}$ | Onset of reinforcement on $S_+$ trials | 150.0 | ms | conditioning | Used |
| $t_{\mathrm{US,off}}$ | End of reinforcement on $S_+$ trials | 200.0 | ms | conditioning | Used |

*continued on next page*

*Table 17 continued*

| Symbol | Definition | Value | Unit | Phase | Status |
|---|---|---|---|---|---|
| $T_{\text{probe}}$ | Duration of a probe | 550.0 | ms | probe | Used |
| $t_{\text{probe,on}}$ | Stimulus onset in a probe | 150.0 | ms | probe | Used |
| $t_{\text{probe,off}}$ | End of stimulation in a probe | 400.0 | ms | probe | Used |
| $t_{\text{meas,on}}$ | Start of the response measurement in a probe | 200.0 | ms | probe | Used |
| $t_{\text{meas,off}}$ | End of the response measurement in a probe | 400.0 | ms | probe | Used |
| $n_{\text{pair}}$ | Number of cycles with an $S_+$ trial followed by an $S_-$ trial | 6 | cycles | conditioning | Used |
| $I_{\text{US}}$ | Reinforcing current added to excitatory units | 0.6 | dimensionless current | conditioning | Used |
| $\tau_C$ | Decay time of the calcium proxy | 50.0 | ms | conditioning | Used |
| $\tau_{\text{pre}}$ | Decay time of the presynaptic trace | 20.0 | ms | conditioning | Used |
| $A_{\text{NMDA}}$ | Relative weight of the NMDA gate | 0.75 | dimensionless | conditioning | Used |
| $A_{\text{VGCC}}$ | Relative weight of the VGCC gate | 0.25 | dimensionless | conditioning | Used |
| $v_{1/2}^{\text{NMDA}}$ | Depolarization from baseline at half activation of the NMDA gate | 0.25 | state units | conditioning | Used |
| $s_{\text{NMDA}}$ | Width of the NMDA sigmoid | 0.07 | state units | conditioning | Used |
| $v_{1/2}^{\text{VGCC}}$ | Depolarization from baseline at half activation of the VGCC gate | 0.5 | state units | conditioning | Used |
| $s_{\text{VGCC}}$ | Width of the VGCC sigmoid | 0.08 | state units | conditioning | Used |
| $\theta_D$ | Calcium threshold for depression (LTD) | 0.12 | calcium-proxy units | conditioning | Used |
| $\theta_P$ | Calcium threshold for potentiation (LTP) | 0.52 | calcium-proxy units | conditioning | Used |
| $\epsilon_C$ | Width of both calcium threshold transitions | 0.04 | calcium-proxy units | conditioning | Used |
| $\eta_P$ | Rate coefficient for potentiation of sensory synapses | 12.0 | $\text{s}^{-1}$ | conditioning | Used |
| $\eta_D$ | Rate coefficient for depression of sensory synapses | 0.18 | $\text{s}^{-1}$ | conditioning | Used |
| $\eta_H$ | Rate coefficient for the penalty on changes in the row sum | 0.8 | $\text{s}^{-1}$ | conditioning | Used |
| $m_A$ | Lower bound on a sensory weight relative to its initial value | 0.5 | times baseline weight | conditioning | Used |
| $M_A$ | Upper bound on a sensory weight relative to its initial value | 2.2 | times baseline weight | conditioning | Used |
| update step | Time between successive weight updates (five Euler steps) | 5 | ms | conditioning | Used |
| plastic edges | Eligibility for plasticity at a sensory synapse, $i \in E$ and $A_{ij}^0 > 0$ | sensory to excitatory only | class | conditioning | Used |
| recurrent learning | Plasticity of recurrent synapses between excitatory units | off | class | all | Omitted |
| $\lambda_f$ | Rate of passive weakening in $e^{-\lambda_f t}$ | 1.0 | per normalized retention unit | retention | Used |
| $\mathcal{T}_f$ | Dimensionless retention coordinates | [0.0, 0.5, 1.0, 2.0, 4.0] | normalized units | retention, probes and spontaneous activity | Used |
| $T_{\text{spont}}$ | Duration of a spontaneous simulation | 6.0 | s | spontaneous activity | Used |
| $T_{\text{burn}}$ | Time discarded before estimating the features | 1.5 | s | spontaneous activity | Used |
| $L_n$ | Mean current with instantaneous interactions, Eq. (15) | computed | dimensionless | comparator | Reference |

*continued on next page*

*Table 17 continued*

| **Symbol** | **Definition** | **Value** | **Unit** | **Phase** | **Status** |
|---|---|---|---|---|---|
| $Y_n$ | Mean current with population events, Eq. (33) | computed | dimensionless | spontaneous activity and classification | Reported |
| $f_s$ | Sampling frequency $1/\Delta t$ | 1000 | Hz | spontaneous activity | Used |
| $n_{\text{seg}}$ | Segment length in Welch's method ($n_{\text{seg}} = n_{\text{perseg}}$) | 2048 | samples | measurement | Used |
| Welch overlap | Overlap between successive segments, $n_{\text{seg}}/2$ | 50 | percent | measurement | Used |
| $B_\gamma$ | Integration band in the numerator of F1 | [30.0, 80.0] | Hz | measurement | Used |
| $B_{\text{tot}}$ | Integration band in the denominator of F1 | [1.0, 120.0] | Hz | measurement | Used |
| $B_{\text{ap}}$ | Frequency range of the log–log regression for F2 | [2.0, 29.0] | Hz | measurement | Used |
| $h_{\text{TER}}$ | Threshold for the absolute standardized peak height in F4 | 3.0 | signal SD | measurement | Used |
| $d_{\text{TER}}$ | Minimum separation between peaks in F4 | 10.0 | ms | measurement | Used |
| $B_{\text{boot}}$ | Number of bootstrap samples in the final analysis of 30 networks | 10000 | resamples | inference | Used |
| norm tolerance | Relative error in norm, $\lvert\lVert\Delta A_c\rVert_F/\lVert\Delta A\rVert_F - 1\rvert \leq 0.01$ | 1 | percent | interventions | Used |
| drive removal | Remaining conditioned drive, $\lVert\Delta A^{\perp} S_+\rVert/\lVert\Delta A S_+\rVert \leq 0.05$ | 5 | percent | interventions | Used |
| profile tolerance | Maximum root mean square error in the row or column sums and norms | 1e-10 | model units | interventions | Used |
| final networks | Number of independent network and stimulus draws, $R = 30$ | 30 | replicates | confirmation | Used |
| gamma study | Number of networks in the earlier gamma study, $R_{\text{dev}} = 8$ | 8 | replicates | development | Earlier |

**Table 18:** Origins of the model and measurement choices. Several columns can apply to the same row. *Direct* denotes measurement in this amygdala experiment. No active numerical parameter met that condition. *Gamma* marks choices made during calibration to gamma power or later electrophysiological comparisons.

| Symbol | Inherited | Direct | Amygdala | General | Scale | Numerical | Selection | Gamma | Assay | Status |
|---|---|---|---|---|---|---|---|---|---|---|
| $N_E$ | Yes | No | Qualitative | Yes | No | Yes | No | No | No | Used |
| $N_I$ | Yes | No | Qualitative | Yes | No | Yes | No | No | No | Used |
| $N$ | Yes | No | No | No | Yes | Yes | No | No | No | Used |
| $d$ | Revised | No | No | No | Yes | Yes | Yes | No | Yes | Used |
| $p_{\mathrm{con}}$ | Yes | No | No | Convention | No | Yes | Yes | No | No | Used |
| $\widetilde{W}_{ij}$ | Yes | No | No | Yes | Yes | Yes | No | No | No | Used |
| $W_{ii}$ | Yes | No | No | No | Yes | Yes | No | No | No | Used |
| $\rho(W)$ | Yes | No | No | General theory | Yes | Yes | Yes | Yes | No | Used |
| $g_I$ | Revised | No | No | E–I structure | Yes | Yes | Yes | Yes | No | Used |
| $r_i$ | Yes | No | No | Yes | Yes | Yes | No | No | No | Used |
| $\tau_E$ | Yes | No | Broad scale | Yes | No | Yes | Yes | Yes | No | Used |
| $\tau_I$ | Yes | No | Broad ordering | Yes | No | Yes | Yes | Yes | No | Used |
| $b_E$ | Yes | No | No | No | Yes | Yes | Yes | Yes | No | Used |
| $b_I$ | Yes | No | No | No | Yes | Yes | Yes | Yes | No | Used |
| $\Delta t$ | Yes | No | No | General numerical practice | Yes | Yes | No | No | No | Used |
| $T_{\mathrm{base}}$ | Revised | No | No | No | No | Yes | Yes | No | Yes | Used |
| $\tau_U$ | Yes | No | No | General scale | No | Yes | Yes | No | No | Used |
| $\sigma_U$ | Yes | No | No | No | No | Yes | Yes | No | No | Used |
| $\tau_{\mathrm{bg}}$ | Revised | No | No | No | No | Yes | Yes | Yes | Yes | Used |
| $\sigma_{\mathrm{bg}}$ | Revised | No | No | No | No | Yes | Yes | Yes | Yes | Used |
| $\mu_{\mathrm{bg}}$ | Revised | No | No | No | No | Yes | Yes | Yes | Yes | Used |
| $p_A$ | New | No | No | No | No | Yes | Yes | No | No | Used |
| $g_S$ | Revised | No | No | No | Yes | Yes | Yes | Yes | No | Used |
| $g_{SI}$ | Revised | No | No | E–I structure | Yes | Yes | Yes | Yes | No | Used |
| $a_E$ | New | No | No | No | Yes | Yes | Yes | Yes | No | Used |
| $a_I$ | New | No | No | No | Yes | Yes | Yes | Yes | No | Used |
| $k_S$ | New | No | No | No | No | Yes | Yes | No | Yes | Used |
| $k_\cap$ | New | No | No | No | No | Yes | Yes | No | Yes | Used |
| $\Vert S_\pm \Vert_2$ | New | No | No | No | Yes | Yes | No | No | Yes | Used |
| $T_{\mathrm{trial}}$ | New | No | No | No | No | Yes | Yes | No | Yes | Used |
| $T_{\mathrm{CS}}$ | New | No | No | No | No | Yes | Yes | No | Yes | Used |
| $t_{\mathrm{US,on}}$ | New | No | No | No | No | Yes | Yes | No | Yes | Used |
| $t_{\mathrm{US,off}}$ | New | No | No | No | No | Yes | Yes | No | Yes | Used |
| $T_{\mathrm{probe}}$ | New | No | No | No | No | Yes | Yes | No | Yes | Used |
| $t_{\mathrm{probe,on}}$ | New | No | No | No | No | Yes | Yes | No | Yes | Used |
| $t_{\mathrm{probe,off}}$ | New | No | No | No | No | Yes | Yes | No | Yes | Used |
| $t_{\mathrm{meas,on}}$ | New | No | No | No | No | Yes | Yes | No | Yes | Used |
| $t_{\mathrm{meas,off}}$ | New | No | No | No | No | Yes | Yes | No | Yes | Used |
| $n_{\mathrm{pair}}$ | Revised | No | No | No | No | Yes | Yes | No | Yes | Used |
| $I_{\mathrm{US}}$ | New | No | No | No | Yes | Yes | Yes | No | Yes | Used |
| $\tau_C$ | New | No | Mechanism only | Yes | No | Yes | Yes | No | No | Used |
| $\tau_{\mathrm{pre}}$ | New | No | Mechanism only | Yes | No | Yes | Yes | No | No | Used |

*continued on next page*

*Table 18 continued*

| Symbol | Inherited | Direct | Amygdala | General | Scale | Numerical | Selection | Gamma | Assay | Status |
|---|---|---|---|---|---|---|---|---|---|---|
| $A_{\mathrm{NMDA}}$ | New | No | Mechanism only | Yes | No | Yes | Yes | No | No | Used |
| $A_{\mathrm{VGCC}}$ | New | No | Mechanism only | Yes | No | Yes | Yes | No | No | Used |
| $v_{1/2}^{\mathrm{NMDA}}$ | New | No | Mechanism only | Yes | No | Yes | Yes | No | No | Used |
| $s_{\mathrm{NMDA}}$ | New | No | Mechanism only | Yes | No | Yes | Yes | No | No | Used |
| $v_{1/2}^{\mathrm{VGCC}}$ | New | No | Mechanism only | Yes | No | Yes | Yes | No | No | Used |
| $s_{\mathrm{VGCC}}$ | New | No | Mechanism only | Yes | No | Yes | Yes | No | No | Used |
| $\theta_D$ | New | No | Mechanism only | Yes | No | Yes | Yes | No | No | Used |
| $\theta_P$ | New | No | Mechanism only | Yes | No | Yes | Yes | No | No | Used |
| $\epsilon_C$ | New | No | Mechanism only | Yes | No | Yes | Yes | No | No | Used |
| $\eta_P$ | New | No | No | Generic plasticity | No | Yes | Yes | Yes | No | Used |
| $\eta_D$ | New | No | Mechanism only | Generic plasticity | No | Yes | Yes | No | No | Used |
| $\eta_H$ | New | No | No | General modeling | No | Yes | Yes | No | No | Used |
| $m_A$ | New | No | No | No | Yes | Yes | Yes | No | No | Used |
| $M_A$ | New | No | No | No | Yes | Yes | Yes | No | No | Used |
| update step | New | No | No | No | Yes | Yes | No | No | No | Used |
| plastic edges | New | No | Yes | No | No | Yes | Yes | No | No | Used |
| recurrent learning | Omitted | No | Possible | No | No | No | No | No | No | Omitted |
| $\lambda_f$ | New | No | No | No | Yes | Yes | Yes | No | Yes | Used |
| $\mathcal{T}_f$ | New | No | No | No | Yes | Yes | No | No | Yes | Used |
| $T_{\mathrm{spont}}$ | New | No | No | No | No | Yes | No | No | Yes | Used |
| $T_{\mathrm{burn}}$ | New | No | No | No | No | Yes | No | No | Yes | Used |
| $L_n$ | Revised | No | No | Methodology | Yes | Yes | Yes | Yes | Yes | Reference |
| $Y_n$ | New | No | No | Methodology | Yes | Yes | Yes | Yes | Yes | Reported |
| $f_s$ | Inherited | No | No | No | Yes | Yes | No | No | Yes | Used |
| $n_{\mathrm{seg}}$ | Inherited | No | No | Methodological | No | Yes | No | No | Yes | Used |
| Welch overlap | Inherited | No | No | Methodological | No | Yes | No | No | Yes | Used |
| $B_\gamma$ | Inherited | No | No | Common convention | No | No | No | No | Yes | Used |
| $B_{\mathrm{tot}}$ | Inherited | No | No | No | No | No | No | No | Yes | Used |
| $B_{\mathrm{ap}}$ | Inherited | No | No | Methodological | No | No | No | No | Yes | Used |
| $h_{\mathrm{TER}}$ | Inherited | No | No | No | No | Yes | No | No | Yes | Used |
| $d_{\mathrm{TER}}$ | Inherited | No | No | No | No | Yes | No | No | Yes | Used |
| $B_{\mathrm{boot}}$ | Inherited | No | No | Statistical practice | No | Yes | No | No | Yes | Used |
| norm tolerance | New | No | No | No | Yes | Yes | No | No | Yes | Used |
| drive removal | New | No | No | No | Yes | Yes | No | No | Yes | Used |
| profile tolerance | New | No | No | No | Yes | Yes | No | No | Yes | Used |
| final networks | New | No | No | No | No | Yes | No | No | Yes | Used |
| gamma study | New | No | No | No | No | Yes | No | No | Yes | Earlier |

**Table 19:** Evidence for the parameter choices. A blank reference means that we cite no external numerical source for the convention. The data files give the full values used for calibration.

| Symbol | Reference | Basis for the choice and limits of interpretation |
| --- | --- | --- |
| $N_E$ | (McDonald, 1992; Paré and Gaudreau, 1996) | The number of units is a computational choice. A unit need not correspond to a single cell. |
| $N_I$ | (McDonald, 1992; Woodruff and Sah, 2007) | The ratio of excitatory to inhibitory units is fixed at 80 to 20 without estimating it from tissue. |
| $N$ | | This size keeps the simulations tractable. |
| $d$ | | The dimension specifies the stimulus space and gives no estimate of the number of afferents. |
| $p_{\mathrm{con}}$ | | The assumed probability controls sparsity. Amygdala connectivity was not estimated. |
| $\widetilde{W}_{ij}$ | (Sompolinsky et al., 1988) | The random network model motivates the form of the weights. Their distribution is assumed. |
| $W_{ii}$ | | We exclude connections from a unit to itself. |
| $\rho(W)$ | (Sompolinsky et al., 1988) | Calibration fixes the scale of the recurrent matrix. The spectral radius has no direct biological measurement here. |
| $g_I$ | | We calibrated the multiplier without an independent measurement of the ratio of synaptic strengths. |
| $r_i$ | (Wilson and Cowan, 1972) | Centered activity may be negative, so it cannot be interpreted as a firing rate in hertz. |
| $\tau_E$ | (Faber et al., 2001) | The ordering of the time constants follows physiological observations. We chose the values in simulations. |
| $\tau_I$ | (Woodruff and Sah, 2007) | The model assumes faster relaxation in inhibitory units. Calibration determines the time constant. |
| $b_E$ | | We chose the excitatory bias during network calibration. |
| $b_I$ | | We chose the inhibitory bias during network calibration. |
| $\Delta t$ | | The time step sets the numerical resolution. |
| $T_{\mathrm{base}}$ | | After 5,000 Euler steps we restart from zero for 20,000 steps if the residual exceeds $10^{-6}$. |
| $\tau_U$ | (Destexhe et al., 2001) | Colored noise represents fluctuations in neuronal activity. |
| $\sigma_U$ | | The OU update gives stationary SD $\sigma_U/\sqrt{2\tau_U}$ for the fast component. |
| $\tau_{\mathrm{bg}}$ | | We chose this time scale during calibration to gamma power. |
| $\sigma_{\mathrm{bg}}$ | | We fixed the diffusion intensity when changing the time scale, then fitted a multiplier in the network search. |
| $\mu_{\mathrm{bg}}$ | | The mean was chosen during calibration of spontaneous activity. |
| $p_A$ | | This probability sets the density of sensory connections in the simulated network. |
| $g_S$ | | Calibration sets the common sensory scale without measurements of afferent gain. |
| $g_{SI}$ | | The additional factor for inhibitory targets comes from the network search. |
| $a_E$ | | The excitatory scale includes $g_S$. |
| $a_I$ | | The inhibitory scale includes $g_S g_{SI}$. |
| $k_S$ | | Both stimuli activate the same number of channels. |
| $k_{\cap}$ | | The final stimuli have disjoint supports. |
| $\lVert S_{\pm} \rVert_2$ | | Each of the five active channels has amplitude one. |
| $T_{\mathrm{trial}}$ | | Each conditioning trial includes a period after the stimulus ends. |
| $T_{\mathrm{CS}}$ | | The duration is the same on conditioned and comparison trials. |
| $t_{\mathrm{US,on}}$ | | Reinforcement starts 50 ms before the conditioned stimulus ends. |
| $t_{\mathrm{US,off}}$ | | Reinforcement and the conditioned stimulus end together. |
| $T_{\mathrm{probe}}$ | | The probe includes a baseline, stimulus presentation and a period after stimulation. |
| $t_{\mathrm{probe,on}}$ | | The baseline ends when stimulation starts. |
| $t_{\mathrm{probe,off}}$ | | The probe continues after stimulation ends. |
| $t_{\mathrm{meas,on}}$ | | Measurement starts 50 ms after stimulus onset. |
| $t_{\mathrm{meas,off}}$ | | Measurement stops when stimulation ends. |
| $n_{\mathrm{pair}}$ | | We selected the number of cycles by comparing memory responses. |
| $I_{\mathrm{US}}$ | | The reinforcing current has no calibration in units of shock current. |
| $\tau_C$ | (Shouval et al., 2002; Graupner and Brunel, 2012) | The decay time is a model parameter. The amygdala recordings give no direct estimate. |
| $\tau_{\mathrm{pre}}$ | (Graupner and Brunel, 2012) | The trace represents recent activity at the presynaptic channel. |
| $A_{\mathrm{NMDA}}$ | (Bauer, Schafe, et al., 2002) | We chose the weight of the NMDA gate for computational convenience. |

*continued on next page*

*Table 19 continued*

| Symbol | Reference | Basis for the choice and limits of interpretation |
| --- | --- | --- |
| $A_{\mathrm{VGCC}}$ | (Weisskopf et al., 1999; Bauer, Schafe, et al., 2002) | We chose the weight of the VGCC gate for computational convenience. |
| $v_{1/2}^{\mathrm{NMDA}}$ | (Bauer, Schafe, et al., 2002) | We fixed the sigmoid midpoint during model development. |
| $s_{\mathrm{NMDA}}$ | (Shouval et al., 2002) | This width controls the steepness of the NMDA gate. |
| $v_{1/2}^{\mathrm{VGCC}}$ | (Weisskopf et al., 1999) | We fixed the sigmoid midpoint during model development. |
| $s_{\mathrm{VGCC}}$ | (Shouval et al., 2002) | This width controls the steepness of the VGCC gate. |
| $\theta_D$ | (Humeau and Lüthi, 2007; Yu et al., 2008) | The threshold represents the onset of depression in the model. |
| $\theta_P$ | (Humeau and Lüthi, 2007; Shouval et al., 2002) | The final threshold was chosen by comparing memory responses. |
| $\epsilon_C$ | (Graupner and Brunel, 2012) | A common width smooths both threshold transitions. |
| $\eta_P$ | (Rogan et al., 1997; McKernan and Shinnick-Gallagher, 1997; Rumpel et al., 2005) | We chose the potentiation rate using relative gamma power. The recordings provide no direct rate estimate. |
| $\eta_D$ | (Humeau and Lüthi, 2007; Yu et al., 2008) | The depression rate was fixed during model development. |
| $\eta_H$ | (Vogels et al., 2011) | The cited model uses inhibitory plasticity. Here the penalty acts on sensory weights onto excitatory units. |
| $m_A$ | | The lower bound limits depression relative to the initial weight. |
| $M_A$ | | We chose the upper bound during development. The fraction of weights at a bound varies by intervention. |
| update step | | Updating every five steps reduces the computational cost. |
| plastic edges | (Rogan et al., 1997; McKernan and Shinnick-Gallagher, 1997; Bauer, Schafe, et al., 2002) | We compared plasticity at sensory synapses alone with recurrent plasticity alone and with both together. |
| recurrent learning | | The final model holds recurrent weights fixed. |
| $\lambda_f$ | (J. Kim et al., 2007; Dalton et al., 2008) | The retention coordinate has no established conversion to elapsed biological time. |
| $\mathcal{T}_f$ | | The coordinates were specified before evaluation. |
| $T_{\mathrm{spont}}$ | | This duration includes the initial period discarded from the analysis. |
| $T_{\mathrm{burn}}$ | | Subtracting the initial period leaves 4.5 s for the primary measurements. |
| $L_n$ | (Mazzoni et al., 2015) | The instantaneous mean current omits the geometry needed to predict extracellular voltage. |
| $Y_n$ | (Hagen et al., 2018) | We use the extended mean current without converting it to extracellular voltage. |
| $f_s$ | | We record one sample per numerical step. |
| $n_{\mathrm{seg}}$ | (Welch, 1967) | At 1 kHz each segment lasts 2.048 s. |
| Welch overlap | (Welch, 1967) | Adjacent segments share half their samples. |
| $B_\gamma$ | (Headley and Weinberger, 2013; Headley, Kyriazi, et al., 2021) | The gamma band was fixed during development. |
| $B_{\mathrm{tot}}$ | | The denominator band was fixed during development. |
| $B_{\mathrm{ap}}$ | (Donoghue et al., 2020) | The regression includes oscillatory peaks. |
| $h_{\mathrm{TER}}$ | | The cutoff is fixed in units of the signal SD. |
| $d_{\mathrm{TER}}$ | | The model requires 10 ms between peaks and the experimental analysis requires 20 ms. |
| $B_{\mathrm{boot}}$ | | We resample whole networks 10,000 times. |
| norm tolerance | | The check concerns the norm of the change in sensory weights. |
| drive removal | | The tolerance checks the residual drive after removing the learned contribution on $S_+$ channels. |
| profile tolerance | | The check compares sums and norms before and after each shuffle. |
| final networks | | Each observation corresponds to a simulated network. |
| gamma study | | The count concerns the earlier gamma analysis only. Sample sizes varied across stages. |
